# Mapping Organelle Remodeling Dynamics during Viral Infections

**DOI:** 10.64898/2026.12.06.771648

**Authors:** See-Chi Lee, Soorya Pradeep, Eduardo Hirata-Miyasaki, Sudip Khadka, Ivan Ivanov, Taylla Milena Theodoro, Shivali Kanwar, Ziwen Liu, Madhura Bhave, Clarissa Ferolla, Alexandr A. Kalinin, Talon Chandler, Sricharan Reddy Varra, Kyle Awayan, Andy Sweet, Ashley Anderson, Shlomi Nissan, Shalin Mehta, Carolina Arias

## Abstract

Cells remodel their organelles as they change state, but most studies measure this at fixed endpoints, in population averages, and one organelle at a time. This leaves the order, coordination, and heterogeneity unclear. We report the Infectomics Imaging Atlas: 23 A549 lines with endogenous GFP-3xHA tags across 17 organelles (Organelle Box), imaged live during dengue (DENV) and Zika (ZIKV) infection with an infection sensor and quantitative phase imaging (Infectomics Imaging Dataset). We analyze the cell and organelle morphodynamics with a deep learning framework (DynaCell) for embedding, phenotyping, and alignment of remodeling. Ranking markers by phenotypic shift identified virus-specific remodeling across organelles. We align remodeling trajectories to the infection sensor, resolving order of organelle remodeling. DynaCell enables measurement of infection and ER remodeling from the phase channel alone using fluorescent reporters for supervision. In a test of generalization, DynaCell detected the degree of organelle remodeling during herpes simplex virus 1 (HSV-1) infection without retraining. These tools form a reusable resource for modeling how perturbations rewire cellular organization.

## Introduction

Organelle remodeling is a key indicator of cellular functional adaptation and a measurable feature of cell state. Changes in organelle size, shape, abundance, and localization accompany diverse cellular processes, including differentiation, metabolic rewiring, stress responses, immune activation, and disease^1–5^. These state transitions are context dependent, as different cell types exhibit distinct organelle compositions and differential responses to the same perturbation^6–9^. Organelle remodeling can therefore be a consequence of perturbation, a readout of cellular state, and a driver of functional rearrangement ^10–13^.

Viral infection leads to striking spatiotemporal rearrangement of subcellular architecture. As obligate intracellular parasites, viruses depend on host cellular structures and functions for replication and systematically rewire cellular systems to support this process^10,14–16^. Organelle remodeling during infection has been extensively documented, and comparative analyses reveal both conserved and divergent outcomes ^10^. Unrelated viruses can induce similar structural changes, such as mitochondrial fission during hepatitis B virus (HBV; Hepadnaviridae) and respiratory syncytial virus (RSV; Pneumoviridae) infection, whereas related viruses can drive divergent phenotypes, for example, peroxisome enlargement during hepatitis C virus (HCV; Flaviviridae) infection versus reduced peroxisome abundance during Zika virus (ZIKV; Flaviviridae) infection ^17–20^. These observations indicate that organelle remodeling reflects shared cellular responses as well as context-dependent functional demands. The temporal order and reproducibility of viral infection, and the strong selective pressure it exerts on host cell organization, make it a tractable and powerful system for studying general principles of organelle plasticity.

Despite extensive documentation, fundamental questions about the dynamics, coordination, and heterogeneity of infection-induced remodeling remain unanswered. Most studies characterize organelle states at fixed endpoints and population scale, obscuring the temporal order of remodeling events and averaging over the cell-to-cell variation that single-cell approaches reveal^21^. This static population-level view cannot resolve whether remodeling follows a stereotyped sequence or diverges across cells, nor whether structural changes in one organelle are coordinated with changes in others. Finally, most mechanistic insight derives from smaller scale studies that probe how one virus remodels one organelle, leaving organelles such as peroxisomes, Golgi apparatus, and the conserved remodeling patterns largely unaddressed. Integration of dynamic, single-cell, multi-organelle measurements is required to establish the sequence and timing of these transitions. Beyond addressing these specific biological questions, cell biology also needs integrated, scalable workflows, from image acquisition through feature extraction and trajectory alignment, that can be systematically applied across perturbations and cell lines. Addressing both needs simultaneously will yield biological insight into infection-induced remodeling and a reusable resource for quantifying organelle plasticity across diverse cell state transitions.

Recent perturbation atlas efforts have shown that snapshots of quantitative phase imaging provide scalable phenotyping channels^22^ for profiling effects of gene knockouts, and that temporal dynamics of cells observed by phase-contrast imaging correlate with gene expression changes during epithelial-mesenchymal transition^23^. We report the Infectomics Imaging Atlas, a live-cell atlas of how cell and organelle morphology change during viral infection (<u>biohub.github.io/infectomics-atlas</u>). It integrates three components: Organelle Box (organellebox.org) is a library of 23 engineered A549 cell lines that tag 17 organelles, with multiple markers for some organelles, and report cell states. Infectomics Imaging Dataset (https://registry.opendata.aws/infectomics-imaging/) is an AI-ready dataset of Organelle Box lines imaged with paired label-free and fluorescence imaging during infection by two flaviviruses, dengue virus (DENV) and Zika virus (ZIKV), and one herpesvirus, herpes simplex virus 1 (HSV-1). DynaCell is a deep learning framework that embeds, phenotypes, and aligns dynamic cellular responses (https://github.com/biohub/VisCy). These components are summarized below.

The Organelle Box is the physical foundation of the atlas. To enable systematic and time-resolved analysis of organelle remodeling across matched conditions, we generated 23 endogenously tagged A549 cell lines by CRISPR/Cas9-mediated genome editing^24^. Each line carries a single GFP-3xHA tag on an organellar marker at its native locus, preserving near-physiological expression and enabling quantitative live-cell imaging and biochemical interrogation. Because all cells share the same background and a single tagging strategy, remodeling trajectories can be compared across perturbations, without the variability introduced by overexpression or transient labeling.

We image Organelle Box cell lines to investigate the spatiotemporal remodeling of organelles during infection by DENV, ZIKV, and HSV-1. These pathogens cause significant global morbidity and have been studied extensively, yet a live, multi-organelle, temporally-resolved comparison of the cellular remodeling they induce under matched conditions is missing. The resulting Infectomics Imaging Dataset provides, to our knowledge, the first live, time-resolved comparison of multi-organelle remodeling across three viruses in one matched cellular background.

We built DynaCell, a deep learning framework to analyze morphological remodeling across cell lines and time. DynaCell translates high-dimensional microscopy data into a quantitative map of infection by integrating image embeddings, phenotyping, and temporal alignment. We used temporally regularized representations of single-cell images across imaging channels, leveraging our previous work on DynaCLR ^25,26^ embedding models. Because infection starts at different times in individual cells, we used a viral protease sensor to mark infection onset. The sensor enables the alignment of responses across asynchronously infected single-cell trajectories for identification of the order of remodeling of organelles.

With the Infectomics Imaging Dataset and the DynaCell framework, we rank organelles by the extent of remodeling, then examine the timing and order of organelle remodeling relative to one another and to viral infection. The remodeling of ER, mitochondria, and stress granules is well documented for ZIKV and DENV ^27–30^, yet the order of events has not been compared in a single cell line across both viruses. We imaged these three markers at high temporal resolution in cells that carry the viral sensor, which allowed us to align single-cell trajectories and order remodeling events relative to infection. We then show that the label-free phase channel alone reports infection state and organelle remodeling, and that DynaCell detects remodeling during HSV-1 infection without retraining. The DynaCell framework integrates remodeling trajectories within and across experiments to transform the Infectomics Imaging Dataset into a map of organelle remodeling dynamics during viral infections.

Together, these tools provide a reusable resource for exploring general principles of organelle plasticity during viral infection, and more broadly, during complex cell state transitions.

## Results

### Engineering of Organelle Box

To systematically characterize organelle remodeling in response to viral infection and other perturbations, we generated Organelle Box, a panel of 23 genome-edited A549 cell lines, each carrying an endogenous GFP-3xHA tag on a sentinel protein. The markers span 17 functionally and spatially distinct subcellular compartments, including mitochondria, endoplasmic reticulum, Golgi apparatus, lysosomes, lipid droplets, nucleolus, chromatin, ribosomes, stress granules, early and recycling endosomes, recycling vesicles, plasma membrane, P-bodies, peroxisomes, cytoskeleton, and autophagic compartments (Fig. 1A and <u>Table S1</u>).

**Figure 1.**
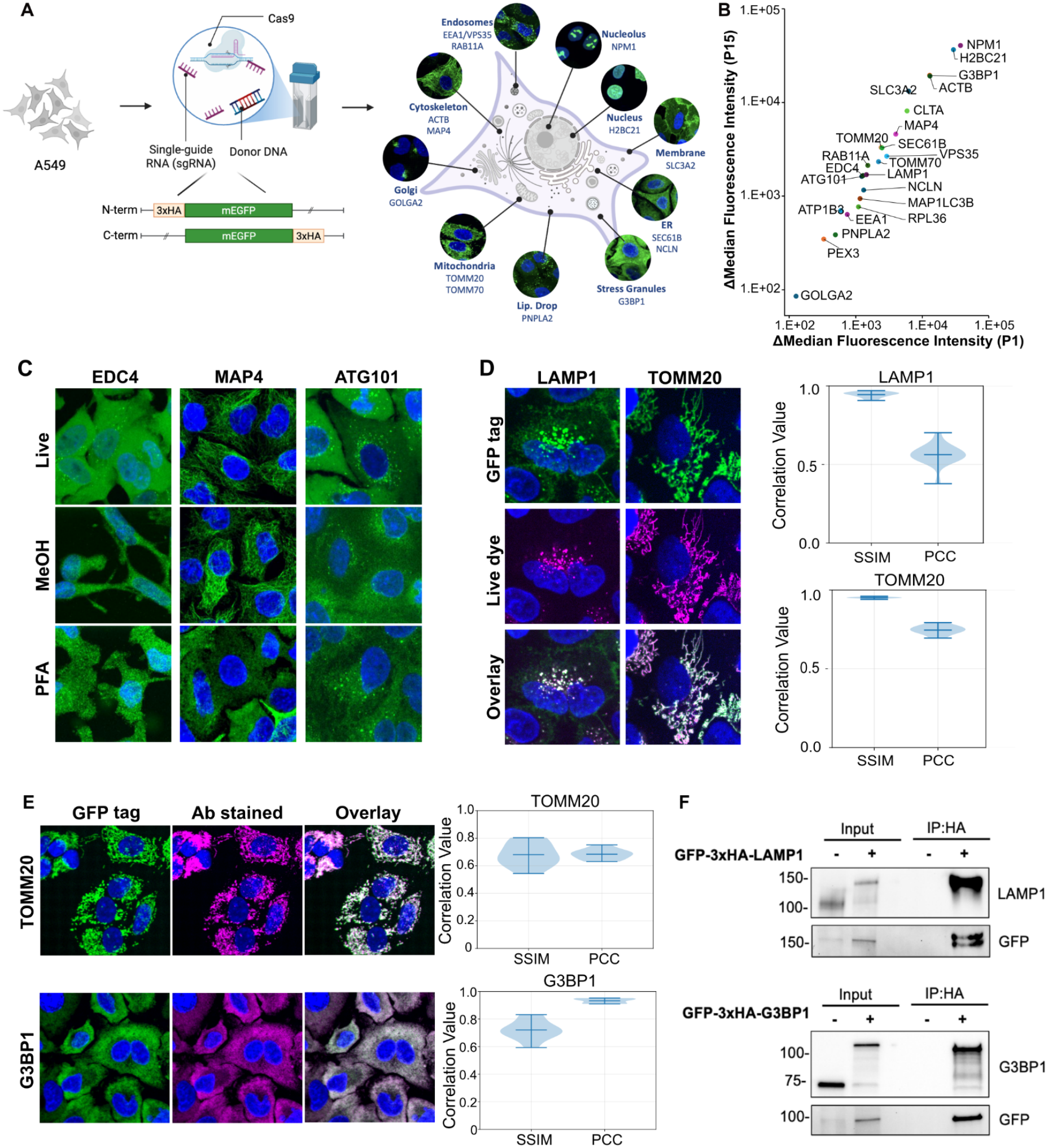
Development and validation of Organelle Box. **(A)** Schematic representation of Organelle Box. **(B)** QC of the stability of organelle-tagged cell lines over time. Median fluorescence intensity (MFI) was measured by FACS at passage 1 and passage 15 post-thawing. **(C)** Representative confocal microscopy images of selected organelle-tagged cell lines under live, PFA-fixed, and MeOH-fixed conditions. Nuclei were counterstained with Hoechst. **(D)** Colocalization analysis of endogenous tags with organelle-specific live dyes. TOMM20-GFP and LAMP1-GFP cells were co-stained with MitoTracker and LysoTracker, respectively. Structural Similarity Index (SSIM) and Pearson Correlation Coefficient (PCC) were used to quantify the overlap between the endogenous GFP signal and the dye (magenta). **(E)** Validation of endogenous tagging via immunofluorescence assay. TOMM20- and G3BP1-tagged cells were stained with target-specific antibodies (magenta). Correlation between the antibody signal and endogenous GFP was quantified using SSIM and PCC. **(F)** HA-Immunoprecipitation was performed in LAMP1- and G3BP1-tagged cells. -/+ indicates tagged or untagged respectively. Immunoblots showed the expression of endogenous and GFP-tagged proteins.

We validated each cell line for expression stability of the tagged marker. All cell lines were >95% GFP positive at passage 1, with most maintaining stable signal through at least 15 passages (Fig. 1B). A small subset of lines, including A549-ACTB, A549-NPM1 and A549-SLC3A2, exhibited a moderate decline in the percent of GFP positive cells over time, suggesting possible selective pressure or epigenetic silencing (<u>Fig. S1A</u>).

To determine how two common fixation conditions (4% paraformaldehyde or cold methanol) affect organelle architecture and tag expression, we compared live and fixed cells by confocal microscopy. We observed substantial variability in fluorescence retention and subcellular morphology across fixation types (<u>Fig. S2</u>). PFA fixation preserved ER and Golgi structure but caused collapse or fragmentation in autophagic, P-body compartments, and microtubule structure, while MeOH fixation often led to loss of signal in membrane-bound structures (Fig. 1C, <u>Fig. S2</u>). These comparisons guide the choice and optimization of imaging workflows and highlight the value of live-cell reporters.

### Orthogonal validation of localization and genome editing

To validate the localization of GFP-tagged markers we compared a subset against organelle live dyes or fixed-antibody staining for mitochondria (TOMM20), lysosomes (LAMP1) and putative stress granules (G3BP1). A549-TOMM20 and A549-LAMP1 were incubated with MitoTracker and LysoTracker dyes, respectively, and imaged by confocal microscopy. Structural Similarity Index Measure (SSIM) showed high similarity between the GFP fluorescence from endogenous tags and the live-dye signals (Fig. 1D). To further confirm proper targeting, we performed immunofluorescence assays using marker-specific antibodies. Endogenous GFP signals for A549-TOMM20 and A549-G3BP1 cells showed strong correlation with antibody immunostaining (Fig. 1E). Pearson Correlation Coefficient (PCC) values between the endogenous tags and antibody staining were moderate, probably due to variations in epitope accessibility, labeling intensity, and minor background cytoplasmic fluorescence. SSIM scores across all markers remained high, confirming that organelle morphology remains faithfully preserved (<u>Fig. S1B</u>). These findings demonstrate that despite differences in signal contrast, the endogenous tags reliably reflect structural integrity and compartment identity.

To evaluate the molecular integrity of the tagged proteins for downstream applications, we performed anti-HA immunoprecipitation followed by GFP immunoblotting in A549-LAMP1 and A549-G3BP1 cell lines. Input samples revealed an upper-shifted band (corresponding to an ∼26 kDa increase) in the endogenously tagged lines relative to parental A549 cells. Furthermore, the GFP-tagged fusion proteins were exclusively detected in the tagged cell lines at their anticipated molecular weights, confirming specific on-target tagging and validating the utility of these lines for HA-directed pulldown assays (Fig. 1F).

### Pharmacological validation of endogenous organelle tags

To test whether the endogenous tags report organelle dynamics faithfully, we perturbed the mitochondria and lysosomes pharmacologically and quantified the results using custom image-analysis pipelines. A549-TOMM20 cells were treated with Oligomycin, an ATP-synthase inhibitor, to induce mitochondrial stress^31,32^. To quantify the resulting fragmentation, we enhanced mitochondrial structures using a Frangi vesselness filter and segmented individual mitochondria, from which we calculated morphological features. Mitochondrial count increased and eccentricity decreased in a dose-dependent manner, capturing the transition from elongated networks to fragmented puncta (<u>Fig. S1C</u>). In parallel, we treated A549-LAMP1 with Bafilomycin A1, a vacuolar H^+^-ATPase inhibitor that disrupts lysosomal acidification^33,34^. To isolate lysosomes, we employed a segmentation strategy using a Difference of Gaussians (DoG) filter to enhance punctate signals, followed by Otsu thresholding. Bafilomycin A1 treatment increased the total lysosomal volume per cell, while the organelle count remained stable (<u>Fig. S1C</u>). These changes in mitochondria and lysosomes are consistent with disrupted homeostasis and confirm the functional fidelity of the TOMM20-GFP and LAMP1-GFP fusion, respectively.

All representative images, QC parameters, donor DNA sequences, and sgRNA design templates are publicly accessible via Organelle Box portal (organellebox.org). This living library is designed to support high-throughput microscopy, organelle proteomics via HA pull-down, and machine learning–based phenotyping of dynamic cellular states under perturbation.

### Quantitative Profiling of Infection-Induced Remodeling

#### Systematic live-cell profiling of organelle remodeling during DENV and ZIKV infection

Having validated the expression, localization, and integrity of organelle markers, we used Organelle Box to profile organellar remodeling during infection. Given that chemical fixation affected each organelle differently (<u>Fig. S2</u>), we followed morphological remodeling by live-confocal microscopy, imaging the 23-marker cell lines during DENV and ZIKV infection at 6-hour intervals (6 to 24 hours) post-infection (hpi) at a high multiplicity of infection (MOI) of 5 (Fig. 2A and <u>Fig. S5</u>). Infected cells showed a coordinated, time-dependent organelle reorganization across the panel. The ER markers (SEC61B and NCLN) show an inward curvature of the ER membrane and compaction toward the perinuclear foci consistent with replication sites as early as 12 hpi^27,28,35^. G3BP1 puncta formed in the infected cells at later stages of infection. We consider these puncta putative stress granules (SGs), since we did not test a second SG marker^29,36,37^. The Golgi apparatus marker, GOLGA2, fragmented from stacked cisternae into dispersed elements observed at 24 hpi^38–40^. MAP4 revealed a cage-like microtubule architecture surrounding the perinuclear region, which was shown in previous studies^41,42^. Organelles exhibiting punctate structures underwent diverse pattern-specific reorganization: peroxisomes (PEX3) and endosomes (VPS35) shifted from an evenly distributed localization to concentrated perinuclear foci during infection, whereas perinuclear foci of autophagosomes (ATG101) dispersed post-infection^20,43–46^. Some markers were not visibly remodeled by infection, including SLC3A2 (plasma membrane) and H2BC21 (histone). Representative images from uninfected controls show the expected morphologies for each marker, highlighting the dramatic infection-linked transitions (<u>Fig. S5</u>). We named this dynamic characterization of organelle remodeling during infection the Infectomics Imaging Dataset.

**Figure 2.**
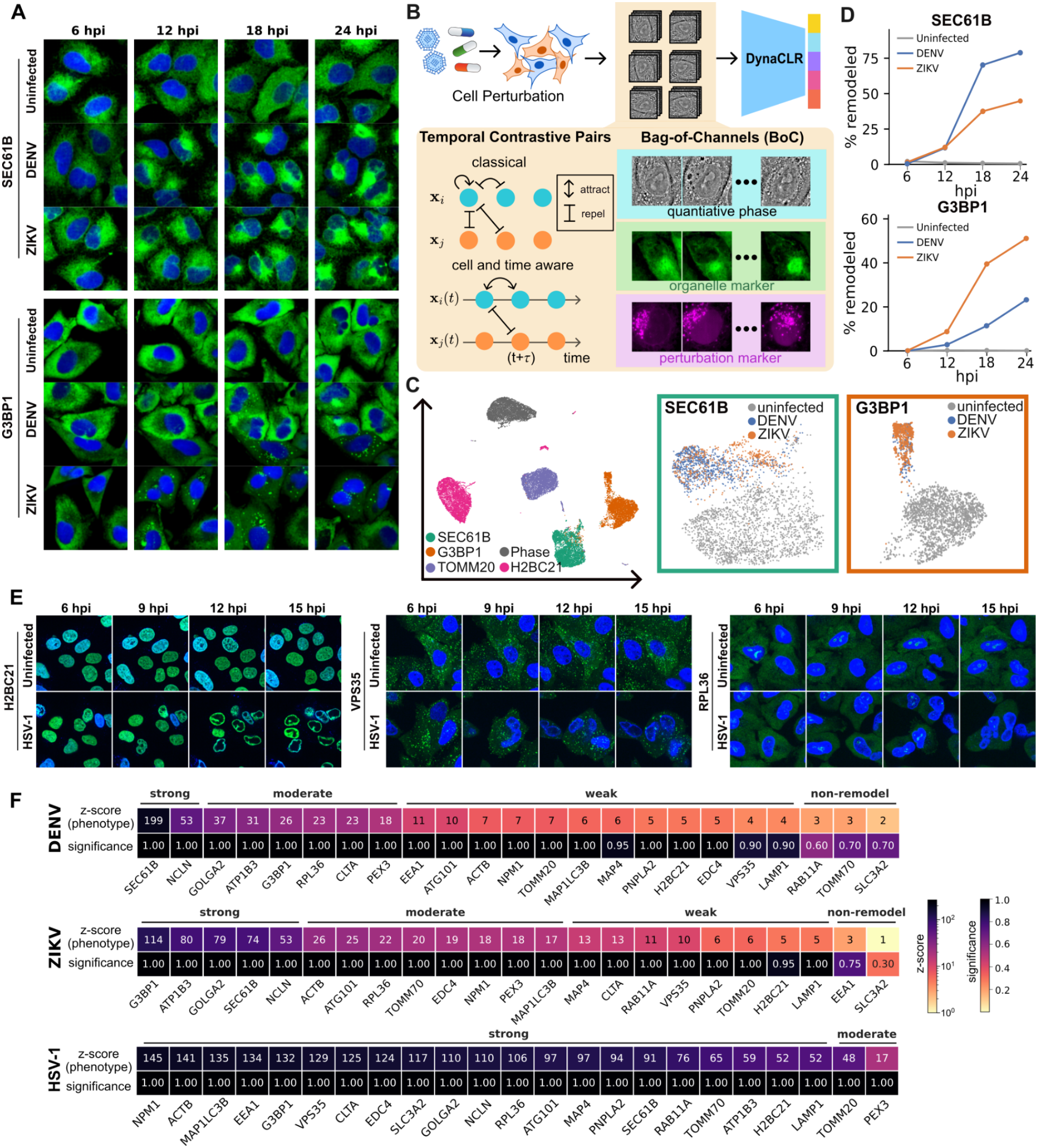
Systematic profiling of organelle remodeling during viral infection. (A–D) A549 organelle-tagged cells were infected with DENV and ZIKV at MOI 5. Cells were imaged every 6 hours from 6 to 24 hpi. (A) Representative fields of view showing the progression of organelle remodeling caused by perturbation over time (top: uninfected, middle: DENV, bottom: ZIKV) for ER (SEC61B) and G3BP1 puncta. **(B)** Schematic of DynaCLR, a single-cell embedding model that uses dynamic datasets to contrastively temporally regularize the embedding space capable of capturing multiple input channels via bag-of-channels training approach. **(C)** At high-level the model recapitulates individual channels (e.g., fluorescence organelle markers and label-free phase), and in detail capable of recapitulating the dynamics in individual channels showing the uninfected vs DENV vs ZIKV on SEC61B and G3BP1 markers. **(D)** Percent remodeled cells over time for SEC61B and G3BP1 in DENV and ZIKV-infected cells using a classifier based on DynaCLR embeddings. **(E)** A549 organelle-tagged cells were infected with mCherry-VP26 HSV-1 at MOI 3. Cells were imaged every 3 hours from 3 to 18 hpi. Representative field of view showing the progression of remodeling of histone (H2BC21), endosome (VPS35), and ribosome (RPL36) markers caused by HSV-1 infection. **(F)** Quantification of remodeling magnitude. Heatmap showing the distribution of MMD z-scores of phenotypic distance relative to control cells, ranking organelles by the strength of remodeling following DENV, ZIKV, and HSV-1 infection, from strongest (left) to weakest (right). HSV-1 quantification was modified to use data until 12 hpi to exclude timepoints with extensive cell death.

We quantified and interpreted the phenotypic shifts across various input channels and across experiments using the DynaCell framework. The first step is to embed single-cell image patches into a temporally regularized embedding space (Fig. 2B) using a version of DynaCLR fine-tuned on the Infectomics Imaging Dataset. The embedding space is temporally regularized using contrastive learning where neighboring timepoints of the same tracked cell are treated as positive pairs and instances from other tracks as negatives, so distances in the embedding space reflect biological transitions rather than frame-to-frame noise. As a result, embeddings vary smoothly along single-cell trajectories, which is what makes the trajectory alignment in later sections possible (see <u>Methods</u>). <u>Table S2</u> lists the models we compared, and <u>Table S3</u> lists training datasets used for DynaCLR encoder used in this work. <u>Table S9</u> reports temporal representation comparisons.

The embedding model used in this paper was trained with a bag-of-channels, i.e., a single model was trained to embed multiple organelle markers, and the label-free phase channel, learning the cell dynamics and progressive structural changes due to a perturbation and the relationships across channels. Embeddings cluster by the localization of organelle markers: in the UMAP, cell lines form distinct clusters by organelle identity, with morphologically similar markers in adjacent regions (Fig. 2C, <u>Fig.</u> <u>S3</u>, <u>Video 1</u>). Given a specific marker, the same embedding separates infected from uninfected cells and orders them by time, so that A549-SEC61B and A549-G3BP1 trajectories move progressively away from the uninfected distribution over the course of infection (Fig. 2C). The embedding therefore captures both which organelle is labeled in a cell and how far that organelle has departed from its uninfected morphology.

Next, we transform statistical distribution of embedding distances across uninfected and infected cell populations into an analog score and then a categorical label for organelle remodeling. We rank the degree of remodeling per marker per cell by its contribution to the kernel distance between the infected and uninfected embedding distributions, the Maximum Mean Discrepancy (MMD) witness score^47^, and fit a two-component Gaussian mixture model to separate remodeled from non-remodeled cells, leaving instances of cells that overlap significantly with remodeled and non-remodeled unlabeled. This strategy transforms displacement in embedding space into remodeling labels per cell per marker (see Methods; <u>Fig. S4</u>). The resulting clusters served two roles: first, they provided high-confidence automated annotations to train linear classifiers on top of embeddings to profile remodeling dynamics in independent datasets; second, they offered a quantitative foundation for dissecting the specific phenotypic modes of remodeling observed over the course of infection. This provided an unbiased and uniform metric of remodeling in infected cells at each time point for each organelle.

Across all the cell lines, A549-SEC61B and A549-G3BP1 showed the highest fractions of cells classified as remodeled following DENV or ZIKV infection respectively, although nearly all markers exhibited measurable differences from uninfected controls (Fig. 2D and F, <u>Fig. S5</u>, <u>Table S5</u>). DENV induced stronger ER remodeling than ZIKV at 18 hpi (70% of DENV vs 40% of ZIKV infected cells), whereas ZIKV induced earlier and more extensive G3BP1 puncta formation by 24h (50% of ZIKV vs 20% of DENV infected cells) (Fig. 2D).

#### Generalization of DynaCell to organelle remodeling during HSV-1 infection

Viruses rely on distinct replication strategies which impose unique functional and spatial constraints on host cell architecture. To evaluate the generalizability of DynaCell to perturbations unobserved during model training, we applied Organelle Box and DynaCell to study organelle remodeling dynamics during HSV-1 infection. Unlike flaviviruses, HSV-1 replicates primarily within the nucleus^48,49^. All 23 endogenously tagged cell lines were infected with a HSV-1 VP26-mCherry fusion construct at MOI of 3 and imaged at 3-hour intervals from 3 to 18 hpi. Fusing mCherry to the minor capsid protein VP26 enabled live-cell visualization of viral infection progression^50^. HSV-1 driven cytopathic effects emerged earlier and more intensely than those observed during DENV or ZIKV infections, culminating in cell death around 18 hpi. Remodeling across multiple organelles was detected as early as 6 hpi, recapitulating phenotypes described in prior literature (<u>Fig. S6</u>)^51–53^. Specifically, the histone marker H2BC21 reorganized from a diffuse nuclear distribution into a marked peripheral rim-like pattern, characteristic of chromatin margination at the nuclear envelope^54^. Endosomal markers VPS35 and EEA1 shifted from broadly distributed punctate structures into clustered, enlarged foci^55^. Additionally, the ribosomal marker RPL36 exhibited a progressive decline in cytoplasmic signal over the infection time course, consistent with previous reports of HSV-1 nuclear sequestration of ribosome biogenesis factors (Fig. 2E)^56^.

To compare all cell lines on a common scale, we aggregated the distance metric over whole populations rather than individual cells, resulting in one value per marker and per timepoint. Across three replicates per marker per virus (approximately 3,000 single-cell instances per condition), MMD was reproducible and ranked the degree of remodeling of each organelle during virus infection. These results show that HSV-1 infection remodels the cells more broadly and in a different time scale when compared to DENV and ZIKV, with 21 out of 23 markers scoring strongly remodeled. DynaCell resolved these differences for a virus infection profile outside of the training set, supporting the Organelle Box and DynaCell as a generalizable system for evaluating subcellular reorganization driven by other cellular perturbations (Fig. 2F and <u>Fig. S6</u>). <u>Table S8</u> compares perturbation detection across pretrained encoders and the temporal MLP.

#### Engineered image features enable interpretation of DynaCell embeddings

Because changes observed in the high-dimensional DynaCell embedding space cannot be directly interpreted on their own, as latent variations may be driven by infection-related remodeling, photobleaching over time, gradual loss of tag expression, or morphological changes due to cellular stress, we introduced a library of human-interpretable image features. Extracting these morphology and texture features across all organelles, we computed rank correlations between each feature and the principal components of the DynaCell embedding to identify the descriptors most strongly associated with the changes in embedding space (<u>Fig. S7</u>; <u>Methods</u>, “Computation of interpretable image features”). This method provides measurable correlates to reliably interpret the underlying biological and technical factors governing the embedding space.

Mapping these feature correlations back onto specific organelle phenotypes provides a clear biological interpretation of the latent-space trajectory. These trajectories are correlated with remodeling due to infection for most organelle markers. For example, SEC61B shows a prominent increase in structural homogeneity following infection, reflecting the transformation of the intricate tubular ER network into smooth, condensed perinuclear structures at viral replication sites. Similarly, G3BP1 condenses into discrete, highly intense cytoplasmic puncta rather than remaining diffuse. Comparable human-interpretable feature shifts were observed across other organelle markers, establishing direct correspondence between high-dimensional embeddings and discrete cellular transformations (<u>Table S6</u>). Together, this feature-based analysis links the learned latent space to observable cell biology and indicates that the DynaCell embeddings provide a data-driven readout of organelle and cell state remodeling.

#### Validation of organelle reorganization around viral replication sites

During flavivirus infection, we observed distinct morphological changes characterized by their rearrangement and redistribution toward the perinuclear region in several organelles such as endosome (RAB11A) and autophagosome (ATG101) (<u>Fig. S5</u>). We hypothesized that these organelles are reorganized to assemble viral replication compartments during infection. To test this hypothesis, organelle-tagged cell lines were infected with DENV or ZIKV at MOI of 5 and subsequently analyzed by immunofluorescence assays using antibodies against the viral protein NS3 and double-stranded RNA (dsRNA), the intermediate product of viral genome replication, as markers of active viral replication (<u>Fig. S8A</u>)^57–59^. Uninfected cells showed undetectable signals for both NS3 and dsRNA, whereas DENV- and ZIKV-infected cells displayed strong fluorescence intensity for both markers, confirming infection-specific staining (<u>Fig. S8B</u>). To evaluate the colocalization between remodeled organelles and viral replication sites, we calculated the PCC for NS3 and dsRNA relative to each organelle marker (<u>Fig. S8C</u>). NS3 displayed the strongest colocalization with ER markers and the lowest with nuclear markers, consistent with the critical role of the NS3 protease in viral replication and assembly at ER-derived membranes. In contrast, dsRNA puncta are predominantly correlated with cytoplasmic markers and lipid droplets in both DENV- and ZIKV-infected cells, consistent with their association with viral replication^60–65^.

### Resolving single-cell infection kinetics with viral reporters

#### Protease-based viral reporters reveal single-cell infection status and kinetics

Our observations show that the timing and degree of organelle remodeling across infected cells is heterogeneous within the population (Fig. 2). To determine if this heterogeneity stems from variation in timing of infection or from variations in response to infection, we adapted a previously published protease-dependent translocation reporter^66^ design to track infection onset in live single cells with 30-min time-interval to analyze trajectories of infection.

The reporter exploits flaviviral NS2B/3 protease activity, which cleaves specific junctions during viral polyprotein processing^67,68^. Our design encodes for an mCherry–NLS module tethered to the ER through a SEC61B transmembrane domain, with virus-specific protease cleavage sites linking the two modules (Fig. 3A). In uninfected cells, the reporter remains ER-localized; upon ZIKV or DENV infection, NS2B/3 cleavage releases mCherry–NLS to the nucleus, yielding a time-resolved readout of infection (Fig. 3B). To test the performance of the reporter, we infected stable cell lines expressing the reporter with increasing doses of virus (MOIs 0.3-5) and monitored the reporter translocation in time. Crops of single-cells were categorized as reporter translocated or non-translocated via embedding and witness score gating^25^ (Fig. 3C). During DENV infection, viral sensors translocated to the nucleus from 7 hpi and plateaued to 30-40% at 10 hpi at low MOIs (0.3 and 1). For high DENV virus MOIs (3 and 5), nuclear reporter signal appeared as early as 5 hpi and peaked at 60% at 10 hpi. In ZIKV-infected cells, translocation started near 7 hpi; at low MOI (0.3 and 1) nuclear signal increased until 20 hpi , and at high MOI (3 and 5) it saturated at 40% by 10 hpi. To validate this readout, we correlated sensor translocation with envelope protein (E-protein) detection by immunostaining using a pan-flavivirus antibody (4G2) at 24 hpi (Fig. 3D). Overall, we see a 10-20 percentage points discrepancy between the number of positive cells for sensor translocation and E-protein staining for both DENV and ZIKV infection. This gap may reflect differences in the kinetics and sensitivity of reporter translocation when compared to detection of a viral protein by immunostaining, a trade-off for the ability of measuring infection in live cells. Finally, we found up to 80% match (F1 score: 0.80) between the sensor and the E-protein stain in DENV and 65% match (F1 score: 0.65) in ZIKV, the match increasing with increasing MOI. This automated analysis establishes the viral translocation sensor as a reliable, high-throughput surrogate for fixed-cell staining, enabling the single-cell analysis of remodeling dynamics throughout the remainder of this study.

**Figure 3.**
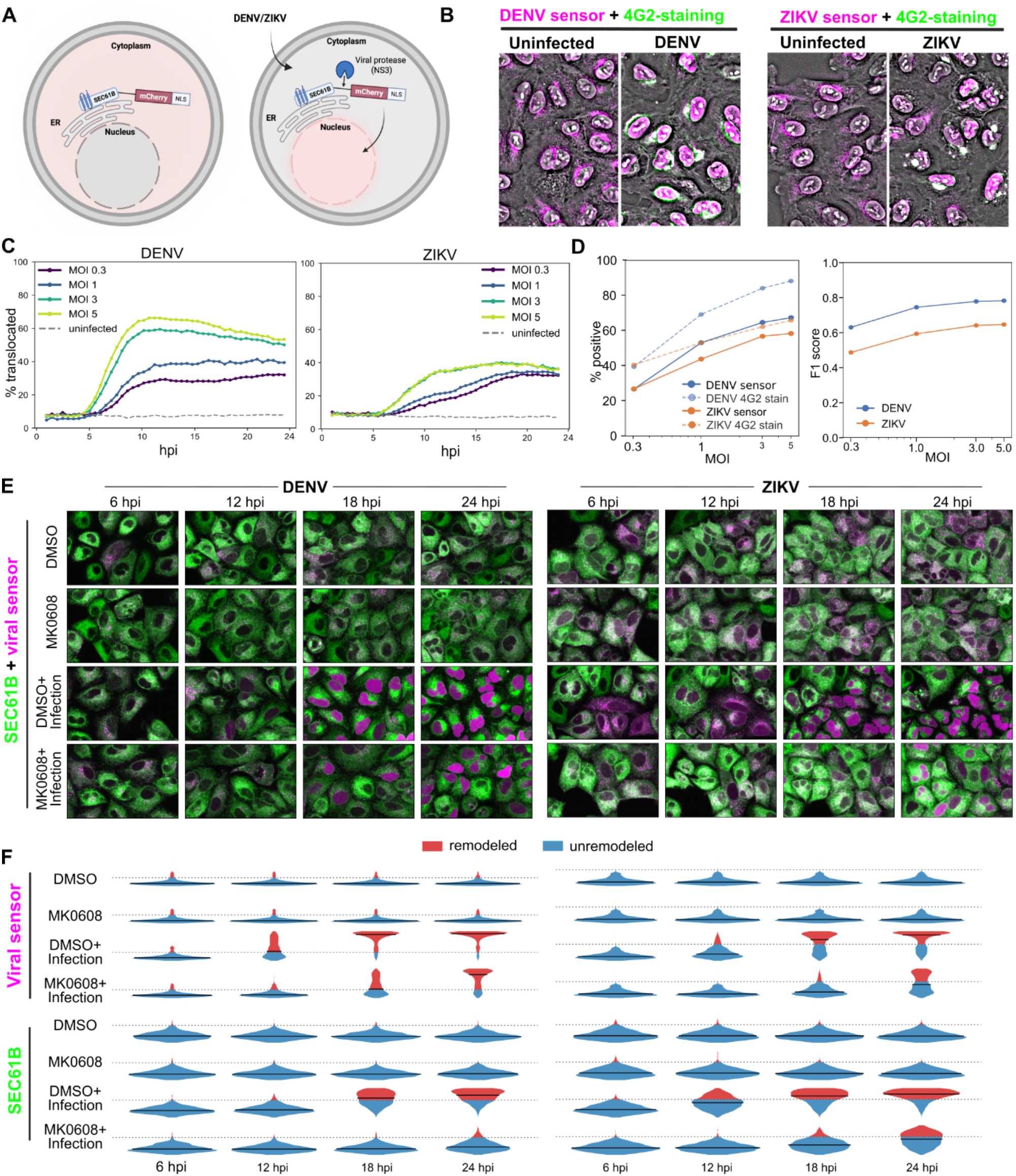
Biosensor for measuring degree and timing of infection. **(A)** Schematic representation of the viral translocation sensor design for DENV/ZIKV viruses. **(B)** Snapshots of viral sensor cells infected with corresponding virus at MOI of 5 at 24 hpi. **(C–D)** To evaluate sensor translocation dynamics and correlate them with viral E protein expression, cells were infected across a range of MOIs and monitored hourly in **(C)** live condition or **(D)** fixed at 24 hpi and immunostained with the 4G2 antibody. Quantification of the percentage of infected cells across MOIs highlighted distinct infection kinetics between DENV and ZIKV. **(E and F)** A549-SEC61B-viral sensor cells were treated with 30 µM of MK-0608 for two hours, followed by DENV and ZIKV infection at MOI 5. Cells were imaged every 6 hours from 6 to 24 hpi. **(E)** Snapshots of cells with viral translocation sensor (magenta) and SEC61B (green) show there were less nucleus signals of viral translocation sensor and ER remodeling in infected cells that were treated with MK-0608 during infection. **(F)** Remodeling scores calculated from the imaging. The violin plots show the remodeled (red) and unremodeled (blue) population of each condition.

#### Inhibition of viral replication attenuates ER and G3BP1 remodeling

To test whether organelle remodeling depends on active viral replication, we introduced the mCherry viral translocation reporter into A549-SEC61B and A549-G3BP1, which mark the ER and putative stress granules, respectively. These structures showed the most pronounced remodeling during DENV and ZIKV infection (Fig. 2D). We infected A549-SEC61B and A549-G3BP1 viral reporter cells with DENV and ZIKV in the presence or absence of MK-0608, a potent flaviviral RNA-dependent RNA polymerase (RdRP) inhibitor, and performed time-lapse live-cell imaging. MK-0608 is a well-characterized chemical inhibitor that blocks viral genome replication^69,70^. MK-0608 reduced nuclear mCherry sensor translocation beginning at 6 hpi, consistent with reduced viral protease-mediated reporter cleavage (Fig. 3E and <u>Fig. S9A</u>). Treatment also preserved a diffuse, reticular ER morphology and suppressed G3BP1 puncta assembly, supporting a role for active viral replication in these structural changes. Notably, while MK-0608 strongly suppressed DENV-induced ER remodeling, residual mCherry sensor translocation was still observed, suggesting that even under attenuated viral replication sufficient protease activity is produced to cleave the translocation sensor, whereas ER structural reorganization may require a higher threshold tightly coupled to robust genome replication. Conversely, the ZIKV translocation sensor demonstrated higher sensitivity to MK-0608 inhibition, yet ZIKV-induced ER remodeling was only partially attenuated compared to DENV. These differences in the responses may reflect virus-specific replication kinetics or differences in ZIKV vs. DENV sensor sensitivity. To benchmark the sensitivity of our phenotypic readout to pharmacological intervention, we applied the MMD-based quantitative analysis. Analysis of DynaCell embeddings captured the attenuation of organelle remodeling, demonstrating that this approach detects morphological responses to antiviral treatment at single-cell resolution (Fig. 3F and <u>Fig. S9B</u>).

#### Temporal alignment reveals distinct sequences of organelle remodeling during DENV and ZIKV infection

While our low-temporal-resolution live-cell imaging strategy revealed heterogeneous cellular changes across pooled cells during viral infection (Fig. 2 and Fig. 3), tracing the continuous kinetics of organelle transformation at a single-cell level requires denser temporal sampling. We use the Mantis microscope to collect correlative label-free and light-sheet fluorescence microscopy volumes at high temporal resolution to lower phototoxicity and stress to the cells^71^ . This throughput enables tracing the full single-cell trajectory from 3 to 36 hpi, from initial stages of infection and genome replication through to cell death, at 30-minute intervals (Fig. 4).

**Figure 4.**
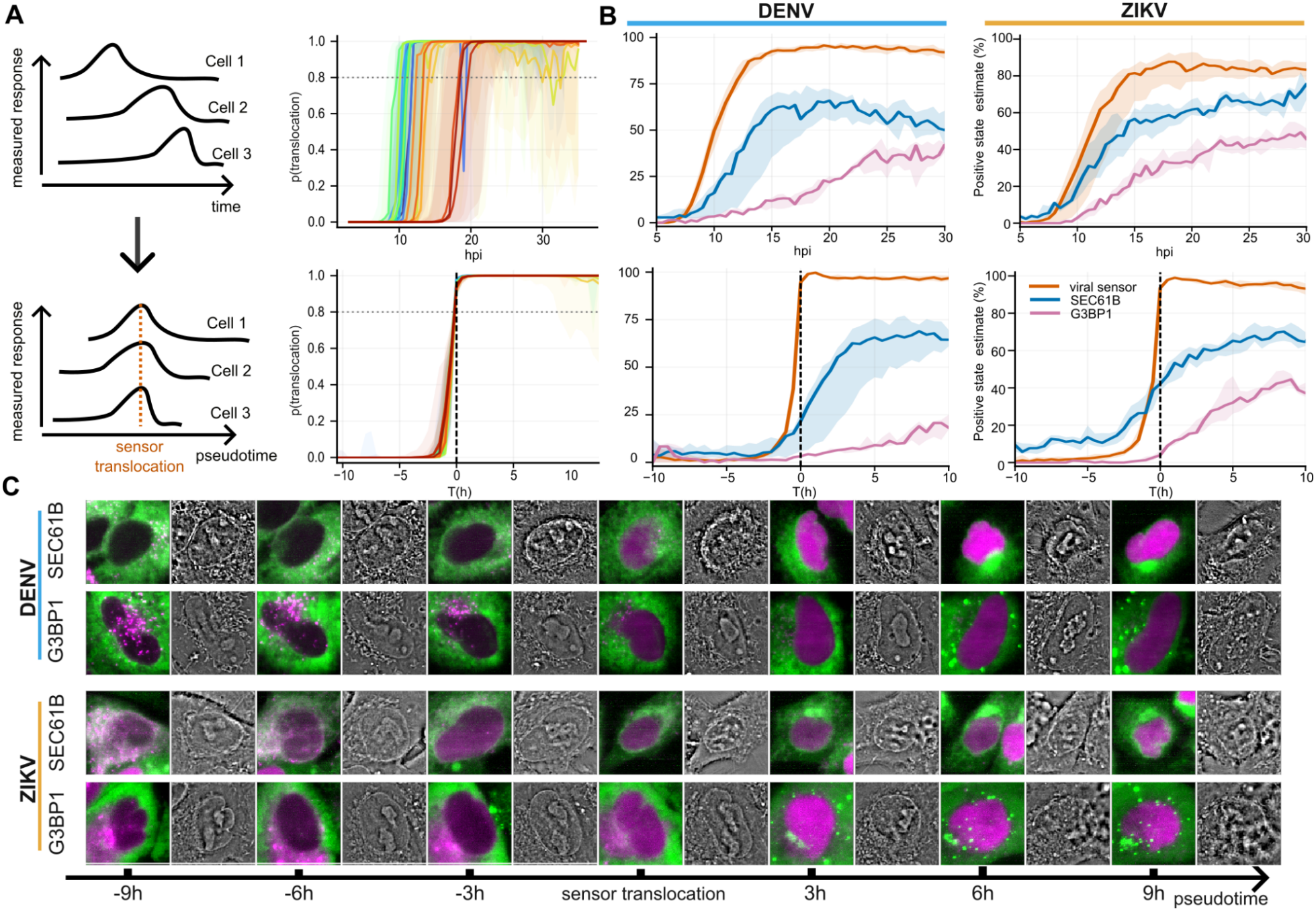
Temporal alignment of remodeling relative to infection. **(A)** The cell’s heterogeneous response to the viruses introduces experimental variability and infection dynamics. Pseudotime alignment to a cellular event such as the viral sensor translocation, removes this heterogeneity by leveraging DynaCell embeddings from the sensor marker. **(B)** A549-SEC61B and A549-G3BP1 viral sensor cells were infected with DENV and ZIKV at MOI 5. Cells were imaged every 30 mins from 3 hpi to 36 hpi. Percent predicted number of cells in the positive class (i.e., infected or remodeled) for the viral sensor as reference, SEC61B and G3BP1 showing the response with and without alignment to the viral sensor. **(C)** Samples of pseudotime around sensor translocation (t=0) showing the organelle remodeling dynamics across pseudotime from -9 to 9 hours. SEC61B condensation is visible at -3 hours, as shown in the montage.

A fundamental challenge in longitudinal infection studies is that individual cells progress through infection on different clocks. Across our time-lapse experiments, the viral sensor translocated at 16.2 ± 6.3 hpi in ZIKV-infected cells and at 11.8 ± 4.2 hpi in DENV-infected cells (mean ± SD; n = 1,773 and 2,293 lineages at MOI 5 respectively), so at any given hpi, the population mixes cells at very different stages of infection, matching the population-level kinetics (Fig. 3C), and the timings of NS3 protease expression kinetics (data not shown). To remove this heterogeneity, we used the translocation of the viral reporter as an anchor to synchronize cell trajectories (Fig. 4A; <u>Video 2</u>). We embedded the reporter channel with DynaCell, gated its witness score with a 2-component Gaussian mixture, and defined onset as the first of three consecutive positive frames following at least three negative ones; each lineage’s timeline was then shifted so that onset falls at pseudotime τ = 0 (see <u>Methods</u>; “Temporal Alignment of Cell States”).

Aligned with reporter translocation, the organelle responses follow an ordered sequence that differs between the two viruses (Fig. 4B and C). In ZIKV-infected cells, ER remodeling is an early event: SEC61B remodeling began 4.2 ± 1.5 h before sensor translocation and was half-maximal at translocation (−0.5 ± 1.5 h), as illustrated by the perinuclear compaction visible at −3 h in the aligned montage (Fig. 4C). G3BP1 puncta assembly is a downstream event showing remodeling beginning at translocation (−0.3 ± 0.6 h) and was half-maximal 3.1 ± 1.0 h later. In DENV-infected cells, where translocation timing is consistent with the population-level kinetics in Fig. 3B and with reported NS3 expression kinetics, the ER responded later relative to the reporter: SEC61B remodeling began at translocation (−0.8 ± 1.3 h) and was half-maximal 2.0 ± 1.5 h after it, about 2.5 h later than in ZIKV. DENV G3BP1 puncta accumulated too gradually for a defined onset: 12.9 ± 5.4% of DENV lineages carried puncta 6 h after translocation versus 33.7 ± 7.0% in ZIKV, and 18.6 ± 6.3% versus 42.9 ± 6.9% at 9 h. Thus, the ER responds before detectable protease activity in ZIKV and at or after it in DENV, whereas G3BP1 puncta assembly follows protease activity in both, beginning sooner and accumulating faster in ZIKV. We also observe the same trends in ER and G3BP1 using computed image features, as well as in the quantitative phase and TOMM20 channels using selected features, consistent with known organelle remodeling patterns (<u>Fig. S10</u>).

#### Cross-modal distillation of fluorescence-defined states into phase classifiers reduces heterogeneity

Normal cellular processes, such as cell cycle, can confound the interpretation of responses to perturbation in live-cells. During mitosis, cells round up, partition their duplicated contents between daughters, and reorganize their organelles on a schedule dependent on the cell cycle. These intrinsic organellar changes can rival the magnitude of subcellular remodeling induced by perturbations. Viral infection adds a second, independent clock, which we addressed first by temporal alignment to the viral reporter. To address variability in single-cell infection kinetics, we established a temporal alignment method. Rather than incorporating an additional fluorescence channel to monitor cell cycle state, we leveraged label-free quantitative phase imaging to resolve infection status and cell cycle phase simultaneously, enabling systematic alignment of organelle remodeling trajectories to these fundamental biological processes. Phase imaging avoids photobleaching, reduces phototoxicity during extended live-cell imaging, and yields rich phenotypic data. The label-free channel, acquired in every experiment, also serves as tracking and segmentation reference through virtual staining ^72–74^. We tested whether cell states defined in fluorescence can supervise classifiers that read the label-free channel alone. We call this step cross-modal distillation: a fluorescence teacher assigns a state label to each cell, and a phase student learns to predict that label. The teachers use the viral sensor for infection, SEC61B for organelle remodeling, and PCNA in a reference A549-PCNA line for cell cycle phase (Fig. 5A). The students are Temporal Convolutional Networks (TCN)^75,76^ trained on DynaCell embeddings of the label-free channel, with the teacher labels as targets (Fig. 5A–E, <u>Table S7</u>, <u>Fig. S10</u>, <u>Fig. S11</u>). <u>Table S4</u> lists the classifiers; <u>Table S10</u> compares single-frame, pooled-frame, and ordered temporal inputs.

**Figure 5.**
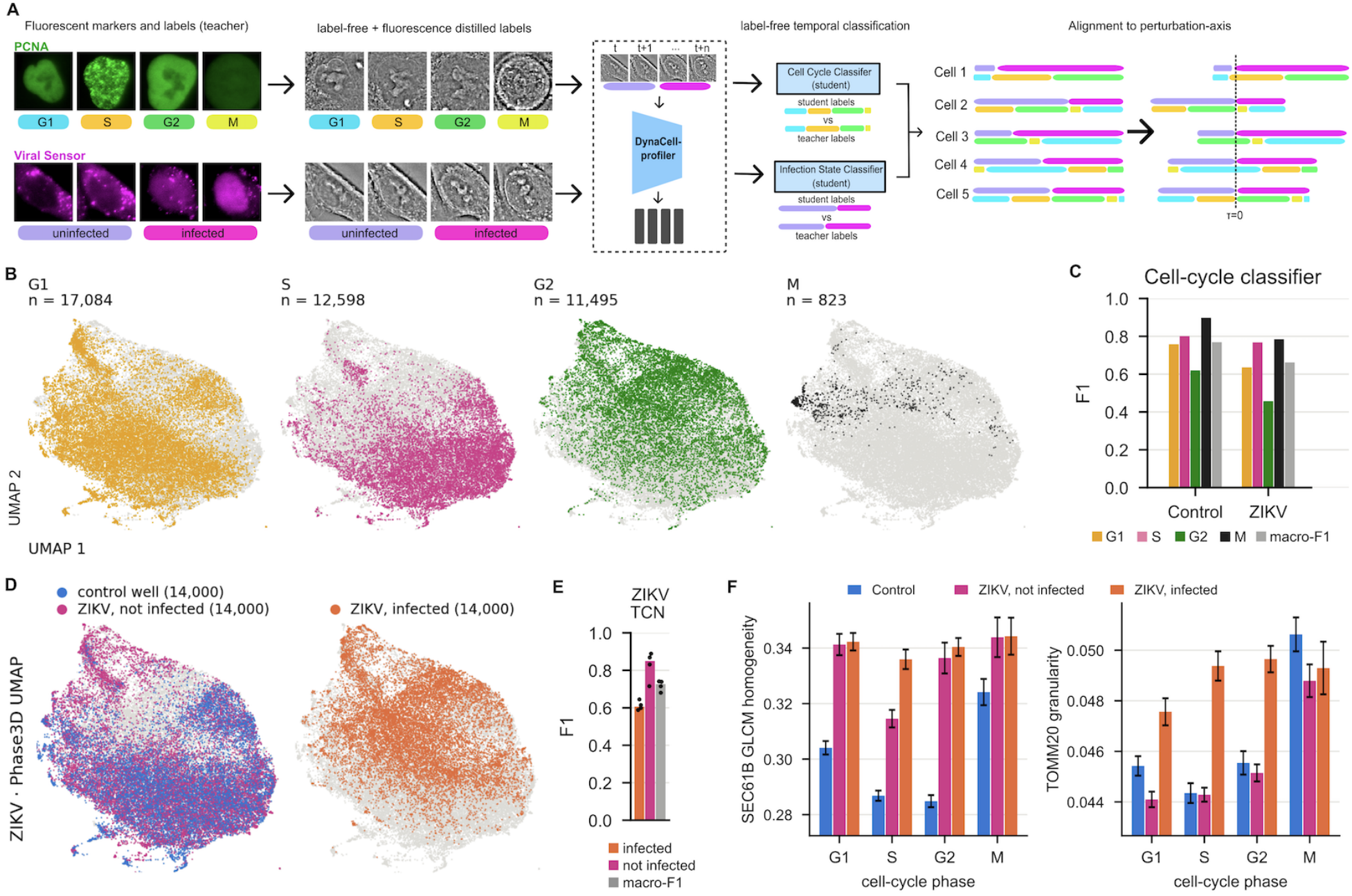
Phenotyping specific cell state using phase. **(A)** Schematic of the label-free workflow. Two Temporal Convolutional Network (TCN) student classifiers are trained by distilling supervision from fluorescent teacher markers: PCNA fluorescence for cell-cycle stages (G1, S, G2, M) and viral reporter for infection status. Applied to label-free quantitative phase embeddings, these classifiers categorize single-cell instances by cell-cycle phase and infection state. Cell trajectories are subsequently aligned along the infection pseudotime axis to classify the infection status. **(B and C)** Evaluation of the label-free cell-cycle classifier: **(B)** UMAP projections of phase embeddings colored by predicted cell-cycle phases across all experimental conditions. **(C)** Classification performance (F1 scores) for individual cell-cycle phases and overall macro-F1 across ZIKV-infected conditions. **(D and E)** Performance of the label-free ZIKV infection classifier: (D) Phase UMAP projections highlighting control cells alongside cells from infected wells predicted as infected or uninfected. (E) F1 scores for label-free prediction of ZIKV infection status from quantitative phase images. **(F)** Joint application of label-free infection and cell-cycle classifiers to decouple biological drivers. Quantification of SEC61B GLCM homogeneity (left) and TOMM20 granularity (right) across cell-cycle phases for uninfected, ZIKV-uninfected, and ZIKV-infected cell populations, demonstrating the separation of cell-cycle dynamics from infection-induced organelle remodeling.

By applying the label-free cell cycle classifier trained from the A549-PCNA cells to the high temporal resolution 36-hour time course datasets acquired from the Mantis microscope (Fig. 4), we were able to categorize all the cells at each time point to different cell cycle stages (G1, S, G2, and M phase) from label-free images alone (Fig. 5B; <u>Fig. S11</u>). We demonstrated the classifier has high performance in G1, S, and M phase (Fig. 5C). Similarly, we can classify if the cells that had been challenged with virus are infected or not from phase images (Fig. 5D and E). Combining the label-free infection and cell cycle classifiers, we can separate infection-induced mitochondria remodeling from cell-cycle-related changes in mitochondria morphology ^5^. By applying both classifiers to A549-TOMM20 cells, we show decoupling of two axes of heterogeneity by quantifying morphological differences in cells across infection states as well as cell cycle phases (Fig. 5F, <u>Fig. S12</u>). In uninfected controls, TOMM20-GFP granularity was relatively low during G1, S, and G2 phase and highest during mitosis. ZIKV-infected cells exhibited higher granularity during G1, S, and G2 than either non-infected cells in ZIKV-exposed cultures or unexposed controls. In contrast, SEC61B-GFP GLCM homogeneity was elevated across all cell-cycle phases in both infected and non-infected cells from ZIKV-exposed cultures relative to unexposed controls. This suggests that stratification by cell-cycle phase revealed infection-associated mitochondrial changes that were obscured before applying the cell-cycle classifier (<u>Fig. S12</u>). Standard principal component analysis on raw single-cell embeddings often reflects major global morphological variations, such as cell area or overall intensity, rather than subtle organelle-specific structural transitions. In A549-TOMM20 cells, the primary principal components do not directly align with mitochondrial fragmentation remodeling. To isolate the specific dimensions corresponding to structural fragmentation, we leveraged granularity, an image feature known to track mitochondrial network disassembly, to query the latent space and identify the embedding components (specifically PC6 and PC5) that best correlate to this remodeling. This feature-guided mapping demonstrates how interpretable, hand-crafted descriptors can be combined with self-supervised representations to decouple complex cellular states and resolve distinct biological processes. Furthermore, using a combination of temporal alignment and the two phase classifiers, we identified a rare cell phenotype that continues to progress through the cell cycle and mitosis even during ZIKV infection. The workflow and morphological difference plots for this rare subtype are provided in <u>Fig. S13</u>, with complete workflow details in the Methods. This combined multimodal approach demonstrates that quantitative phase imaging can serve as a modality to parse overlapping biological drivers by separating intrinsic cell-cycle dynamics from pathogen-induced structural change. <u>Video 3</u> shows trajectories aligned to mitosis.

## Discussion

This work reports an integrative map of rewiring of cells and organelles during viral infection. We encode organelle and cell dynamics by time-lapse multi-channel imaging of a library of endogenously tagged lines and we decode them with DynaCell, a deep learning framework that leverages virtual staining, cell tracking, and temporally regularized embeddings. Here we discuss the trade-offs in four areas: the design of the organelle library, the design of the imaging experiments, the self-supervised discovery of phenotypes, and the parsing of heterogeneity. These trade-offs clarify open questions, experiments, and model development.

The design of the Organelle Box library prioritizes breadth across organelles and compartments, trading off the ability to look at organelle-organelle interactions. Tagging one protein with an endogenous tag at its native locus and expression level optimizes cell health and keeps other imaging channels free for reading biosensors or for phase imaging as reference channels. In our experience, the mCherry-tagged viral sensors used here sometimes aggregated, and impaired cell health at high expression, whereas GFP sensors were better tolerated. In our strategy, we infer relationships between organelle remodeling events across cell lines, using temporal alignment, rather than measuring them within a cell. Our data can guide the selection of organelles to multiplex, by identifying organelles that are remodeled at similar times as candidates for interaction. The HA-tagged on each allele allows affinity purification and proteomics from the *same* lines, linking phenoprints to interaction networks. Notably, several of our tagged proteins (e.g., GOLGA2, SEC61B) appear in DENV human interactomes and CRISPR dependency maps^77^. Organelle Box provides an opportunity to link phenotypes with functional studies of virus host protein-protein interactions in native context.

The design of the Infectomics Imaging Dataset balances temporal resolution with the number of channels and perturbations profiled in a single experiment. The longitudinal imaging experiments reported in Fig. 2 profile the remodeling of all 23 cell lines at 6, 12, 18, and 24 hours post-infection. With these acquisition parameters, the temporal resolution is too low for the single-cell tracking needed to correct temporal heterogeneity in infection and remodeling. In addition, a subset of cells in infected wells are uninfected at multiplicity of infection of 5, as confirmed by orthogonal E-protein staining (Fig. 3D). This heterogeneity likely masks subtle and early remodeling of cells and organelles. Imaging fewer cell lines with finer temporal resolution (30 minutes) using light-sheet and label-free acquisition resolves single-cell trajectories better (Fig. 4 and Fig. 5). The temporal data enables alignment of timing of infection and improves classification of infection state from phase data (<u>Table S7</u>).

The design of the DynaCell framework for embedding, phenotyping, and temporal alignment balances sensitivity and interpretability. The learned embedding is sensitive to changes that cannot be anticipated with hand-designed features, but a displacement in embedding space has no human-interpretable units. Human supervision of heterogeneity of organelle responses is intractable. Therefore, we leverage diversity of information encoded in distinct channels to arrive at interpretable phenotypes (infection, cell cycle, specific organelle remodeling). We quantify remodeling of organelles at single-cell resolution with witness score to the maximum mean discrepancy between the infected and uninfected distributions observed in an experiment, which places each marker and cell on a unified scale (<u>Fig. S4</u>). We correlate the principal components of the embedding with a library of texture and morphology features to interpret the learned principal components. Embeddings acquired on different microscopes must also be mapped onto a common reference before they are compared. We compute such batch correction from uninfected cells only, so that the correction does not remove the infection-induced phenotypic shifts.

The design of DynaCLR embedding model balanced the trade-off between temporal consistency and generalization. Temporally consistent embeddings require fine-tuning of the embedding model with data in which single-cell tracking is possible. Given the paucity of suitable datasets, the current DynaCLR checkpoint achieves temporal regularization and can classify organelle remodeling for organelles included in training data (<u>Table S2</u>, <u>Methods, Table S8</u>). Adding temporal information improved classification across all embedding models we tested (<u>Table S10</u>). HSV-1 induced remodeling is an out-of-distribution test of the same models. HSV-1 data were not used during training, and yet models were sensitive to chromatin margination, endosomal clustering, and the decline of the ribosomal marker, all previously described for this virus. These results suggest that temporal information should be leveraged for fine-tuning of embedding models and for learning cell state transitions from embeddings. The results also point to the need for systematic evaluation of the scale of single-cell tracking data required to profile transitions in cell and organelle states, which is an area of future research.

Interpreting the order of organelle remodeling relative to infection required the development of alignment methods in DynaCell and the nuanced calibration of reporters of infection. Aligned to sensor translocation, the two flaviviruses are seen to induce remodeling of organelles at different times. In ZIKV, ER remodeling begins 4.2 ± 1.5 h before translocation, and is half-maximal at translocation; G3BP1 puncta assembly begins at translocation and is half-maximal 3.1 ± 1.0 h later. In DENV, ER remodeling begins at translocation, and is half-maximal 2.0 ± 1.5 h after it. These timings carry a caveat: the viral sensor reports protease activity, not the onset of genome replication, so the timing of remodeling is measured against a proteolytic clock. The DENV and ZIKV sensors carry different cleavage sites and show different detection efficiency against E-protein staining, so the two clocks are not calibrated against each other. The order of organelle remodeling within each virus can be read reliably from above data; the comparison between viruses is provisional. Design of sensors that report activity of both viruses and multiple stages of infection, analogous to FUCCI sensor for cell cycle, can enable interpretation of organelle dynamics across viruses.

Beyond infection, organelle remodeling is a broadly applicable, interpretable, and dynamic readout of cell state. This work opens two directions for future research. The first is the identification of host mechanisms that can be targeted to inhibit infection. Decoding the timing of infection from the viral sensor and overall cell state from phase images could help assess the efficacy and safety of host-directed therapeutic strategies. The second is the application of DynaCell to a diverse set of dynamic disease processes, such as cell growth dysregulation in cancer, immune cell response to cytokines, or neurodegeneration.

## Code availability

The imaging and preprocessing stack is open source: iohub for OME-Zarr conversion (https://github.com/biohub/iohub; DOI 10.5281/zenodo.15022068), biahub pipeline for deskewing, registration, and stabilization (https://github.com/biohub/biahub; DOI 10.5281/zenodo.15022202), WaveOrder for quantitative phase reconstruction (https://github.com/biohub/waveorder), VisCy for DynaCell framework (https://github.com/biohub/VisCy), and Ultrack^74^ for segmentation and tracking (https://github.com/royerlab/ultrack). CellProfiler features are computed with cp_measure v0.1.19^78^. Users interested in trying out models and analysis pipelines with agentic software can access several of these components via Biohub MCP (https://docs.biohub.ai/biohub-mcp/overview).

The DynaCell framework, comprising post-training of the encoder, embedding normalization, state annotation in fluorescence, trajectory alignment, and cross-modal distillation to the label-free channel, is implemented in VisCy (https://github.com/biohub/VisCy). Interpretable image features are computed with the viscy-phenotyping sub-package of the same repository. Cell-DINO weights and code are from Moutakanni et al^79^. Trained weights for DynaCLR embedding models are hosted at s3://bh-infectomics/v1/.

## Data availability

Cell-line images, quality-control metrics, donor DNA sequences, and sgRNA designs for Organelle Box are available at organellebox.org. The Infectomics Imaging Dataset is deposited as OME-Zarr at s3://bh-infectomics/v1/ and described at https://registry.opendata.aws/infectomics-imaging/. Plasmids encoding the DENV and ZIKV translocation sensors are available from Addgene with accession numbers 262011, 262012, respectively. Genome-edited A549 cell lines are available through Organelle Box portal upon request.

Data are released under CC-BY-4.0 and code under BSD-3-Clause licenses.

## Supporting information

Video 1: Paired view of embeddings and single-cell images of organelle remodeling

Video 2: Aligning cell states using the infection marker

Video 3: Aligning cell states using mitosis

## Acknowledgement

We thank multiple colleagues at Biohub for their input and collaboration: Manuel Leonetti, Rodrigo Baltazar-Nuñez, Camille Januel, Taihei Fujimori and Vincent Turon Lagot for sharing protocols for cell line engineering and valuable discussions during the project; Alan Lowe and Alex Lin for discussions on temporal causal networks and analysis of heterogeneity of perturbation responses; Jason Swedlow, Cathy Stolitzka, Kevin Liu, Aofei Liu, Manasa Venkatakrishnan, and Emanuele Bezzi for enabling dissemination of the Infectomics Imaging Dataset via Biohub Data Catalog and AWS Open Data partnership; and Omar Valenzuela, Lauren Schiff, Samantha Scovanner, Tiago Carvalho for enabling dissemination of DynaCell profiling methods as agentic skills via Biohub Model Context Protocol; and all of our team members for fruitful discussions. We thank Biohub and its donors, Priscilla Chan and Mark Zuckerberg, for funding this work.

## Methods and Materials

### Generation of Endogenously Labeled A549 Cell Lines

A549 cells (ATCC, CCL-185) were genome engineered to express endogenously tagged organelle markers using CRISPR-Cas9-mediated homology-directed repair (HDR) as described previously^80^. Cells were maintained in Dulbecco’s modified Eagle’s medium (DMEM; Gibco) supplemented with 10% foetal bovine serum (FBS; Gibco). GFP-positive cells were enriched by fluorescence-activated cell sorting (FACS) using a Sony SH800S cell sorter twice. GFP expression was analyzed by CytoFLEX flow cytometer (Beckman Coulter) at passages 1 and 15. Flow cytometry data were processed using FlowJo software (v10; BD Biosciences)

### Guide RNA Sequences and Tagging Strategy

Endogenous tagging was performed at the N- or C-terminus based on protein structure and cellular localization (<u>Table S1</u>). Each gene was targeted with a validated single guide RNA (sgRNA). Each CRISPR donor construct was designed to encode a GFP-3xHA tag, a flexible linker, and flanked by homology arms suitable for efficient homologous DNA repair.

### Organelle Staining with LiveDye or immunofluorescence assay

A549-TOMM20 or LAMP1 cells were labeled with 1 µM of MitoTracker Deep Red (Thermo Fisher, M46753) or LysoTracker Red (Thermo Fisher, L12492) for 1 hour at 37°C, respectively, and imaged by confocal microscopy.

We also evaluated fixation-dependent effects on organelle morphology. Cells were imaged live or fixed with 4% paraformaldehyde (PFA) at room temperature or cold methanol (MeOH, −20°C) for 20 minutes, followed by confocal microscopy. Selected PFA-fixed cells were also stained with corresponding antibodies to confirm the organelle localization. Cells were fixed with 4% PFA for 20 minutes, followed by permeabilization and blocking with the Wash Buffer (1% BSA/ 0.1% TritonX 100 in PBS) for 1 hour at room temperature. Primary antibodies were diluted in 1:400 dilution in the Wash Buffer. After two washes with the Wash Buffer, cells were incubated with Alexa Fluor 555-conjugated secondary antibody (1:1,000 dilution - anti-rabbit-AF555 Invitrogen, A32732 or anti-mouse-AF555 Invitrogen, A32727) for 1 h, then washed twice with the Wash Buffer.

The following primary antibodies were used: anti-SEC61B (Cell Signaling, 14628), anti-EEA1 (BD, 610456), anti-RPL36 (Proteintech, 15145-1-AP), anti-G3BP1 (Proteintech, 13057-2-P), anti-LAMP1 (Cell Signaling, 9091S), anti-RAB11A (Cell Signaling, 2413S), anti-TOMM20 (Cell Signaling, 42406T), anti-Flavivirus group antigen Antibody (Novus Biologicals, NBP2-52709), anti-DENV NS3 (Genetex, GTX124252), anti-dsRNA (Novus Biologicals, NBP3-20111)

### HA Immunoprecipitation of GFP-3xHA-tagged proteins

A549-G3BP1 and A549-LAMP1 cells were grown in 10-cm dishes to 90–95% confluence, washed twice with ice-cold PBS, and lysed in 1 mL of ice-cold Pierce IP Lysis Buffer (Thermo Fisher, #87787) supplemented with EDTA-free Halt Protease Inhibitor Cocktail (Thermo Fisher, #78425). Cells were scraped, collected in pre-chilled microcentrifuge tubes, and lysed for 1 h at 4 °C with rotation. Lysates were cleared by centrifugation at 20,000 × g for 15 min at 4 °C, and the supernatants were collected. Anti-HA magnetic beads (Pierce, #88836; 20 µL per 10-cm dish) were washed three times in cold TBST (25 mM Tris, 150 mM NaCl, 0.05% Tween-20, pH 7.5) and resuspended in their original volume. Cleared lysate (1,000 µL per plate) was incubated with the beads overnight at 4 °C with rotation. Beads were then collected on a magnetic rack and washed three times with 1 mL of cold TBST, followed by three washes with 1 mL of cold TBS (25 mM Tris, 150 mM NaCl, pH 7.5). Bound proteins were eluted by adding 60 µL of reducing SDS-PAGE sample buffer and heating at 95 °C for 10 min, and eluates were separated from the beads using a magnetic rack and stored at −20 °C. To validate the integrity of the tagged proteins, whole-cell lysates (input) and anti-HA immunoprecipitates were resolved by SDS-PAGE and transferred to PVDF membrane. Membranes were blocked in 5% BSA in TBST and incubated overnight at 4 °C with anti-GFP antibody (Cell Signaling Technology, #2555S; 1:1,000), followed by [HRP-conjugated secondary antibody at 1:10,000. Signal was detected by chemiluminescence using SuperSignal West Pico PLUS Chemiluminescent Substrate (Thermo Fisher) and imaged on Bio-Rad ChemiDoc imaging instrument.

### Virus production and Infection

DENV-2 stocks (ATCC, VR-1584) were propagated using a Vero–C6/36 co-culture system. Vero cells were adapted to 28°C for at least two passages before co-culture setup. Vero and C6/36 cells were combined at a 1:4 ratio in DMEM supplemented with 10% FBS. Co-cultures were incubated at 28°C with 5% CO_2_ until reaching 90% confluency.

Infections were performed at low multiplicity of infection (MOI 0.01). Infected co-cultures were incubated at 28°C and supernatants harvested until peak cytopathic effect (typically 5–7 days post-infection). Viral supernatants were clarified by centrifugation at 300×g for 10 minutes, filtered through 0.45 μm filters, aliquoted, and stored at −80°C.

Zika virus (ZIKV - PRVABC-59 strain - NCBI: KX377337) was propagated as previously described ^81,82^. Briefly, Vero cells were infected at a low multiplicity of infection (MOI 0.01) and viral supernatants were collected at peak cytopathic effect, clarified by centrifugation (300 × g, 10 min, 4°C), filtered through a 0.45 µm membrane, aliquoted, and stored at −80°C. Viral titres were determined by plaque-forming assay on A549 cells.

DENV and ZIKV titers were determined by plaque assay on A549 cells. Cells were seeded in 24-well plates and infected with serial dilutions of virus stock. After 1-hour adsorption, cells were overlaid with 1% methylcellulose in DMEM and incubated at 37°C for 48 hours. Cells were fixed with 4% paraformaldehyde, permeabilized with Triton X-100, blocked with 1% BSA, and stained with anti-flavivirus E protein antibody (4G2) followed by Alexa Fluor 488-conjugated secondary antibody. Plaques were counted by fluorescence microscopy and titers expressed as plaque-forming units (PFU) per milliliter.

Herpes simplex virus 1 (HSV-1) VP26-mCherry was propagated in Vero E6 cells. Vero cells were infected around MOI 1 and viral supernatants were collected at 48 hours, viral supernatants were collected and centrifuged for 10 minutes at 500 g to pellet cell debris, filtered through a 0.45 µm membrane, aliquoted, and stored at −80°C. Viral titres were determined by mCherry fluorescence plaque-forming assay on BJ-5ta cells.

A549 cells were seeded in glass-bottom 24-well plates at 1 × 10^5^ cells per well and cultured overnight in DMEM + 10% FBS. The following day, cells were infected with Zika virus (ZIKV), dengue virus (DENV), or herpes simplex virus 1 (HSV-1) at the indicated MOIs. Virus inoculum was added directly to the monolayer and incubated for 1 hour at 37°C with gentle rocking every 15 minutes. Following infection, cells were washed once with PBS and imaged with FluoroBrite DMEM (Thermo Fisher) supplemented with 4 mM of Gibco™ GlutaMAX and 10% FBS.

### Inhibitor treatment

A549 cells were seeded in glass-bottom 24-well plates at 1 × 10^5^ cells per well and cultured overnight in DMEM + 10% FBS. The following day, cells were treated with 0.5 and 5 µM Bafilomycin (Cell Signaling, 54645S) and Oligomycin(Cell Signaling, 9996L) at the indicated concentration for 21 hours, followed by microscopy imaging. For MK-0608 (MedChemExpress, HY-10244) treatment, cells were treated with 30 µM of MK-0608 two hours before infection. After 1 hour of infection, MK-0608 was added in imaging medium followed by microscopy imaging

### Lentivirus production and generation of stable reporter cell lines

Viral translocation sensors were encoded in third-generation lentiviral transfer plasmids of the form pHR-UCOE-EF1a-mCherry-NLS-[PCS]-SEC61-T2A-BlastR, in which an mCherry-NLS module is tethered to the ER through a SEC61B transmembrane domain via a virus-specific protease cleavage site (PCS), and a T2A-linked blasticidin resistance cassette permits antibiotic selection. Separate constructs carrying the DENV2 and ZIKV2 NS2B/3 cleavage sites were used to generate the DENV (pAL40) and ZIKV (pAL17) sensor lines, respectively. Lentivirus was produced in 293FT packaging cells using a third-generation system. 293FT cells were seeded at 12-14 × 10^6 cells per T175 flask in DMEM (4.5 g/L glucose) supplemented with 10% FBS and 1× L-glutamine, and transfected the following day at 60-80% confluency. Per transfection, 90 µL of Lipofectamine 2000 was diluted in 4.5 mL of room-temperature Opti-MEM I and incubated for 5 min, and the packaging mix (2.6 µg VSVg, 2.6 µg pRSV-Rev, 5.2 µg pMDLg/pRRE, 1.66 µg pAdv and 4 µg transfer plasmid) was diluted separately in 4.5 mL of Opti-MEM I. The two mixes were combined, incubated for 20 min at room temperature, brought to 15 mL with warm Opti-MEM I, and added to the cells in place of the growth medium. Five to six hours after transfection the medium was replaced with 20 mL of antibiotic-free 293FT growth medium, and 24 h after transfection with 15 mL of virus collection medium (DMEM, 4.5 g/L glucose, 4% FBS, 10 mM HEPES, L-glutamine). Viral supernatant was harvested in a single collection 48 h after transfection, clarified by centrifugation, and filtered through a 0.45 µm low-protein-binding filter. Where higher titres were required, supernatants were concentrated 3-5× on 100 kDa cut-off centrifugal filter units (Amicon Ultracel 100k) and used immediately or stored at −80 °C in single-use aliquots.

For transduction, A549 cells (parental or endogenously tagged SEC61B, G3BP1 or TOMM20 lines) were seeded in 6-well plates and grown to approximately 60% confluency. The medium was replaced with 1.5 mL of viral supernatant per well supplemented with polybrene to 8 µg/mL, and plates were sealed and centrifuged at approximately 2000 rpm for 2 h in aerosol-resistant carriers. One millilitre of complete medium was then added and cells were returned to 37 °C overnight, washed twice with PBS the following morning, and split before selection was started 24-48 h later. Transduced populations were selected with 10 µg/mL of blasticidin for two weeks and maintained as polyclonal lines.

### Microscopy and image acquisition

#### Confocal imaging for cell line validation and infection sparse time course

For imaging protocol, cells were plated in glass-bottom 24-well plates (MatTek) and allowed to adhere overnight. For nuclear visualization in Fig. 1, cells were stained with Hoechst 33342 (1:10,000 dilution) for 10 minutes. Cells were either imaged live or fixed using PFA or MeOH. The 3D volumes were imaged using 0.2 µm step sizes of fixed and live cells on a Leica DMi8 inverted confocal microscope with a 63×/1.3 NA oil objective using MicroManager software. For fluorescence imaging, DAPI, GFP, TRITC, and Cy5 filter cubes were used, detecting Hoechst 33342, the endogenous GFP tags, mCherry or Alexa Fluor 555, and far-red live dyes, respectively. Additionally, brightfield imaging was performed for label-free quantitative phase reconstructions. Live imaging was conducted under environmental control (37°C, 5% CO_2_, 90% humidity). For the timelapse imaging in Figs. 2–5, we skipped DAPI staining and imaging.

#### Temporal high resolution imaging of organelle remodeling dynamics with DENV and ZIKV infection

Time-lapse multichannel imaging was performed using the Mantis system ^71^ and its modified version with oblique brightfield acquired through the same lightsheet arm as the fluorescence. An acquisition imaged two fluorescence channels (mCherry-tagged infection sensor and GFP-tagged organelle marker) and brightfield stacks on the oblique light sheet arm. Volumes were acquired every 30 minutes from 3 to 36 hpi across 6-9 positions per well, with 1-2 wells per condition. The volume’s voxel size can be found in the OME-Zarr metadata. Cells were maintained at 37 °C and 5% CO_2_ throughout. For calibration and registration of the channels over time on the earlier version of Mantis system, 1 µm fluorescent beads were added to one well.

#### Image Processing

Time-lapse image stacks were converted to OME-Zarr using **iohub** ^83^. All the channels are deskewed, registered and stabilized using **biahub** ^84^. Brightfield volumes were reconstructed into quantitative phase images with **WaveOrder** ^85^. The phase images were virtually stained with **VisCy** ^86^ to label landmark channel organelles such as the cell nucleus and membrane. These virtually stained channels were used for single-cell segmentation and tracking using **Ultrack** ^74^. Finally, all channels (phase, virtual stains, and native fluorescence) were assembled into a single Zarr store and cropped to a common field of view for downstream analysis.

#### DynaCell framework

DynaCell is a deep learning framework of AI models, evaluations, and analysis tools for phenotyping the dynamics of living cells and tissues at single-cell resolution from live-cell imaging data. We have previously published models^72^ and evaluations^73^ for robust virtual staining of landmark organelles, which were used in image processing pipeline. In this work, we adapt our temporally regularized embedding models^25^ to the Infectomics Imaging Dataset and extend DynaCell to enable phenotyping and alignment of cell states (infection and cell cycle) and organelle remodeling from single-cell trajectories.

#### Training DynaCLR embedding models

We trained a self-supervised feature encoder using DynaCLR^25^, a self-supervised contrastive learning method, to map single-cell morphologies into a 768-dimensional latent space. The model utilizes a “bag-of-channels” architecture, processing input channels serially to integrate information from (i) label-free phase reconstruction, (ii) mCherry or GFP infection-sensor fluorescence, and (iii) endogenous organelle fluorescence. For confocal datasets, inputs consisted of single-cell image patches (≃23 µm x 23 µm) generated from sliding-window max-intensity projections of the z-stacks of fluorescence images and z slices of label-free images.

The training dataset was constructed to learn morphological dynamics across cell cycle and infection cycle in diverse imaging channels, pooling data from this study with two public label-free time-lapse resources (<u>Table S3</u>). Data from this study are A549 cells imaged by oblique light-sheet fluorescence with label-free remote-refocus phase ^71^. The public data are primary human microglia imaged by widefield QLIPP phase^87^ and three differential interference contrast datasets from ALFI ^88^: U2OS and HeLa cells treated with DMSO or MLN8237, and untreated hTERT RPE-1 cells, each acquired at 7-minute intervals. No HSV-1 data were used for training. To capture infection-specific features, the training set included balanced samples of DENV-infected, ZIKV-infected, and uninfected A549 cells. Uninfected controls and baseline organelle states were represented using temporally finely sampled datasets covering 3 organelle tag markers (SEC61B, TOMM20, and G3BP1) as well as nuclear (Histone) and membrane (CAAX) fluorescence markers.

To ensure biological continuity in the latent space, we implemented temporal regularization during training. We utilized single-cell tracks generated via Ultrack, defining positive pairs as neighboring instances within the same track. Negative pairs were drawn from distinct cell tracks or different experimental conditions.

#### Model comparisons and temporal evaluations

We compared the six representations listed in <u>Table S2</u>. These included ImageNet-pretrained ConvNeXt-Tiny, DINOv3 ConvNeXt-Tiny, DINOv3 ViT-L, CELL-DINO, CELL-DINO with temporal MLP-block1, and DynaCLR (E0). We evaluated perturbation detection, temporal representation quality, and the contribution of multiple frames separately. We compared pretrained representations to assess their transfer to infection imaging.

##### Representations and temporal MLP training

We froze the CELL-DINO encoder and cached one embedding per cell, channel, and timepoint. The MLP contained a 1024-dimensional linear layer, LayerNorm, ReLU, a 128-dimensional linear layer, and LayerNorm. We applied the contrastive loss to the final projection. We evaluated the 1024-dimensional output of MLP-block1.

We trained the MLP using the DynaCLR training collection and divided physical fields into 80% training and 20% validation sets using seed 42. All channels from each field remained in the same partition. Positive pairs represented the same track and channel, separated by 0.5–2 hours. The channels were sampled uniformly and used distinct tracks within each batch. Training used symmetric NT-Xent loss with temperature 0.2 and batches containing up to 256 tracks, AdamW with learning rate 10⁻⁴, weight decay 0.01, and 800 steps per epoch and trained up to 150 epochs and selected the checkpoint using validation contrastive loss. These cached features excluded random image augmentation.

##### Image inputs and preprocessing

We matched physical cell observations across representations within each comparison. The image pipelines used 160 × 160 crops after spatial resampling. CELL-DINO resized inputs to 224 × 224 and applied per-image mean and standard-deviation normalization. Natural-image encoders used percentile-scaled inputs, replicated across RGB channels, resized to 224 × 224, and ImageNet normalization. For HSV-1 Phase3D, DynaCLR inference used field-level mean and standard deviation, whereas other models used percentile-scaled crops.

##### Evaluation cohorts

For <u>Tables S8</u> and <u>S9</u>, ID denotes datasets from ZIKV or DENV conditions used for validating DynaCLR models. We therefore interpret DynaCLR ID scores as diagnostics, rather than independent validation. OOD denotes different perturbation, HSV-1, for the classification evaluations and other microscopes ZIKV/DENV experiments for temporal metrics. The HSV-1 organelle evaluation covered 23 markers, most absent from DynaCLR training. DynaCLR training included SEC61B, TOMM20, G3BP1, histone, and CAAX markers, but excluded HSV-1 (<u>Table S3</u>). Thus, the HSV-1 evaluation tests transfer to a new perturbation and additional organelle markers. The tracked ZIKV/DENV datasets used 30-minute sampling. We did not infer single-cell continuity from sparsely sampled HSV-1 acquisitions.

##### Perturbation detection **(<u>Table S8</u>)**

We used the witness-scoring approach (<u>methods</u>) applied to L2-normalized embeddings. We evaluated Phase3D, viral sensor reporter, and organelle fluorescence reporter separately. HSV-1 references matched the experiment, marker, and timepoint, with three field folds separating reference and query cells. ID references came from training fields across timepoints; queries came from validation fields and were scored separately at each timepoint. We averaged HSV-1 field-fold scores before averaging timepoints. We calculated AUROC against well-condition labels and averaged timepoints, acquisitions within markers, and markers equally. SD describes variation across marker means.

##### Temporal representation quality (<u>Table S9</u>)

We adapted the smoothness and dynamic-range metrics described in the DynaCLR preprint^25^. We evaluated matched ZIKV and DENV tracks at 30-minute intervals and split tracks at missing frames. We standardized features within each acquisition, marker, and condition group before calculating cosine distances. Our implementation sampled random comparison pairs across that group, rather than restricting them to individual tracks and reported mean ± SD across acquisition-averaged marker values.

We additionally measured within-track continuity using L2-normalized embeddings without PCA or UMAP. We divided mean adjacent-frame Euclidean distance by its exact expectation under within-track time shuffling. This separate analysis used matched segments containing at least nine consecutive frames.

##### Contribution of multiple frames (<u>Table S10</u>)

We compared DynaCLR, CELL-DINO, and CELL-DINO with MLP-block1 using four ZIKV acquisitions. Each representation generated its own viral sensor fluorescence labels. We fitted fluorescence witness references and a two-component Gaussian mixture using training fields only. Posterior probabilities ≥0.9 defined positive labels; probabilities ≤0.1 defined negative labels. We excluded intermediate probabilities from supervised scoring.

We L2-normalized embeddings and fitted separate 32-component PCA transforms for each representation and input channel. We fitted PCA and subsequent feature standardization using training observations only. Phase3D embeddings served as classifier inputs.

We compared the current frame, five-frame mean pooling, five-frame coordinate-wise median pooling, and an ordered five-frame TCN. Five consecutive frames spanned two hours. Pooling used the transformed embeddings without subsequent normalization. For the current-frame and pooled baselines, we repeated the resulting vector across five positions in the same TCN. Thus, aggregation was fixed, while classification remained learned. The ordered TCN instead received five distinct frame embeddings.

All classifiers used two causal convolutional layers with 64 channels, kernel size 3, dilations 1 and 2, and dropout 0.3. We trained with weighted binary cross-entropy, AdamW, learning rate 10⁻³, and batch size 512 for 15 epochs. Validation AUROC selected the checkpoint. All arms shared labels, partitions, and complete-five-frame test observations within each representation.

<u>Table S10</u> reports mean ± SD across three field-split evaluations or four acquisition holdouts. Its ID/OOD labels describe classifier evaluation splits, distinct from the encoder-validation cohorts in <u>Tables S8</u> and <u>S9</u>. We interpret paired gains within each representation because fluorescence-derived labels differ across representations. Bold values identify numerical leaders, without establishing statistical significance.

### DynaCell Embedding postprocessing

The analysis across Figures 2–5 that use DynaCell embeddings were postprocessed using the following steps:

1. **Centering:** Each cell embedding was centered by subtracting a temporally smoothed median vector calculated from the uninfected control cells corresponding to the same dataset, marker, and hours post-infection (HPI). Temporal smoothing of control medians was performed using a Gaussian kernel with *σ* = 2 observed timepoints (equivalent to ≈ 1h given a 30-minute sampling resolution).
2. **Scaling:** Centered features were scaled by dividing each dimension by its normal-consistent median absolute deviation (MAD), estimated from the control population and pooled across all HPI. Because the center shifts dynamically with HPI while the scale parameter remains fixed across time, this preserves coordinate alignment without introducing temporal rotation or rescalings.
3. **PCA Projection:** For each marker, an unwhitened Principal Component Analysis (PCA) model was fit on the persisted source reference cohort. We retained the minimum number of principal components necessary to reach 80% cumulative variance, freezing this basis for projection across all compared datasets.

### Population-level distance: maximum mean discrepancy

To quantify how far infected cell populations diverge from uninfected ones, we used maximum mean discrepancy (MMD) rather than Mean Average Precision (mAP)^89^. MMD was computed on the post-processed principal components (PCs) of the 768-dimensional DynaCell embeddings. Our experiments have very large numbers of single cells but only two conditions (infected vs. uninfected). That combination favors a non-parametric distance between distributions over a retrieval metric. MMD measures the distance between two probability distributions embedded in a reproducing kernel Hilbert space (RKHS). Given an uninfected baseline distribution *P* and an infected population distribution *Q*, the squared MMD is formally defined as:

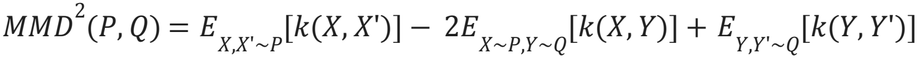

where *k*(⋅, ⋅) represents a Gaussian radial basis function (RBF) kernel. The variance of the empirical estimator decreases with sample size, so pooling many cells gives stable estimates. Comparing full distributions also captures continuous, asynchronous phenotypic drift without rigid time-matching or neighborhood thresholds.

#### MMD across datasets and ranking of organelle remodeling

To standardize the evaluation across highly heterogeneous experimental designs, let *D* represent the collection of acquired datasets, where each dataset *d*∈*D* is defined by its unique temporal resolution Δ*t_d_* and initial sampling time *t*_0,d_. For a given dataset *d*, let *T_d_* = {*t*_0,d_, *t*_1,d_, …, *t*_N,d_} denote the set of available experimental timepoints or imaging frames expressed in hours post-infection (HPI).

We computed MMD independently for each dataset *d*∈*D* at each available timepoint *t*∈T*_d_*:

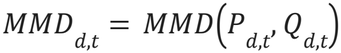

where *P_d,t_* and *Q_d,t_* are the embedding distributions of uninfected and infected cells. We ranked organelle markers by their peak MMD values (*MMD_d,t_*) to identify the compartments with the most severe remodeling. Ranking by peak value keeps the comparison valid across datasets with different timepoint coverage.

#### Single-cell witness scoring and state assignment

MMD summarizes population-level shifts. Resolving heterogeneity among single-cell trajectories also requires a score for each cell. Using the concatenated PC representation z, we first evaluated the overall population shift between uninfected control (*P*_d_) and infected (*Q*_d_) populations and evaluated the MMD witness function score ƒ(z) for each cell instance:

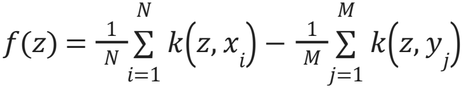

where *x_i_*〜*P_d_* and *y_j_*〜*Q_d_* represent the normalized, PC-transformed uninfected control and infected cell embeddings, respectively.

We set the kernel bandwidth parameter *σ*^2^ to the median pairwise squared distance within each comparison set, computed in PC space rather than reused from the raw embeddings. Positive scores indicate similarity to uninfected cells, and negative scores indicate similarity to the remodeled, infected phenotype.

### State discretization and abstention

To assign discrete cell states, we fit a two-component Gaussian mixture model (GMM) to each dataset’s witness scores using expectation–maximization:

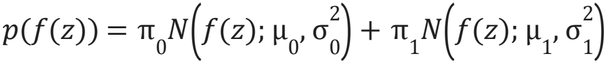

where π_k_, µ_k_, and σ^2^_*k*_ denote the mixture weight, mean, and variance of component *k*∈{0, 1}. Cells received a maximum a posteriori (MAP) label of “unaffected” or “affected” only when their posterior probability passed a confidence threshold (<u>Fig. S4</u>). Cell instances with intermediate posteriors were labeled “abstained” so that ambiguous phenotypes would not contaminate the downstream linear classifiers or multi-resolution pseudotime alignment.

### Computation of interpretable image features

To provide human-interpretable correlates of the DynaCell embedding space, we developed viscy-phenotyping, a sub-package that extracts per-cell morphology and texture features from fluorescence microscopy images and nuclear segmentation masks. It combines CellProfiler measurements, computed with the cp_measure library ^78^, with a set of custom features we wrote to describe organelle morphology.

For each cell at each timepoint, a 23 µm x 23 µm patch was cropped from the fluorescence image centered on the tracked cell position. The patches were used to compute features for each cell and time point. The CellProfiler features come from cp_measure (v0.1.19), and we added 74 custom features, written with scikit-image^90^ and SciPy.

Pairwise Spearman rank correlation^91^ was then computed between each DynaCell principal component (PC) and each feature column, pooled across all cells and timepoints for a given organelle. Spearman correlation was chosen over Pearson correlation because many image-derived features are non-normally distributed. We display PCs on the ordinate and image features on the abscissa (<u>Fig. S7</u>). We provide the detailed explanation of the remodeling captured by the above analysis in <u>Table S6</u>.

While the highest-variance principal components capture global remodeling trends across most organelle markers, specific analyses—such as quantifying mitochondrial fragmentation—depend on targeted feature-guided PC dimensions to faithfully reflect expected structural transformations.

### Temporal alignment of cell states

In perturbation studies, there are multiple axes of heterogeneity, primarily the single-cell responses to infection and the cell-cycle phase. To synchronize cells digitally, we aligned single-cell trajectories on a transition along the main axis of variation, here, infection. Each frame was classified as infected or uninfected based on its sensor embedding using the MMD-witness strategy (see <u>Methods</u> and <u>Fig. S4</u>). The onset of infection in a lineage was the first of three consecutive infected frames that followed at least three consecutive uninfected frames. In the pseudotime analysis, cells were aligned at the sensor onset, with pseudotime defined as τ = HPI − HPI_onset. We place each cell in pseudotime to analyze organelle remodeling and cell-cycle phase along τ and compare them with control cells imaged at the same hours post-infection.

### Infection and remodeling classifiers

These classifiers were trained on high-confidence pseudo-annotations generated by the fluorescence-based MMD witness-scoring pipeline (<u>Methods</u>): infection-state labels from the viral translocation sensor, and SEC61B organelle-remodeling labels from MMD witness-score gating. Performance against the fluorescence labels, together with static-phase and single-task baselines, is reported in <u>Table S7</u>.

### Label-free prediction of cellular states

The label-free classifiers use causal temporal convolutional networks, with architecture and temporal context selected for each task (<u>Table S4</u>). Training labels come from human annotations for division and death, fluorescence-derived labels for infection and remodeling, and PCNA-derived cell-cycle labels. We normalize and project the phase embeddings before supplying temporal windows to each classifier and only current and preceding frames contribute to each prediction. The infection and remodeling comparison evaluates separate classifiers and a shared two-head model (<u>Table S7</u>). Figure 5 combines a five-frame infection classifier with a 64-frame cell-cycle classifier. The cell-cycle model uses six dilated convolutional layers with 144 channels and a four-class output head. It uses context from the same track and masked zero padding for missing history.

#### Cell division and death classifier

We trained this classifier on human annotations of tracked cells from the five A549 acquisitions listed in <u>Table S4</u>. This gave 35,404 division-labeled frames (725 mitotic) and 3,088 death-labeled frames. The linear layer emits two independent sigmoid probabilities for mitosis and death at the current frame, and each annotated frame contributes only to the output it was labeled for (masked binary cross-entropy, averaged per output and then across outputs). We drew 256 frames per acquisition, label, and class, with replacement where fewer were available, and trained with AdamW (learning rate 10⁻³, batch size 256) for 20 epochs.

#### Cell-cycle label generation from PCNA fluorescence (teacher labels)

We used DynaCell embeddings of the PCNA channel together with tracking data to filter untagged cells and to label G1, S, G2, and M transitions. Cells lacking the PCNA marker were removed with a two-component Gaussian mixture model, and we computed the posterior probability that a cell exhibits punctate PCNA localization, P(S). Frames with P(S) ≥ 0.8 served as S-phase anchors, and frames called mitotic by the division classifier served as M-phase anchors. Because PCNA is diffuse in both G1 and G2, the state of every intermediate frame was decoded jointly over each lineage (a track plus its daughters) by exact min-sum inference restricted to the canonical order G1 → S → G2 → M → G1; diffuse-PCNA frames were assigned G1 or G2 by their temporal position between S and M anchors (workflow in <u>Fig. S11</u>).

#### Label-free cell-cycle classifier (student)

The student predicts cell-cycle stage from the label-free phase channel alone, using the shared architecture with the PCNA teacher labels as targets. Because the label-free classifier does not reliably separate mitotic from dying cells in infected populations, an M-phase call was counted as a confirmed mitosis only when the division classifier also called a mitotic frame on the same track within one frame. This confirmation re-checks the student against the same signal that supplied its teacher’s M anchors, so it is a consistency check rather than independent validation (<u>Fig. S11</u>).

#### Label-free infection classifier (student)

The student takes quantitative phase embeddings as input and predicts both states with a two-head model sharing one temporal backbone, so each head is supervised by its own fluorescence channel while the representation is shared. Performance against the fluorescence labels, together with static-phase and single-task baselines, is reported in <u>Table S7</u>.

#### Decoupling biological drivers by temporal alignment to infection

To evaluate label-free state trajectories during infection independently of cell-cycle transitions, we applied the infection and cell-cycle phase classifiers in tandem and aligned single-cell phase embeddings to the predicted sensor translocation time point, thereby establishing a unified pseudotime axis for label-free infection dynamics. This alignment reveals the temporal sequence of structural shifts captured in the phase channel relative to reporter translocation and organelle remodeling, and shows that label-free features trace infection progression at single-cell resolution before and after viral protease activity (<u>Fig. S10</u>).

### Identifying a Rare Phenotype of Cells that Progress Through Mitosis During ZIKV Infection

To decouple overlapping cellular dynamics without relying on fluorescent reporters, we used the quantitative phase channel as an anchor combined with temporal alignment to extract all necessary state information directly from label-free imaging. Static phase embeddings extracted by DynaCell were processed using TCN classifiers alongside temporal alignment to trace tracked cell lineages, categorize individual cells as infected or uninfected, and assign clean cell-cycle stage labels across time. We deployed a mitosis TCN classifier to filter trajectories and select only those containing confirmed division events, providing a strict temporal anchor for lineage progression to precisely capture rare cell-cycle transitions during infection. This integrated analysis enabled the identification and isolation of a rare phenotype of TOMM20-tagged cells that successfully continue through cell-cycle progression and complete mitosis during active ZIKV infection. Quantification of TOMM20 granularity across cell-cycle stages revealed that while uninfected cells maintain baseline mitochondrial network integrity, these rare ZIKV-infected mitotic cells exhibit elevated TOMM20 granularity across G1, S, G2, and M phases, indicating that mitochondrial network fragmentation persists even as the cells successfully complete division (<u>Fig. S13</u>).

