## Supplementary figures and tables for "Mapping Organelle Remodeling Dynamics during Viral Infections"

### Supplementary material

#### Table S1: Cell line information

| Cell line | Marker | Organelle | Sensor | Figures |
| --- | --- | --- | --- | --- |
| A549-SEC61B | GFP-SEC61B | ER | NA | 1,2 |
| A549-NCLN | NCLN-GFP | ER | NA | 1,2 |
| A549-GOLGA2 | GFP-GOLGA2 | Golgi | NA | 1,2 |
| A549-G3BP1 | GFP-G3BP1 | Putative<br>Stress granules | NA | 1,2 |
| A549-PNPLA2 | GFP-PNPLA2 | Lipid droplets | NA | 1,2 |
| A549-NPM1 | NPM1-GFP | Nucleolus | NA | 1,2 |
| A549-H2BC21 | H2BC21-GFP | Chromatin | NA | 1,2 |
| A549-RPL36 | RPL36-GFP | Ribosome | NA | 1,2 |
| A549-TOMM20 | TOMM20-GFP | Mitochondria | NA | 1,2 |
| A549-TOMM70 | GFP-TOMM70 | Mitochondria | NA | 1,2 |
| A549-EEA1 | GFP-EEA1 | Early endosome | NA | 1,2 |
| A549-VPS35 | VPS35-GFP | Endosome | NA | 1,2 |
| A549-RAB11A | GFP-RAB11A | Recycling endosome | NA | 1,2 |
| A549-LAMP1 | LAMP1-GFP | Lysosome | NA | 1,2 |
| A549-PEX3 | PEX3-GFP | Peroxisome | NA | 1,2 |
| A549-EDC4 | GFP-EDC4 | P-body | NA | 1,2 |
| A549-MAP1LC3B | GFP-MAP1LC3B | Autophagosome | NA | 1,2 |
| A549-ATG101 | GFP-ATG101 | Autophagosome | NA | 1,2 |
| A549-ACTB | GFP-ACTB | Actin | NA | 1,2 |
| A549-MAP4 | GFP-MAP4 | Microtubules | NA | 1,2 |
| A549-ATP1B3 | ATP1B3-GFP | Plasma membrane | NA | 1,2 |
| A549-SLC3A2 | SLC3A2-GFP | Plasma membrane | NA | 1,2 |
| A549-CLTA | GFP-CLTA | Recycling vesicles | NA | 1,2 |

| | | | | |
|---|---|---|---|---|
| A549-SEC61B- pAL40[*] | GFP-SEC61B | ER | mCherry DENV sensor | 3,4,5 |
| A549-SEC61B- pAL17[*] | GFP-SEC61B | ER | mCherry ZIKV sensor | 3,4,5 |
| A549-G3BP1- pAL40[*] | GFP-G3BP1 | Putative<br>Stress granules | mCherry DENV sensor | 3,4,5 |
| A549-G3BP1- pAL17[*] | GFP-G3BP1 | Putative<br>Stress granules | mCherry ZIKV sensor | 3,4,5 |
| A549-TOMM20- pAL40[*] | TOMM20-GFP | Mitochondria | mCherry DENV sensor | 5 |
| A549-TOMM20- pAL17[*] | TOMM20-GFP | Mitochondria | mCherry ZIKV sensor | 5 |
| A549-PCNA[*] | GFP-PCNA | Cell cycle marker | NA | 5 |

[*]Not included in Organelle Box cell lines panel

**Table S1: Cell line information**
Cell lines used in this work to map remodeling of cells and organelles induced by DENV, ZIKV, and HSV-1 infection.

### Table S2: Model library of embedders.

| Model | Architecture | Initialization | Training objective | Input | Embedding dim | Training data |
| --- | --- | --- | --- | --- | --- | --- |
| E0: DynaCLR-2D-MIP | ConvNeXt-T | From scratch | Pairwise temporal contrastive learning (DynaCLR) | 2D MIP fluorescence + 2D phase slice, bag-of-channels | 768 | Table S3 |
| CELL-DINO (frozen) | ViT-L/16 | Published CELL-DINO weights | None; frozen encoder | Single-channel crop; 224 × 224 pixels | 1024 | CELL-DINO cell-image pretraining corpus |
| ConvNeXt-Tiny–ImageNet | ConvNeXt-Tiny | ImageNet-1K weights | None; frozen encoder | Single channel replicated to RGB; 224 × 224 pixels | 768 | ImageNet-1K |
| DINOv3–ConvNeXt-Tiny | ConvNeXt-Tiny | Published DINOv3 weights | None; frozen encoder | Single channel replicated to RGB; 224 × 224 pixels | 768 | DINOv3 natural-image pretraining corpus |
| DINOv3–ViT-L | ViT-L/16 | Published DINOv3 weights | None; frozen encoder | Single channel replicated to RGB; 224 × 224 pixels | 1024 | DINOv3 natural-image pretraining corpus |
| CELL-DINO + MLP-block1 | Frozen ViT-L/16 + MLP | Published CELL-DINO weights; new MLP | Temporal contrastive learning; MLP only | Cached single-channel CELL-DINO features | 1024 | Temporal-training collection in Table S3; physical-field split |

**Table S2: Model library of embedders:**
Embedding model architecture, initialization, training objective, input, embedding dimension, and training datasets.

### Table S3: Training data for DynaCLR-2D-MIP

| Dataset ID | Source | Cell line | Channels | Imaging | Interval |
| --- | --- | --- | --- | --- | --- |
| 2024_10_09_A549_TOMM20_ZIKV_DENV | This study | A549-TOMM20-pAL40<br><br>A549-TOMM20-pAL17 | TOMM20, viral sensor, phase | Oblique light-sheet fluorescence + label-free remote-refocus phase, 0.149 µm | 30 min |
| 2024_10_16_A549_SEC61_ZIKV_DENV | This study | A549-SEC61B-pAL40<br><br>A549-SEC61B-pAL17 | SEC61B, viral sensor, phase | Oblique light-sheet fluorescence + label-free remote-refocus phase, 0.149 µm | 30 min |
| 2024_10_31_A549_SEC61_ZIKV_DENV | This study | A549-SEC61B-pAL40<br><br>A549-SEC61B-pAL17 | SEC61B, viral sensor, phase | Oblique light-sheet fluorescence + label-free remote-refocus phase, 0.149 µm | 30 min |
| 2024_11_05_A549_TOMM20_ZIKV_DENV | This study | A549-TOMM20-pAL40<br><br>A549-TOMM20-pAL17 | TOMM20, viral sensor, phase | Oblique light-sheet fluorescence + label-free remote-refocus phase, 0.149 µm | 30 min |
| 2025_01_28_A549_G3BP1_ZIKV_DENV | This study | A549-G3BP1-pAL40<br><br>A549-G3BP1-pAL17 | G3BP1, viral sensor, phase | Oblique light-sheet fluorescence + label-free remote-refocus phase, 0.149 µm | 30 min |
| 2025_04_15_A549_H2B_CAAX_ZIKV_DENV | This study | A549 H2B/CAAX | HIST2H2BE, CAAX | Oblique light-sheet fluorescence + label-free remote-refocus phase, 0.149 µm | 30 min |

| | | | | | |
|---|---|---|---|---|---|
| 2025_04_17_A549_H2B_CAAX_DENV | This study | A549 H2B/CAAX | HIST2H2BE, CAAX | Oblique light-sheet fluorescence + label-free remote-refocus phase, 0.149 µm | 10 min |
| 2025_07_24_A549_SEC61_TOMM20_G3BP1_ZIKV | This study | A549-SEC61B-pAL17<br><br>A549-TOMM20-pAL17<br><br>A549-G3BP1-pAL17 | SEC61B, TOMM20, G3BP1, viral sensor, phase | Oblique light-sheet fluorescence + label-free remote-refocus phase, 0.149 µm | 30 min |
| 2024_08_14_ZIKV_pal17_48h | This study | A549-pAL17 | mCherry sensor (BF), phase | Spinning-disk confocal (Dragonfly), 0.206 µm | 30 min |
| 20191107_GW23_dynamorph | Wu et al. 2022[1] (DynaMorph) | Primary human microglia | QLIPP phase | Widefield QLIPP, 20×/0.55, 0.325 µm | 9 min |
| ALFI_U2OS_DMSO_MLN8237 | Antonelli et al. 2023[2] (ALFI, MI01–MI05) | U2OS | DIC | DIC, 40×/0.60, 0.177 µm | 7 min |
| ALFI_HeLa_DMSO_MLN8237 | Antonelli et al. 2023[2] (ALFI, MI06) | HeLa | DIC | DIC, 60×/1.4, 0.263 µm | 7 min |
| ALFI_RPE1_untreated | Antonelli et al. 2023[2] (ALFI, MI07–MI08) | hTERT RPE-1 | DIC | DIC, 60×/1.4, 0.263 µm | 7 min |

**Table S3: Training data for DynaCLR-2D-MIP**
Each row is one acquisition or public dataset. Dataset IDs correspond to acquisition records in the project database and to the training configurations released with the code.

### Table S4: Label-free classifiers

| ID | Phenotypes | Input | Method | Label source | Training data | Reported in |
| --- | --- | --- | --- | --- | --- | --- |
| C-DIV | Mitosis, death | E0 phase embeddings, k = 5 | Causal TCN, 2 sigmoid heads | Human annotation | 2024_11_07_A549_SEC61_DENV<br>2025_07_22_A549_SEC61_TOMM20_G3BP1_ZIKV<br>2025_07_24_A549_SEC61_TOMM20_G3BP1_ZIKV<br>2026_04_21_G3BP1_DENV<br>2026_04_28_SEC61B_DENV | Methods<br>Indirect: PCNA teacher labels for Fig. 5. |
| C-INF | Infected/uninfected | E0 phase embeddings, k = 5 | Causal TCN: single infection head (Figure 5); two heads with C-REM in the comparison. | Viral sensor infection pseudo-labels (Figure S4B) | 2026_03_24_A549_SEC61_ZIKV<br>2026_04_08_A549_G3BP1_ZIKV<br>2026_04_10_A549_TOMM20_ZIKV<br>2026_07_01_A549_SEC61B_TOMM20_G3BP1_ZIKV | Fig. 5D–F<br>Fig. 5B (infection grouping)<br>Fig. 5A (workflow)<br>Table S7 |
| C-REM | SEC61B remodeled / not | E0 phase embeddings, k = 5 | Causal TCN, two-head (with C-INF) | SEC61B remodeling pseudo-labels (Figure S4C) | 2026_03_24_A549_SEC61_ZIKV<br>2026_07_01_A549_SEC61B_TOMM20_G3BP1_ZIKV | Table S7<br>No direct main-figure output. |
| C-CC | G1 / S / G2 / M | E0 phase embeddings, k = 64 | Causal TCN, 144 channels, 6 convolution layers; dilations 1, 2, 4, 8, 16, 32; 4-class head. | PCNA-decoded cell cycle labels (Figure S11) | 2026_08_19_A549_PCNA_DENV_ZIKV<br>2026_08_25_A549_PCNA_DENV_ZIKV<br>2026_08_27_A549_PCNA_DENV_ZIKV | Fig. 5B, C, F<br>Fig. 5A (workflow)<br>Fig. S10 |

**Table S4: Label-free classifiers**
All classifiers take E0 embeddings (DynaCLR) of the phase channel as input and use a causal window so that no future frame informs a prediction. The trained weights are released with the code. Training labels come from human frame-by-frame annotation (C-DIV), from fluorescence-derived pseudo-labels produced by the MMD witness and Gaussian mixture procedure in Fig. S4 (C-INF from the viral translocation sensor, C-REM from SEC61B), or from PCNA-decoded cell cycle labels (C-CC, Fig. S11). C-INF uses a single infection head for Figure 5. The two-head comparison shares C-INF and C-REM outputs. Performance of C-INF and C-REM against the fluorescence-derived labels is reported in Table S7.

### Figure S1: Generation and validation of Organelle Box.

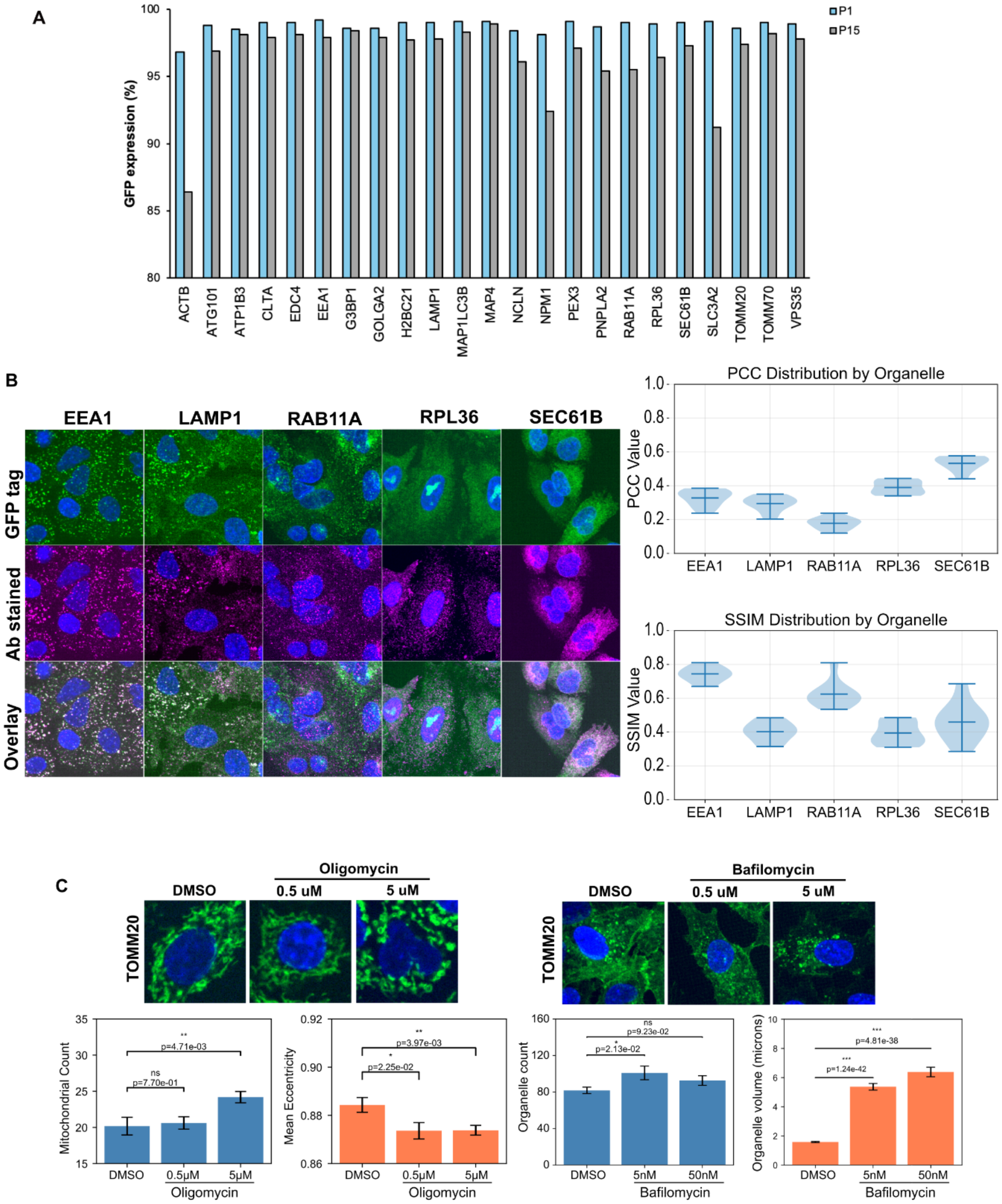


#### Figure S1: Generation and validation of Organelle Box.

**A)** Relative fluorescence intensity of organelle-tagged cell lines compared to wild-type A549 at passage 1 and 15, as measured by FACS. **B)** Validation of endogenous tagging via immunofluorescence assay. 5 organelle-tagged cells were co-stained with target-specific antibodies (magenta). Correlation between the antibody signal and endogenous tag was quantified using SSIM and PCC. **C)** Functional validation of organelle morphology changes. A549-TOMM20 were treated with Oligomycin at 0.5 and 5 µM concentrations for 21 hours, followed by confocal microscopy. Images were analyzed for mitochondrial fragmentation using mitochondrial count and eccentricity as metrics. A549-LAMP1 treated with 0.5 and 5 µM of Bafilomycin A1 for 21 hours were imaged and analyzed for lysosomal enlargement using organelle count and volume.

### Figure S2: Comparison of the morphology of all 23 organelles in live vs fixation with methanol and PFA.

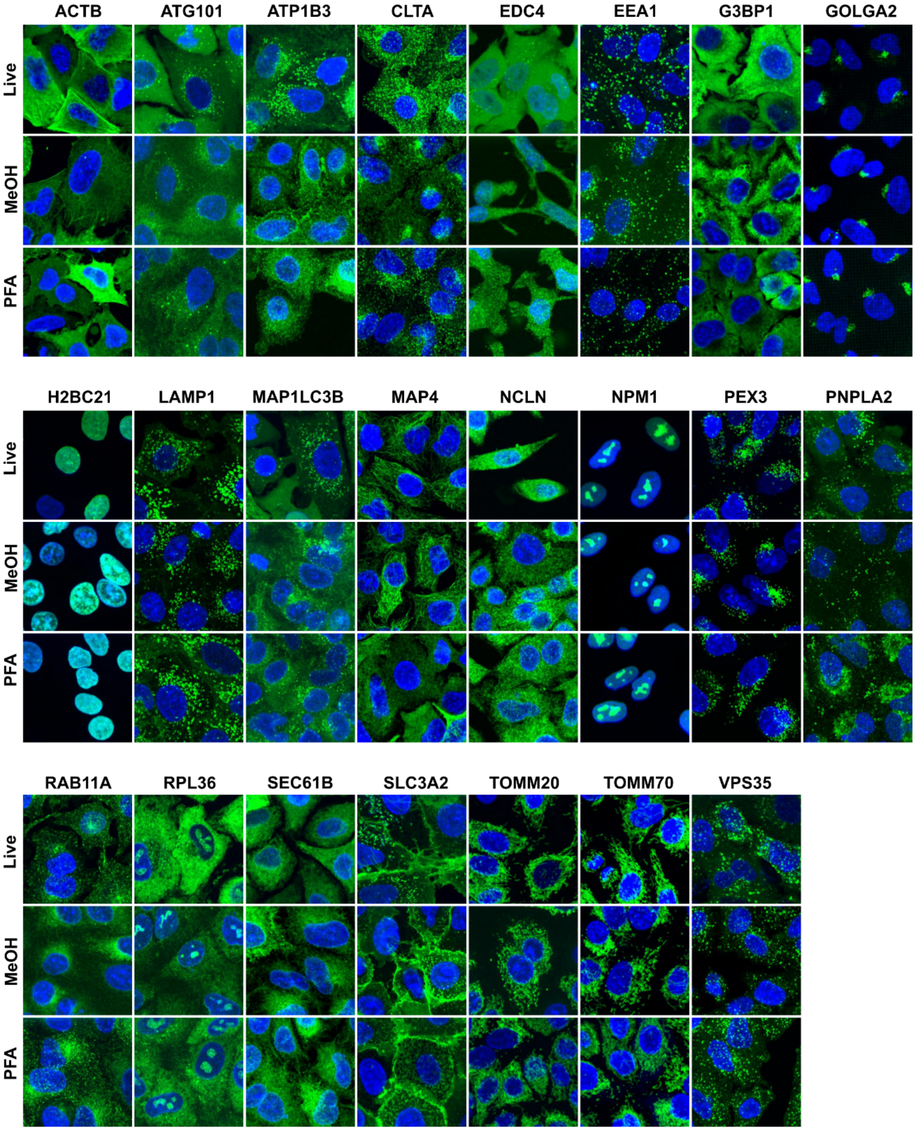


**Figure S2: Comparison of the morphology of all 23 organelles in live vs fixation with methanol and PFA.**

Confocal microscopy images of all organelle-tagged cell lines under live, PFA-fixed, and MeOH-fixed conditions. Nuclei were counterstained with Hoechst.

### Figure S3: UMAP of embeddings of all organelles

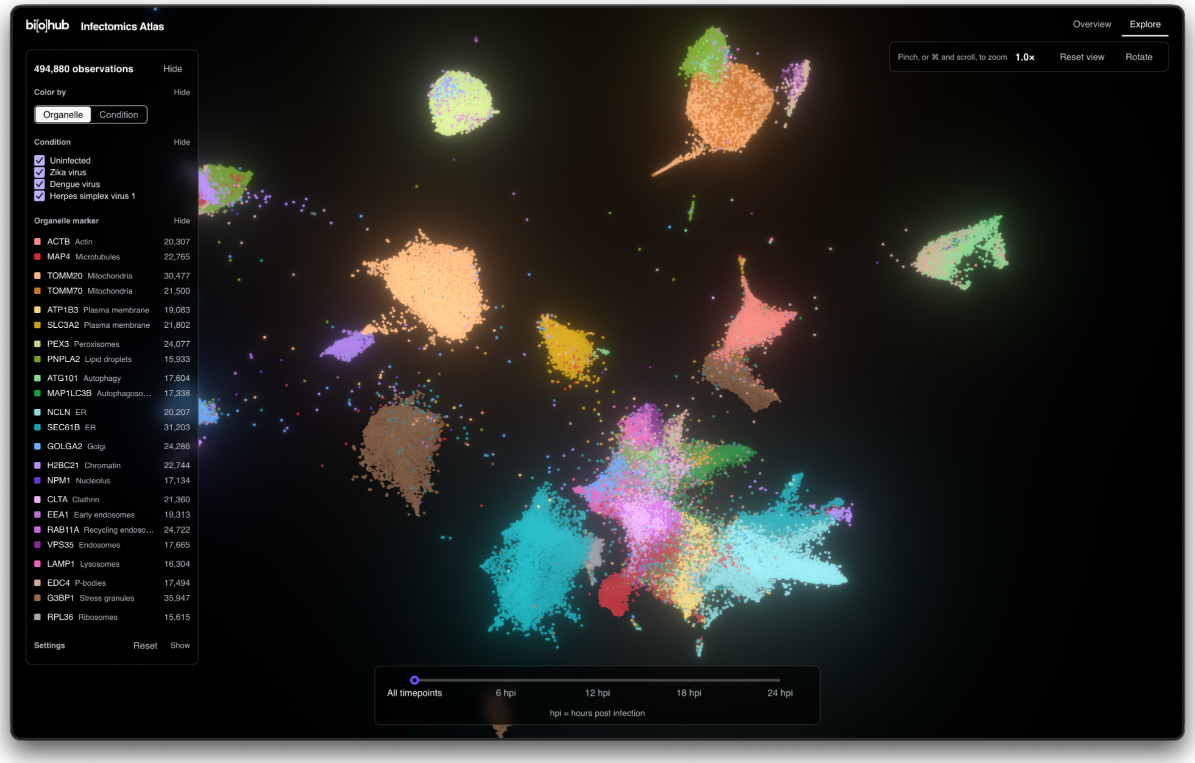


**Figure S3: UMAP of embeddings of organelles**
Screenshot of the Infectomics Imaging Atlas portal shows UMAP of embeddings of images of all markers in Organelle Box across three viral infections. The embeddings cluster by the localization pattern of the marker. Within each cluster, embeddings are separated by phenotypic shifts.

### Figure S4: Generating single-cell labels from embeddings

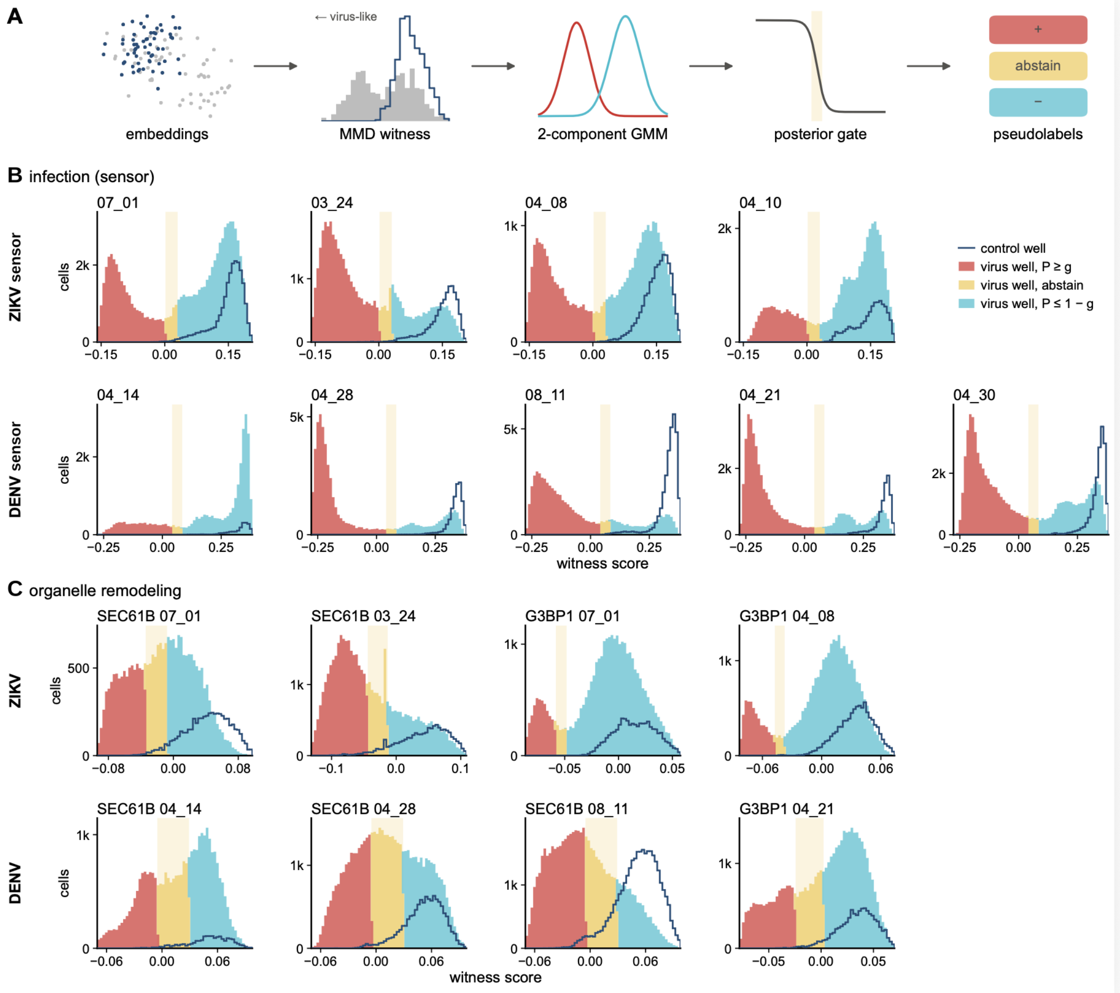


#### Figure S4: Generating single-cell labels from embeddings

(A) Process from embedding to high-confidence data-driven pseudo-label generation. An MMD witness function scores each cell's DynaCell embedding of the fluorescence channel (pAL sensor or organelle marker) by comparing the perturbation-well cells vs control-well cells of the pool of replicate experiments. For the witness scores, negative scores are virus-like. Subsequently, a two-component Gaussian mixture model (GMM) fit to the witness scores gives each cell a posterior $P(+)$. Cells with $P \geq g$ are labeled +, cells with $P \leq 1 - g$ are labeled −, and the rest abstain. (B) Infection teachers from the pAL sensor: ZIKV pAL17 (top, four datasets) and DENV pAL40 (bottom, five datasets). Each virus uses one witness and one GMM with a shared variance, both fit to all cells pooled across its datasets ($g = 0.8$). + denotes infected label. (C) Organelle-remodeling teachers for SEC61B and G3BP1. ZIKV (top): each dataset has its own witness and its own GMM, fit to ZIKV-well cells with separate variances ($g = 0.8$). Controls are labeled − by construction. DENV (bottom): one witness pooled over the three SEC61B datasets and one for G3BP1. Each has a shared-variance GMM fit to all cells ($g = 0.9$).

### Figure S5: Organelles ranked by extent of remodeling by ZIKV and DENV infection

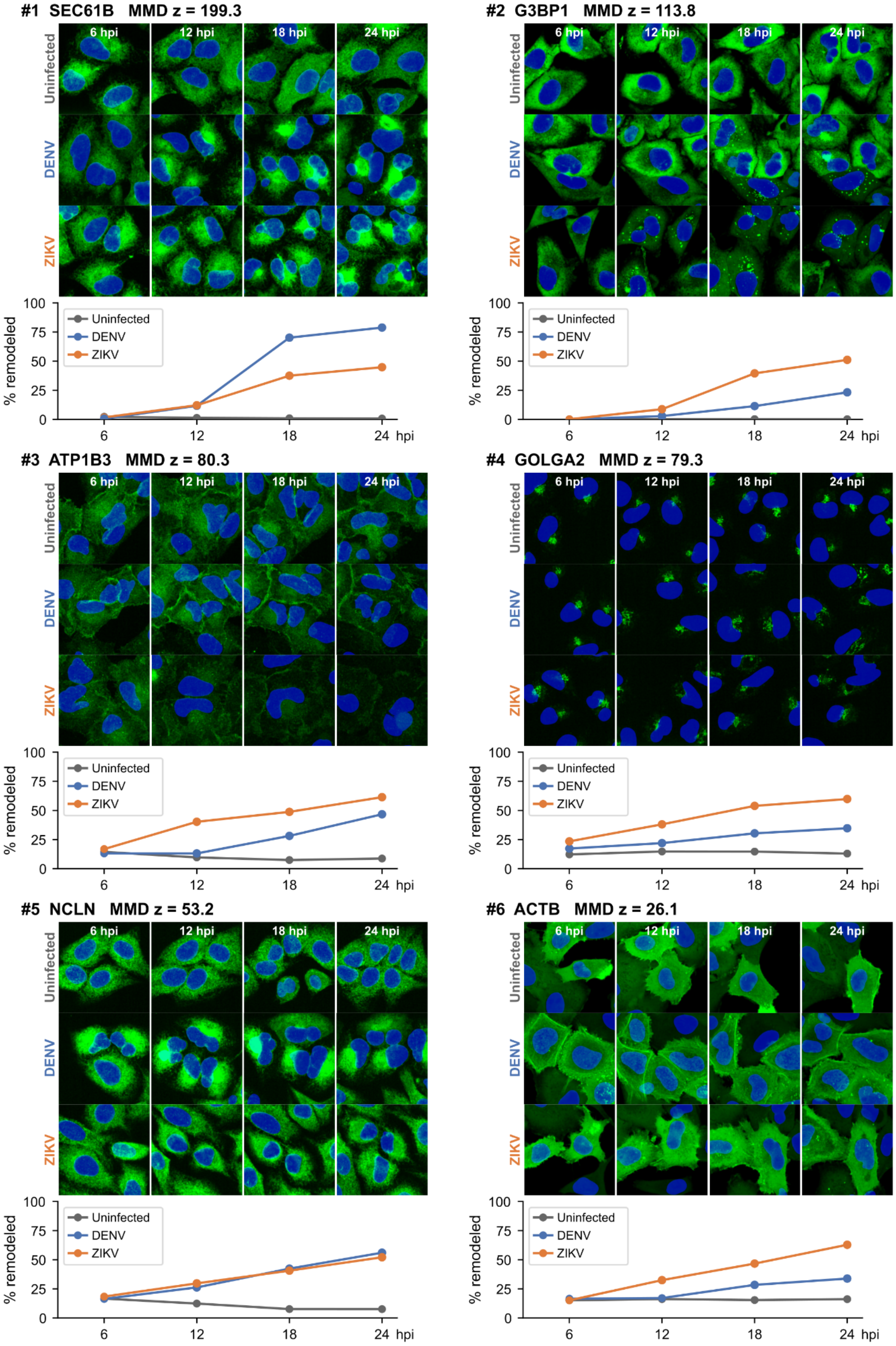

**#7 ATG101 MMD z = 25.3**

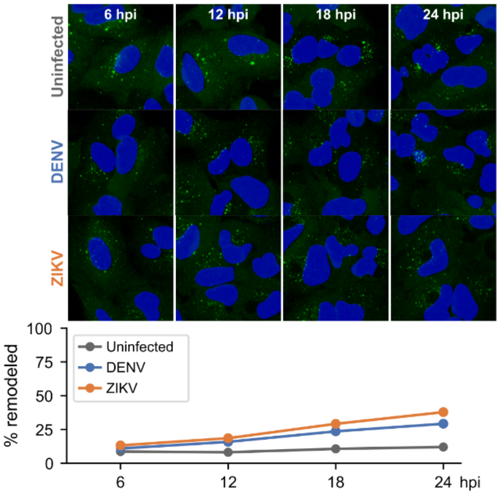


**#8 RPL36 MMD z = 23.1**

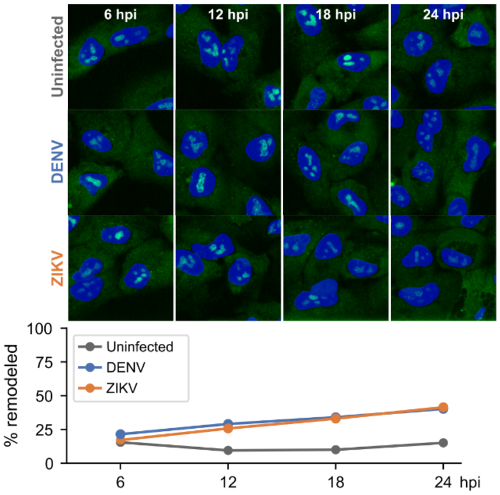


**#9 CLTA MMD z = 22.6**

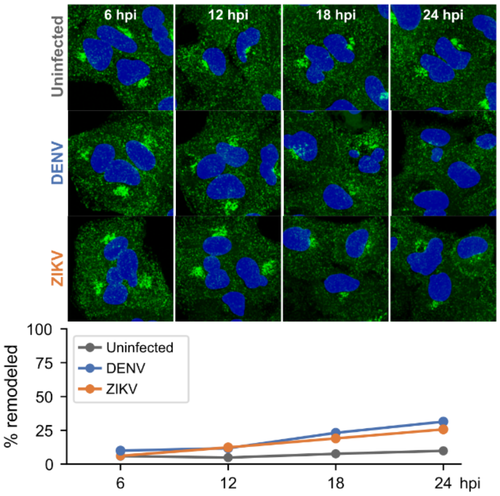


**#10 TOMM70 MMD z = 20.4**

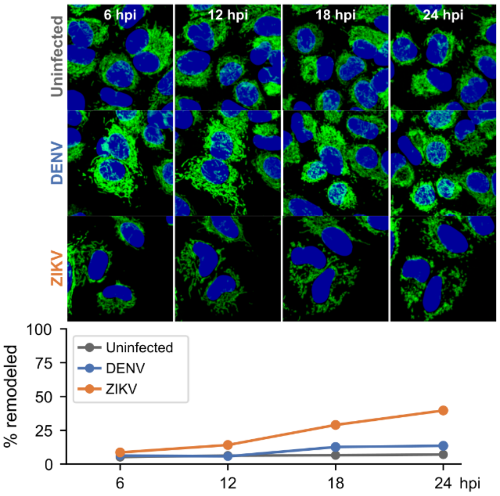


**#11 EDC4 MMD z = 19.2**

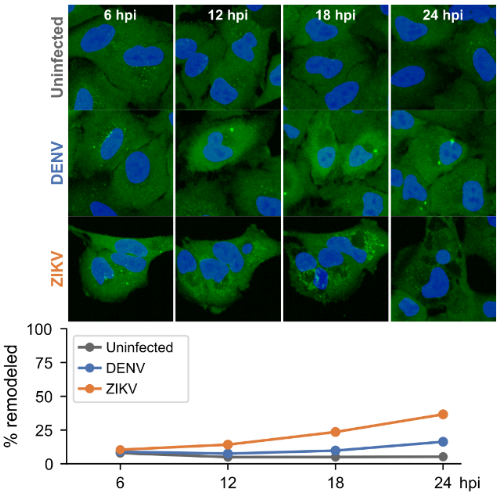


**#12 NPM1 MMD z = 18.1**

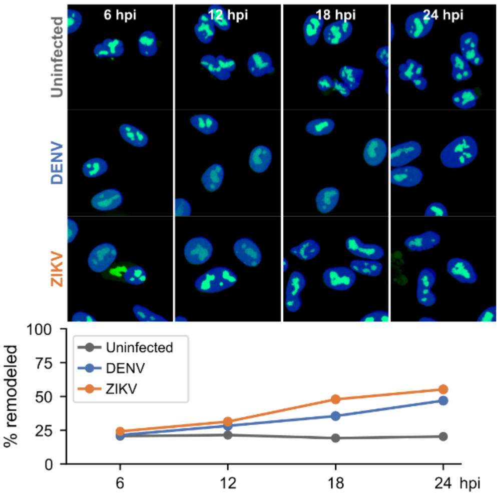

**#13 PEX3 MMD z = 17.9**

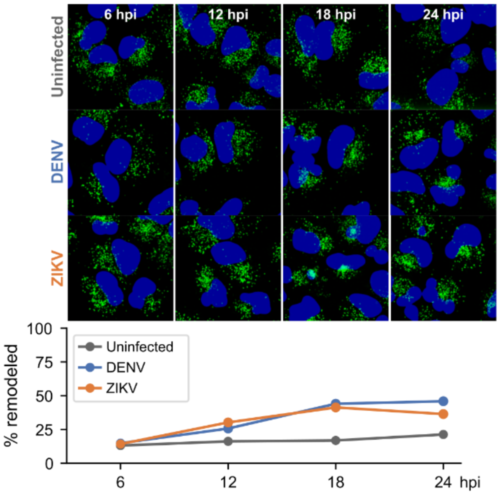



**#14 MAP1LC3B MMD z = 17.4**

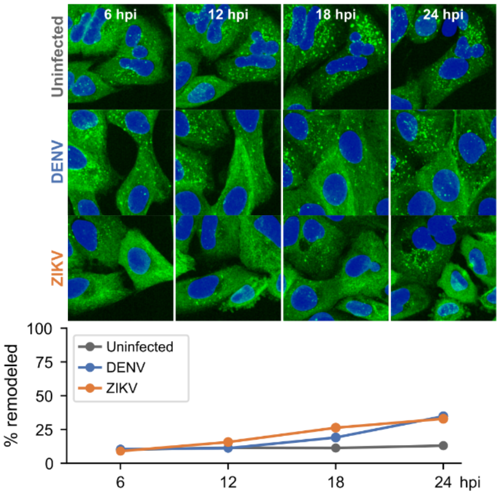



**#15 MAP4 MMD z = 13.5**

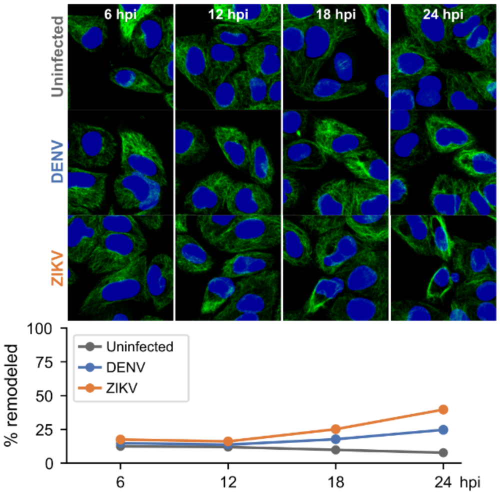



**#16 EEA1 MMD z = 11.3**

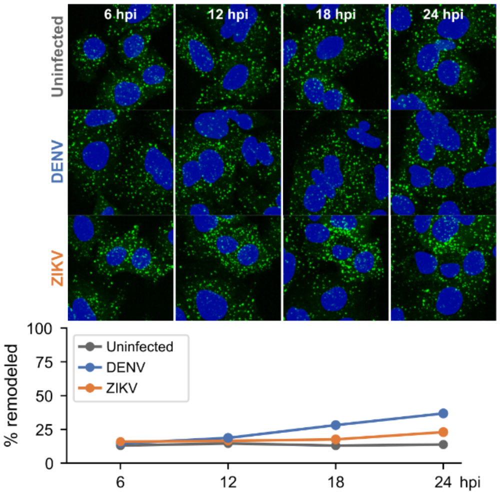



**#17 RAB11A MMD z = 10.7**

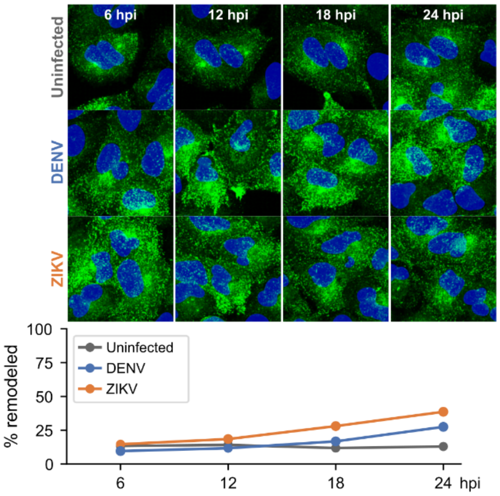



**#18 VPS35 MMD z = 9.9**

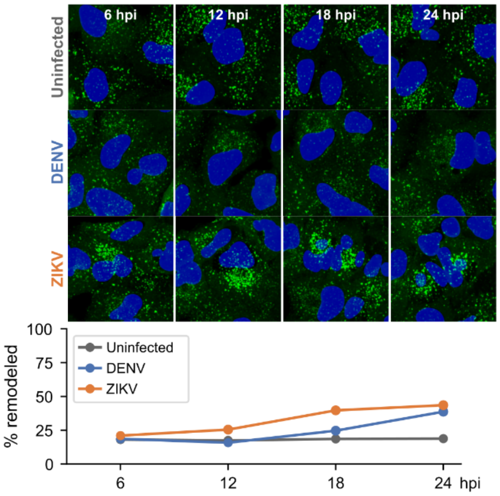

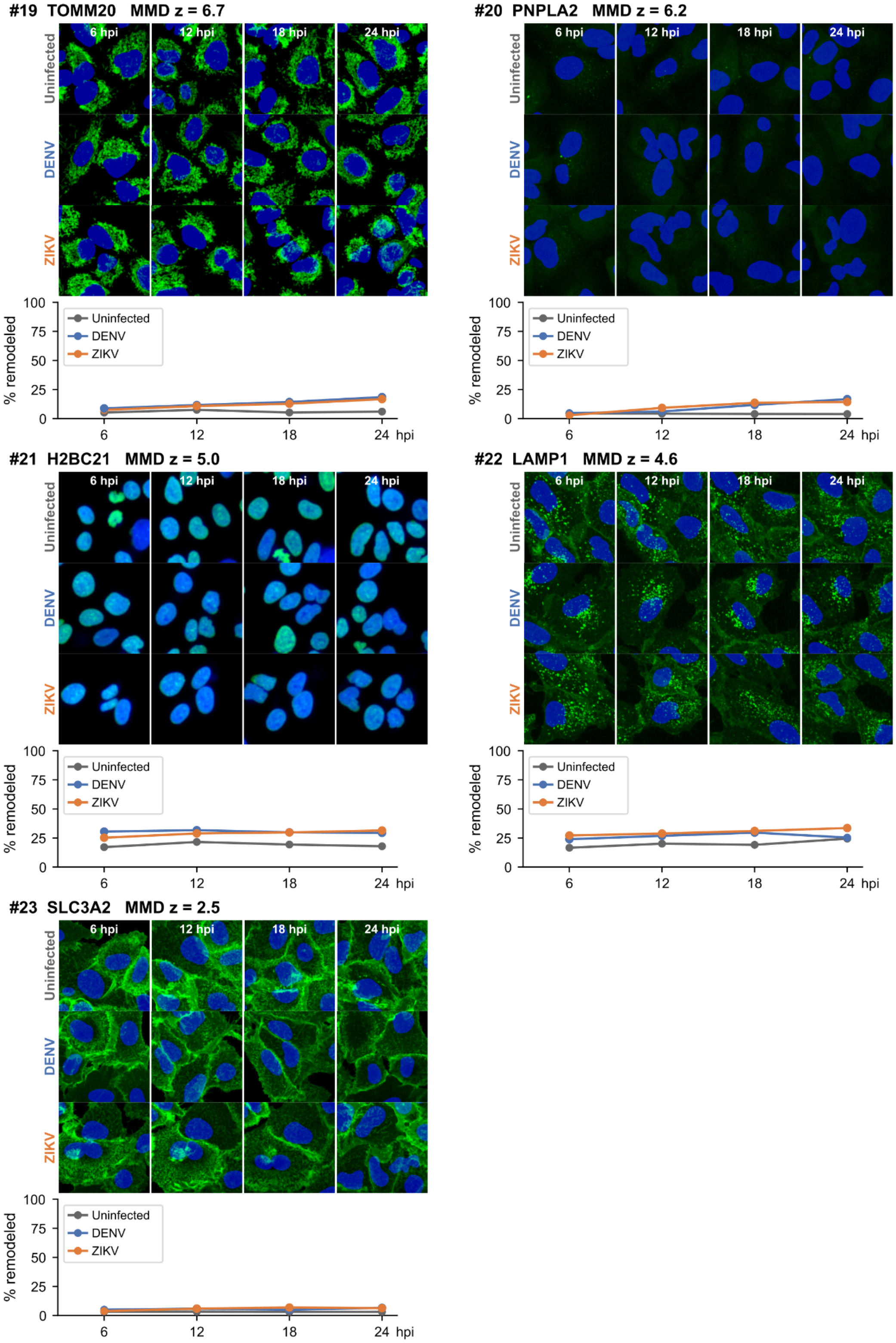


**Figure S5: Organelles ranked by extent of remodeling by ZIKV and DENV infection**

The 23 endogenously tagged cell lines were imaged every 6 hours post-infection (uninfected, DENV, and ZIKV infections at an MOI of 5) until 24 hpi. Representative snapshots over time show visible changes in organelle compartments due to remodeling during infection. Witness scoring on the DynaCLR embedding generates the plots below each cell line's snapshots, showing the percentage of cells remodeled compared to control cells.

### Table S5: Remodeling ranking of organelles for ZIKV, DENV and HSV-1 infections.

| Organelle marker | z_ZIKV | z_DENV | z_HSV-1 |
| --- | --- | --- | --- |
| **ACTB** | 26.1 | 7.1 | 140.5 |
| **ATG101** | 25.3 | 10.4 | 97.2 |
| **ATP1B3** | 80.3 | 31.3 | 58.6 |
| **CLTA** | 17.4 | 6.1 | 124.6 |
| **EDC4** | 20.4 | 2.9 | 123.7 |
| **EEA1** | 6.2 | 5.3 | 133.6 |
| **G3BP1** | 113.8 | 25.9 | 132.3 |
| **GOLGA2** | 79.3 | 36.5 | 110.1 |
| **H2BC21** | 4.7 | 5.0 | 52.5 |
| **LAMP1** | 4.6 | 3.8 | 52.2 |
| **MAP1LC3B** | 17.9 | 17.6 | 135.1 |
| **MAP4** | 13.5 | 5.6 | 96.7 |
| **NCLN** | 52.5 | 53.2 | 109.6 |
| **NPM1** | 19.2 | 5.0 | 145.5 |
| **PEX3** | 18.1 | 6.8 | 16.6 |
| **PNPLA2** | 6.2 | 6.7 | 94.5 |
| **RAB11A** | 3.0 | 11.3 | 76.3 |
| **RPL36** | 22.1 | 23.1 | 106.2 |
| **SEC61B** | 73.8 | 199.3 | 90.6 |
| **SLC3A2** | 1.4 | 2.5 | 116.8 |
| **TOMM20** | 9.9 | 4.4 | 48.1 |
| **TOMM70** | 12.9 | 22.6 | 64.5 |
| **VPS35** | 10.7 | 3.0 | 128.5 |

**Table S5: Remodeling ranking of organelles for ZIKV and DENV infection**

Each row is one organelle marker. z_ZIKV, z_DENV and z_HSV1 are the z-scored maximum mean discrepancy (MMD) between the embedding distributions of infected and uninfected cells, for ZIKV, DENV and HSV-1 infection, respectively.

### Figure S6: Generalization of DynaCell to HSV-1-infected cells.

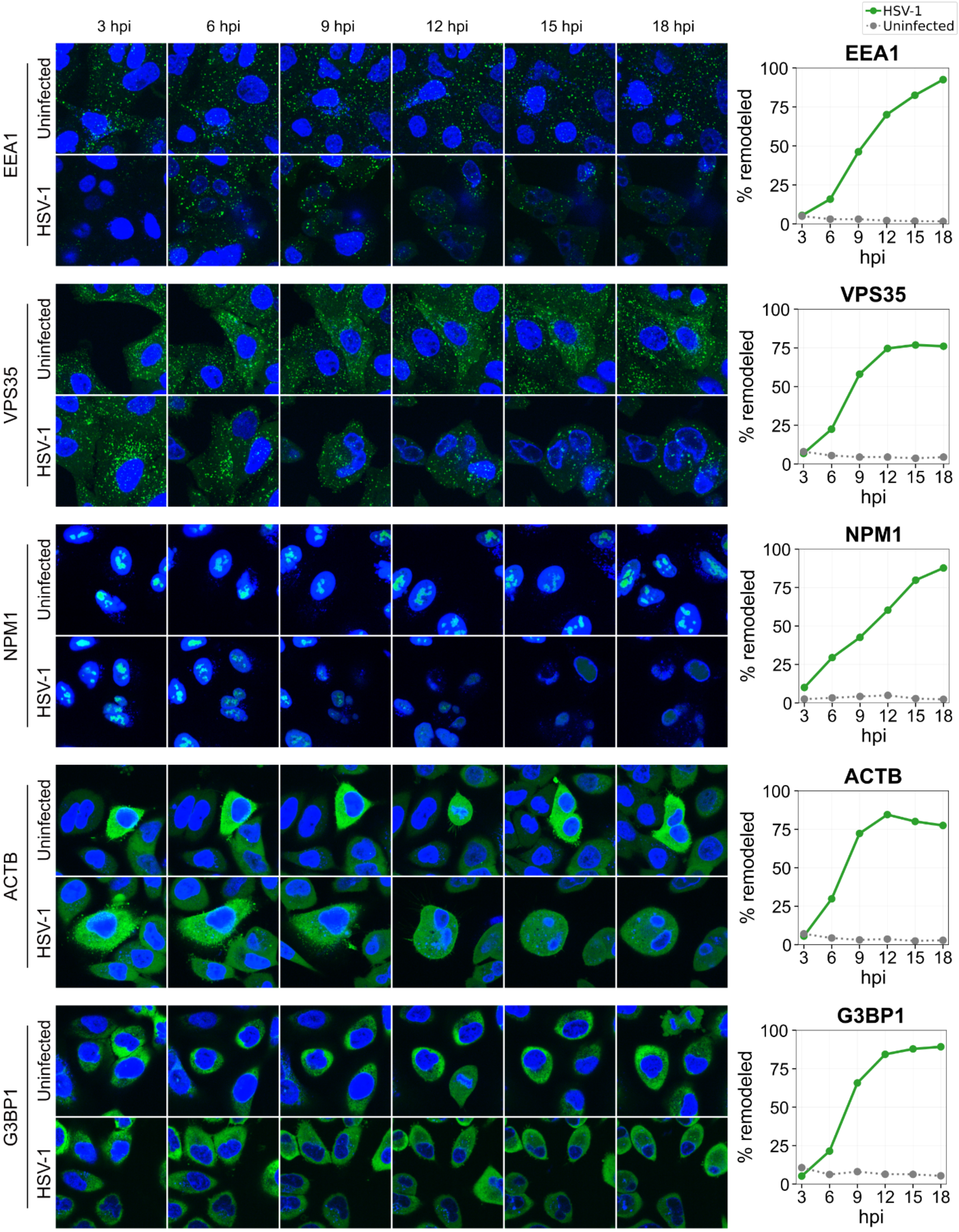

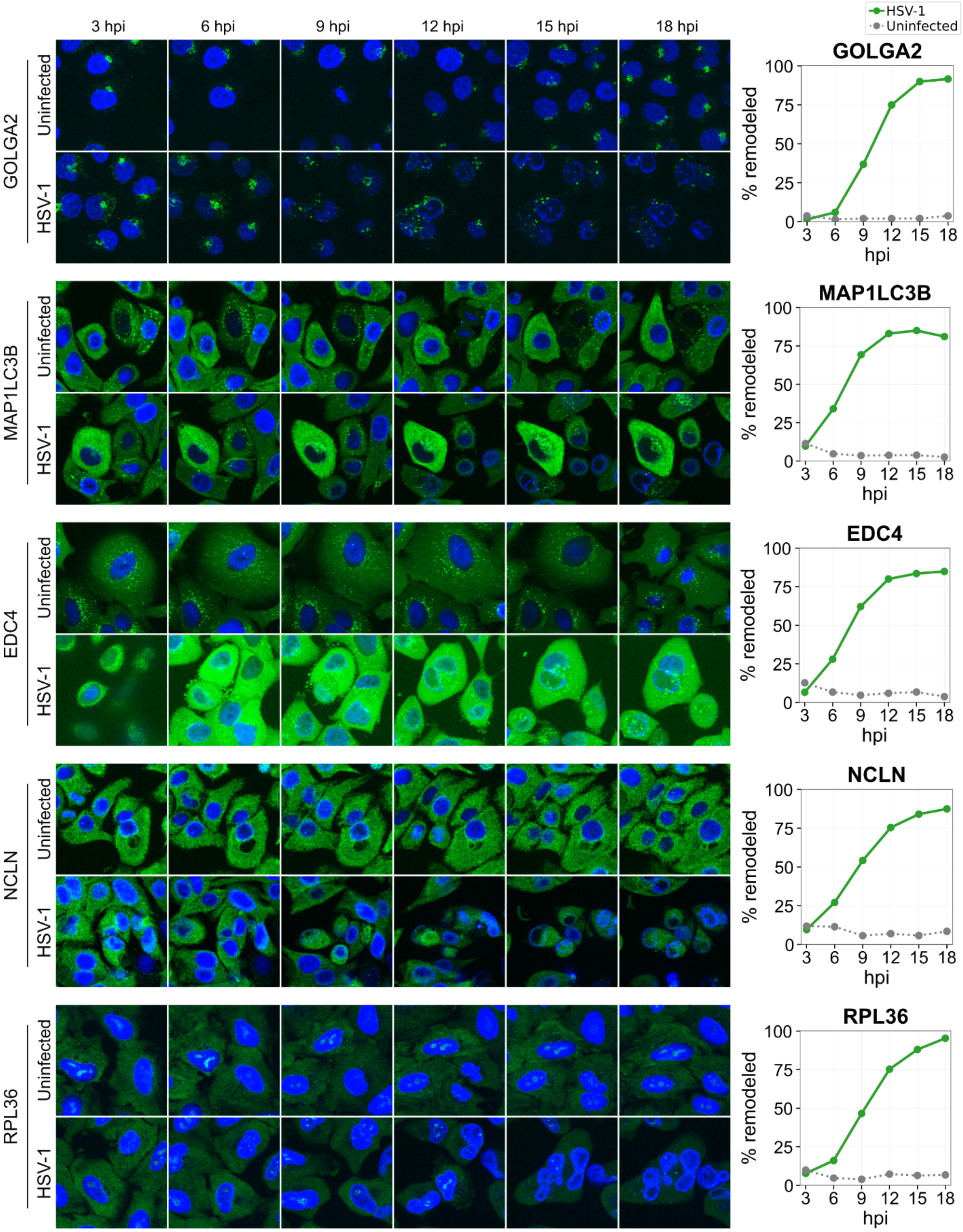

3 hpi
6 hpi
9 hpi
12 hpi
15 hpi
18 hpi
HSV-1
Uninfected
GOLGA2
Uninfected
HSV-1
GOLGA2
% remodeled
100
75
50
25
0
3 6 9 12 15 18
hpi
MAP1LC3B
Uninfected
HSV-1
MAP1LC3B
% remodeled
100
75
50
25
0
3 6 9 12 15 18
hpi
EDC4
Uninfected
HSV-1
EDC4
% remodeled
100
75
50
25
0
3 6 9 12 15 18
hpi
NCLN
Uninfected
HSV-1
NCLN
% remodeled
100
75
50
25
0
3 6 9 12 15 18
hpi
RPL36
Uninfected
HSV-1
RPL36
% remodeled
100
75
50
25
0
3 6 9 12 15 18
hpi

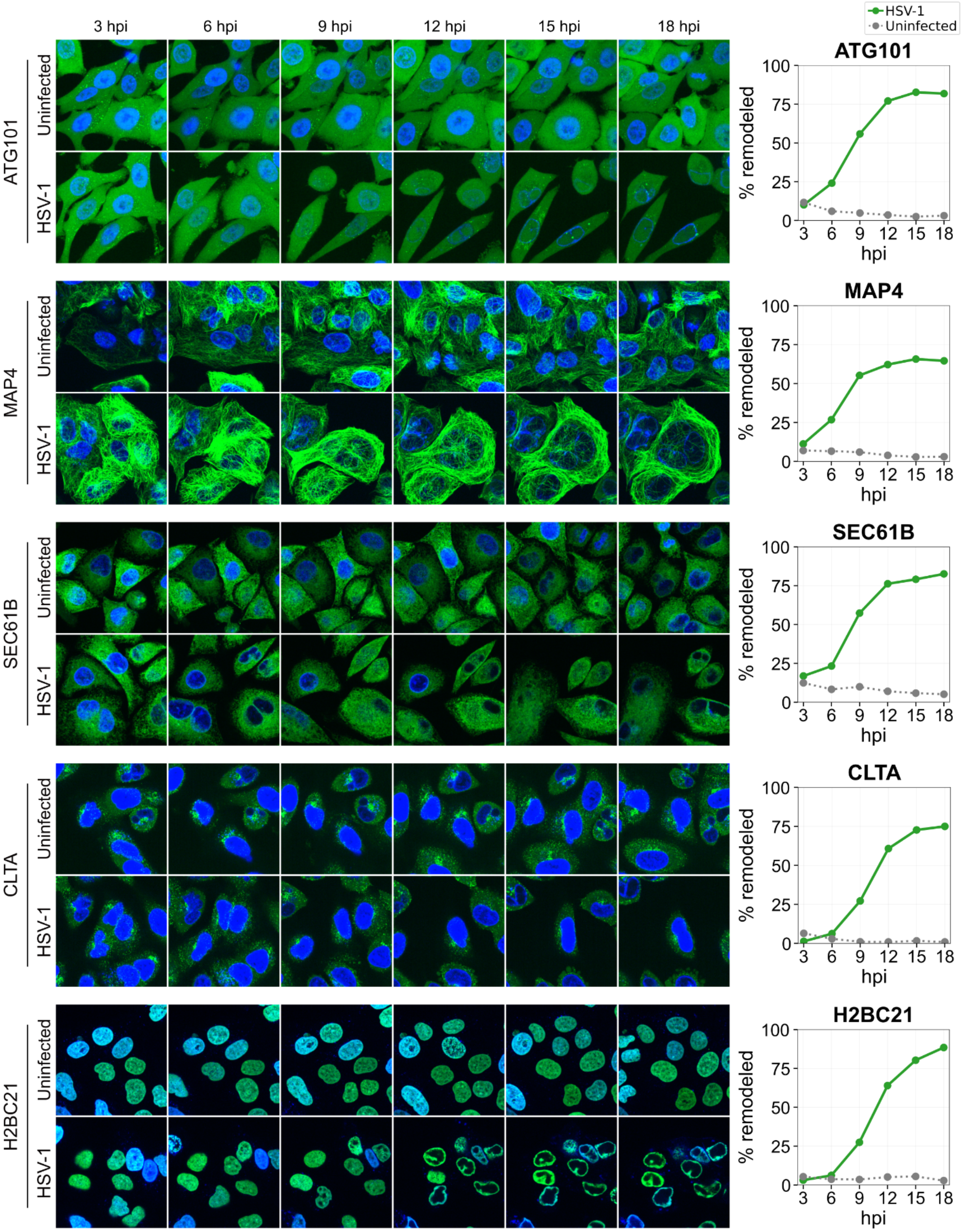

3 hpi
6 hpi
9 hpi
12 hpi
15 hpi
18 hpi
HSV-1
Uninfected
ATG101
Uninfected
HSV-1
ATG101
% remodeled
100
75
50
25
0
3 6 9 12 15 18
hpi
MAP4
Uninfected
HSV-1
MAP4
% remodeled
100
75
50
25
0
3 6 9 12 15 18
hpi
SEC61B
Uninfected
HSV-1
SEC61B
% remodeled
100
75
50
25
0
3 6 9 12 15 18
hpi
CLTA
Uninfected
HSV-1
CLTA
% remodeled
100
75
50
25
0
3 6 9 12 15 18
hpi
H2BC21
Uninfected
HSV-1
H2BC21
% remodeled
100
75
50
25
0
3 6 9 12 15 18
hpi

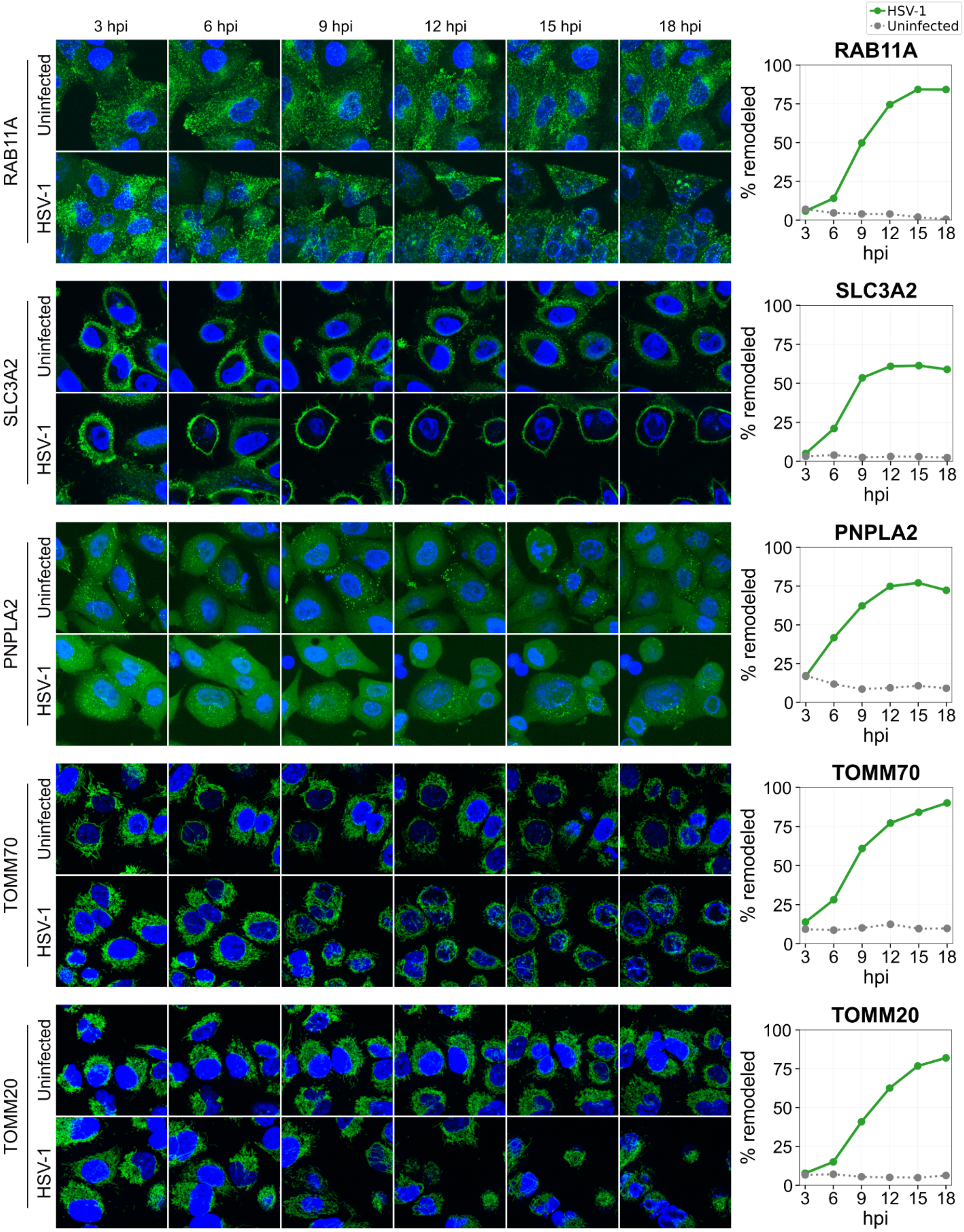

3 hpi
6 hpi
9 hpi
12 hpi
15 hpi
18 hpi
HSV-1
Uninfected
RAB11A
Uninfected
HSV-1
RAB11A
% remodeled
0
25
50
75
100
3 6 9 12 15 18
hpi
SLC3A2
Uninfected
HSV-1
SLC3A2
% remodeled
0
25
50
75
100
3 6 9 12 15 18
hpi
PNPLA2
Uninfected
HSV-1
PNPLA2
% remodeled
0
25
50
75
100
3 6 9 12 15 18
hpi
TOMM70
Uninfected
HSV-1
TOMM70
% remodeled
0
25
50
75
100
3 6 9 12 15 18
hpi
TOMM20
Uninfected
HSV-1
TOMM20
% remodeled
0
25
50
75
100
3 6 9 12 15 18
hpi

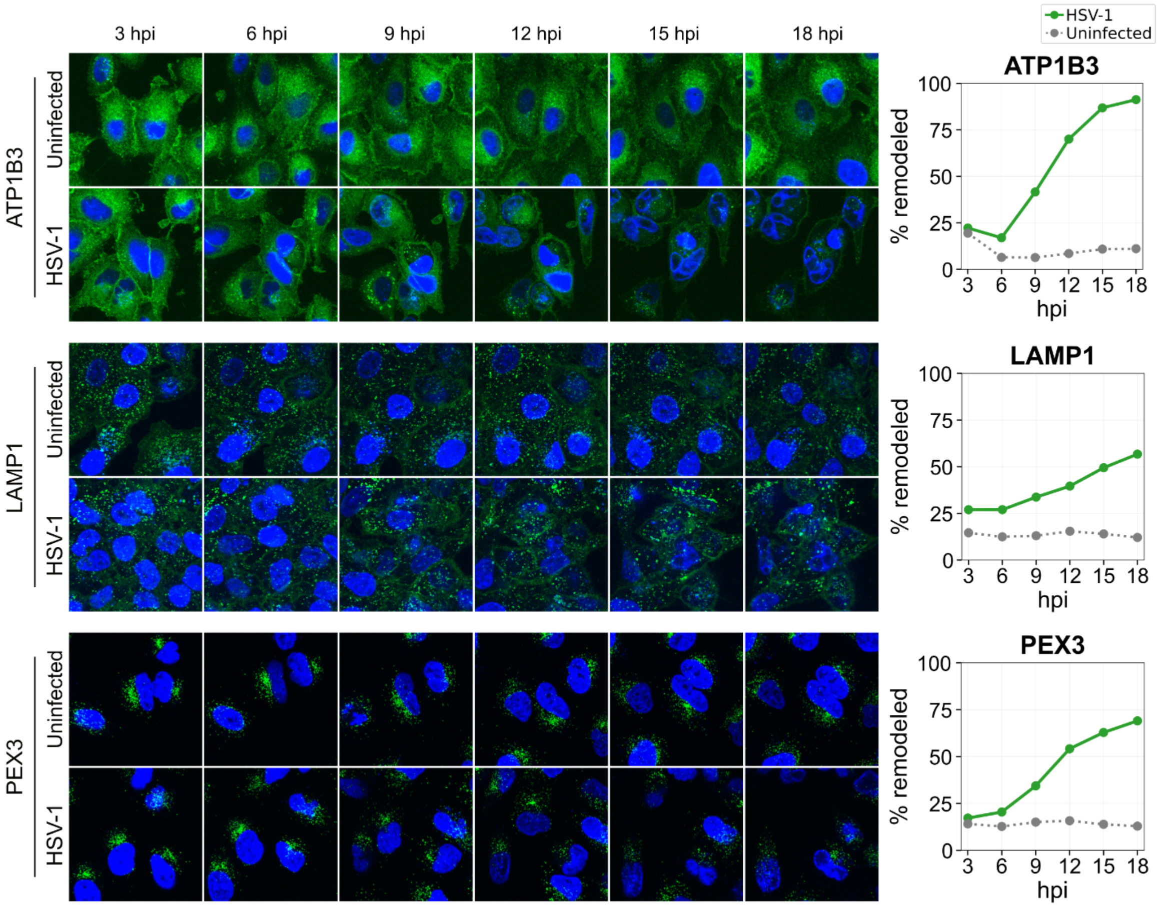


**Figure S6: Generalization of DynaCell to HSV-1-infected cells.**

The 23 endogenously tagged cell lines were imaged every 3 hours post-infection (uninfected, and with HSV-1 infection at an MOI of 3) until 18 hpi. Representative snapshots over time show visible changes in organelle compartments due to remodeling during infection. Witness scoring on the DynaCLR embedding generates the plots next to each cell line's snapshots, showing the percentage of cells remodeled compared to control cells. The cell lines are ordered from the strongest remodeling at the top to the lowest at the bottom. For the cross-virus ranking in Fig. 2F, HSV-1 data were truncated at 12 hpi to exclude timepoints with extensive cell death.

### Figure S7: Top correlated features for all organelles.

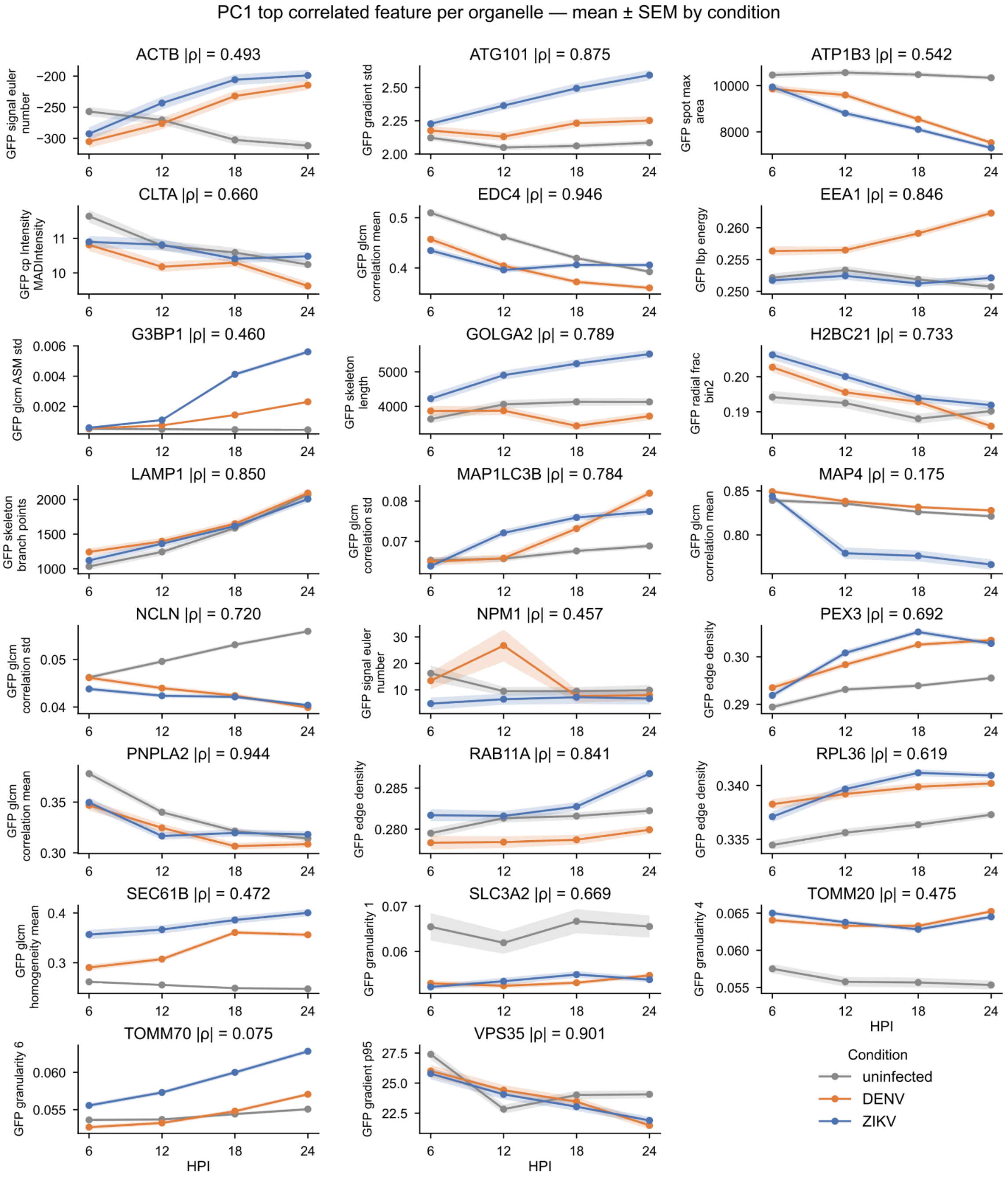


**Figure S7: Top correlated features for all organelles.**

Computed features for each organelle over the time of infection, highlighting the top features identified via Spearman rank correlation between all computed features and the $MMD^2$ values of remodeling from DynaCLR embeddings, which identifies the most significant feature related to the remodeling event for each organelle.

### Table S6: Interpretation of the changes in computed features with infection.

| organelle | Top computed feature | What it measures |
| --- | --- | --- |
| **ACTB** | signal euler number | Number of separate bright objects minus the number of dark holes enclosed inside them. High = many separate solid pieces; very negative = lacy mesh with many holes. |
| **ATG101** | gradient std | How much the steepness of bright-to-dark transitions varies across the image. High = mix of crisp structures and flat areas; low = uniformly soft or flat signal. |
| **ATP1B3** | spot max area | Area (pixels) of the largest connected bright region. High = one large continuous structure; low = signal broken into smaller pieces. |
| **CLTA** | cp Intensity MADIntensity | Spread of GFP brightness inside the nucleus (median absolute deviation, which ignores a few extreme pixels). High = uneven, patchy signal over the nucleus; low = even signal. |
| **EDC4** | glcm correlation mean | How well a pixel's brightness predicts the brightness of pixels 1-3 px away. High = large, smooth structures with gradual changes; low = speckled, fine-grained signal. |
| **EEA1** | lbp energy | Classifies each pixel's tiny neighbourhood (radius 2 px) as flat, edge, corner, spot, etc., and asks whether a few pattern types dominate. High = repetitive, uniform texture; low = many different local patterns. |
| **G3BP1** | glcm ASM std | How much texture uniformity (dominance of a few brightness pairings, e.g. dark background with a few bright spots) changes with distance or direction. High = signal concentrated into discrete bright foci on a uniform background. |
| **GOLGA2** | skeleton length | Total length (pixels) of the 1-px centre-lines of the bright regions. High = extended tubular or ribbon-like network; low = compact, condensed structures. |
| **H2BC21** | radial frac bin2 | Fraction of total signal in the 3rd of 8 concentric rings (~40-60 px) around the nucleus centre. High = more signal at that distance from the nucleus centre. |
| **LAMP1** | skeleton branch points | Number of points where the centre-lines of bright regions branch. High = highly branched, interconnected network; low = linear, unbranched or fragmented. |
| **MAP1LC3B** | glcm correlation std | How much that neighbour similarity changes between 1 px and 3 px apart, or between directions. High = structures about 1-3 px across, or oriented structures; low = same pattern at all distances and directions. |
| **MAP4** | glcm correlation mean | How well a pixel's brightness predicts the brightness of pixels 1-3 px away. High = large, smooth structures with gradual changes; low = speckled, fine-grained signal. |
| **NCLN** | glcm correlation std | How much that neighbour similarity changes between 1 px and 3 px apart, or between directions. High = structures about 1-3 px across, or oriented structures; low = same pattern at all distances and directions. |
| **NPM1** | signal euler number | Number of separate bright objects minus the number of dark holes enclosed inside them. High = many separate solid pieces; very negative = lacy mesh with many holes. |
| **PEX3** | edge density | Fraction of pixels that lie on the outline of a structure. High = many small objects or convoluted boundaries or more clustering; low = few, large or smooth objects, or more dispersion. |

| | | |
|---|---|---|
| **PNPLA2** | glcm correlation mean | How well a pixel's brightness predicts the brightness of pixels 1-3 px away. High = large, smooth structures with gradual changes; low = speckled, fine-grained signal. |
| **RAB11A** | edge density | Fraction of pixels that lie on the outline of a structure. High = many small objects or convoluted boundaries or more clustering; low = few, large or smooth objects, or more dispersion. |
| **RPL36** | edge density | Fraction of pixels that lie on the outline of a structure. High = many small objects or convoluted boundaries or more clustering; low = few, large or smooth objects, or more dispersion. |
| **SEC61B** | glcm homogeneity mean | How similar neighbouring pixels are in brightness. High = smooth, even signal; low = many abrupt bright/dark jumps (reticular or punctate texture). |
| **SLC3A2** | granularity 1 | Fraction of total signal held in bright structures about 1 px in radius (tiny puncta). High = many bright structures of that size. |
| **TOMM20** | granularity 4 | Fraction of total signal held in bright structures about 4 px in radius (medium bodies). High = many bright structures of that size. |
| **TOMM70** | granularity 6 | Fraction of total signal held in bright structures about 6 px in radius (medium-large bodies). High = many bright structures of that size. |
| **VPS35** | gradient p95 | Steepness of the sharpest 5% of bright-to-dark transitions. High = some bright, sharply outlined structures; low = blurry, diffuse signal. |

### Figure S8: Spatial correlation between remodeled organelles and viral replication machinery (dsRNA and NS3).

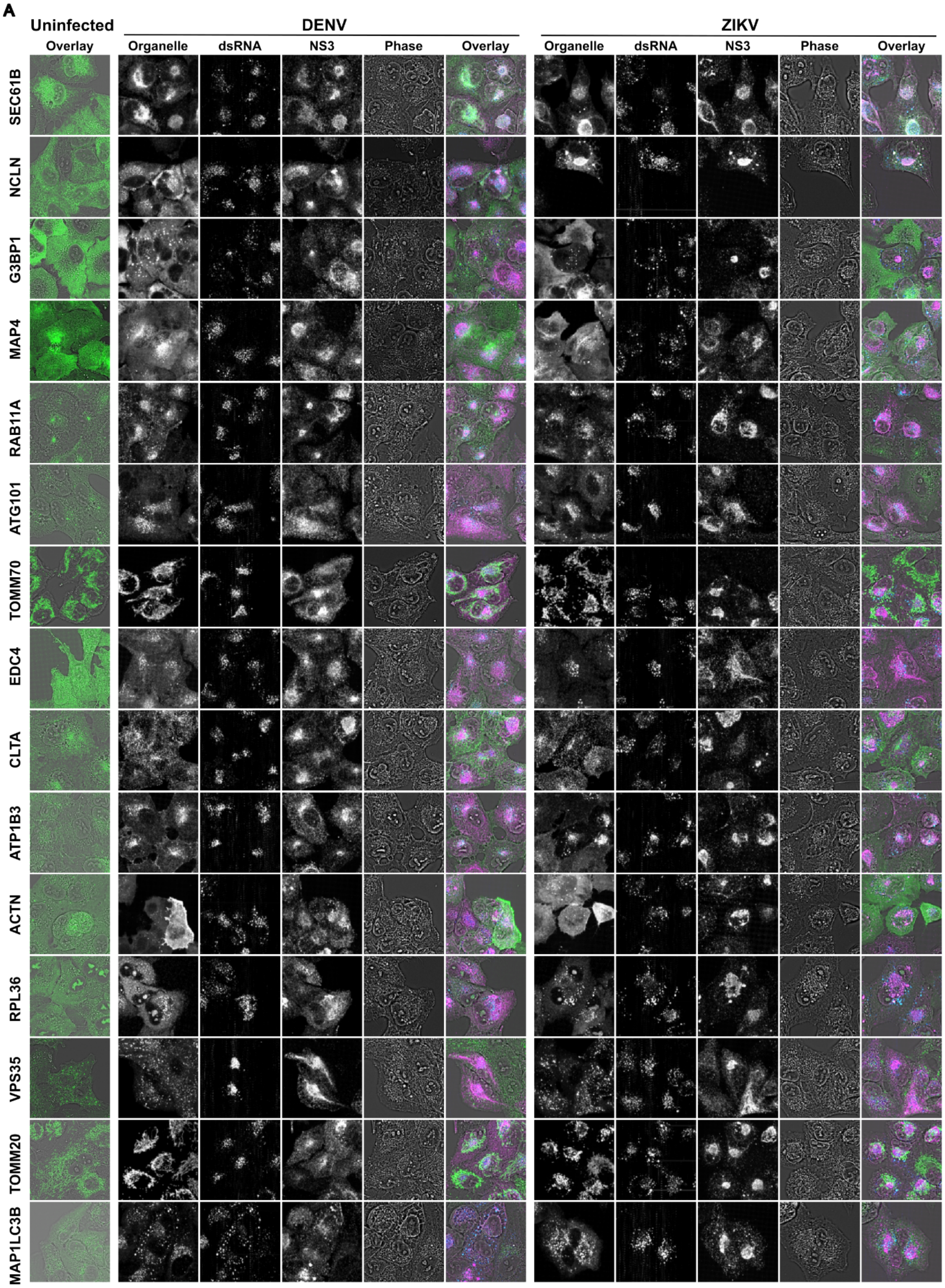

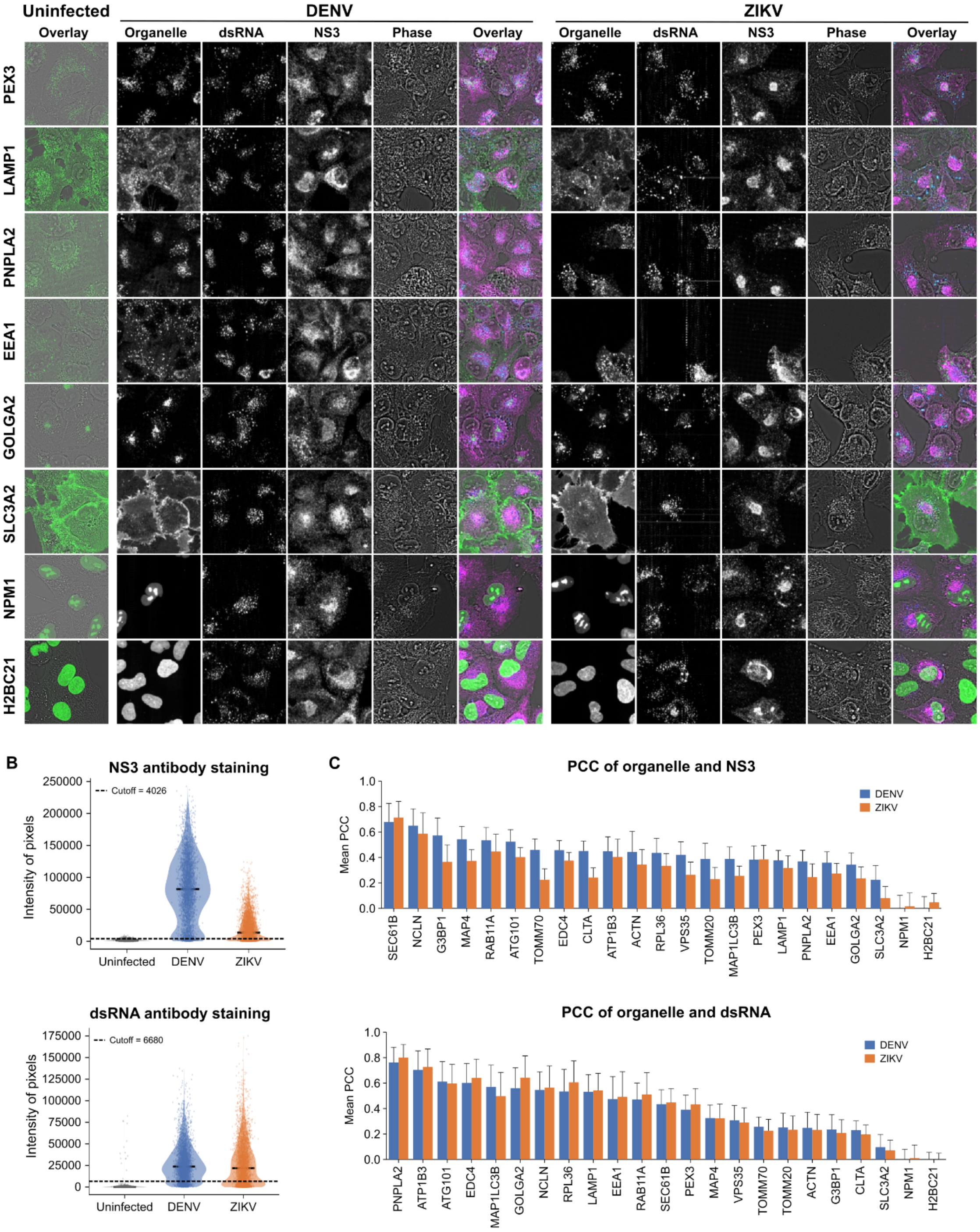


**Figure S8: Spatial correlation between remodeled organelles and viral replication machinery (dsRNA and NS3).**

Spatial correlation between host organelles and viral replication machinery. (A) DENV- and ZIKV-infected cells were fixed and immunostained for double-stranded RNA (dsRNA) and viral non-structural protein 3 (NS3). (B) Quantification of dsRNA and NS3 expression levels in uninfected versus infected cells. (C) Identification of host organelles with the highest correlation to NS3 and dsRNA signals with PCC.

### Figure S9: MK-0608 treatment mitigates late-stage organelle remodeling

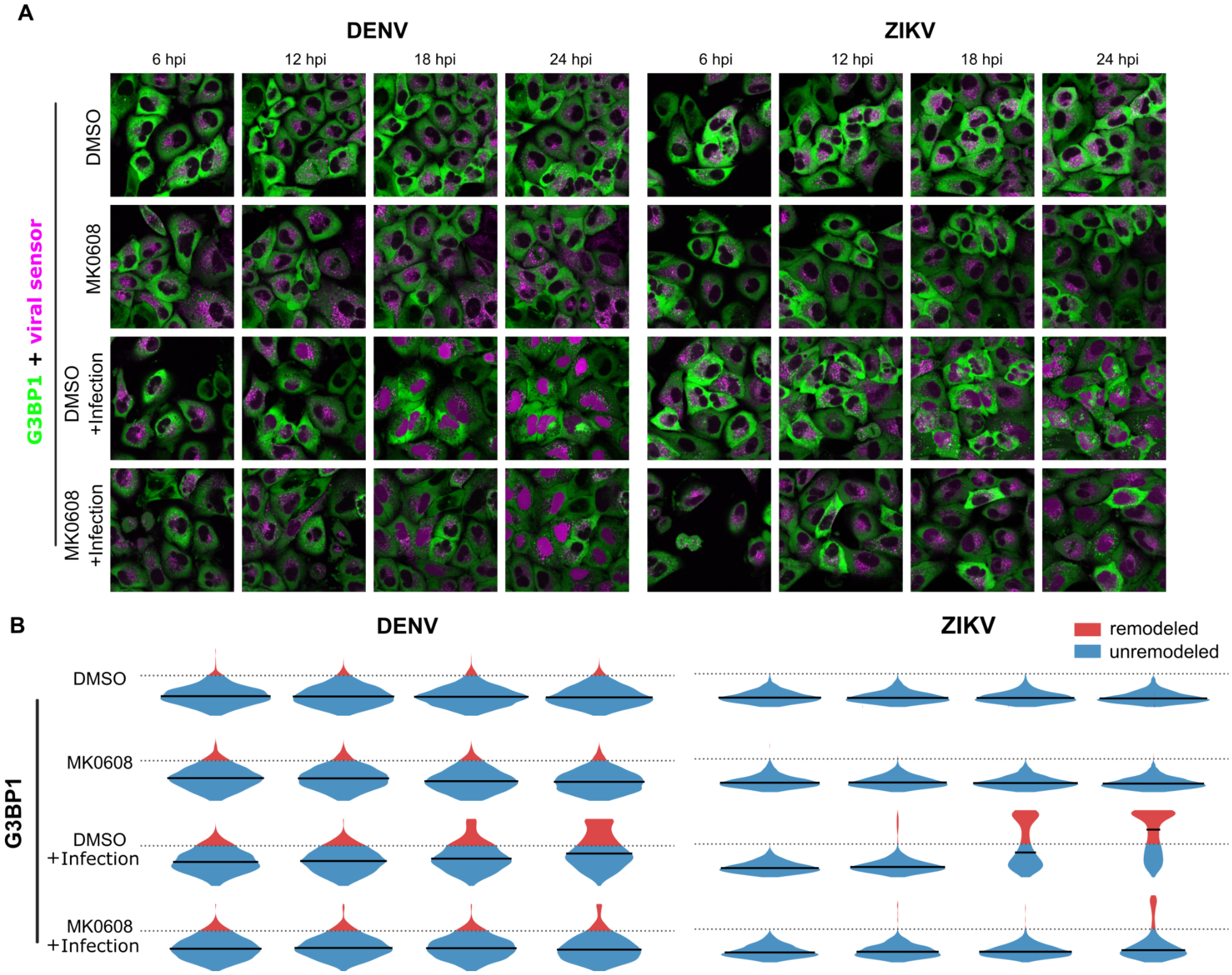



**Figure S9: MK-0608 treatment mitigates late-stage organelle remodeling**

A) Representative field-of-view snapshots of G3BP1 showing that MK-0608 treatment reduces both viral sensor translocation and overall organelle remodeling in DENV- and ZIKV-infected cells compared to untreated, infected controls. B) Time-course mini-violin plots demonstrate that the drug alone does not affect organelle morphology, while treatment leads to a marked reduction in both viral sensor translocation and organelle remodeling during infection.

### Figure S10: Temporal dynamics of 3 organelles (SEC61B, G3BP1, TOMM20) and phase during viral infections

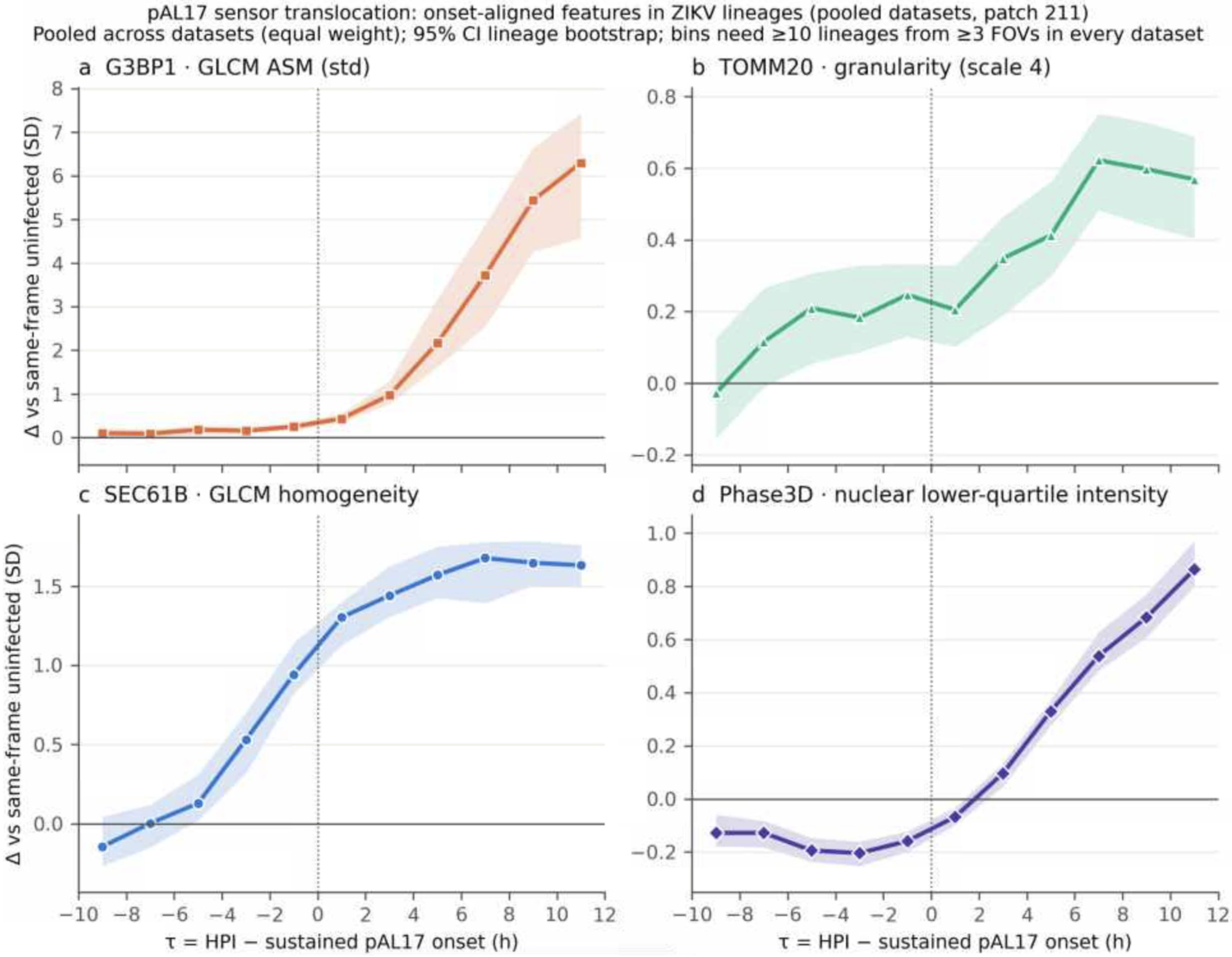



**Figure S10: Temporal dynamics of 3 organelles (SEC61B, G3BP1, TOMM20) and phase during viral infections**

Temporal alignment of tracks was performed based on the onset of sensor translocation for the G3BP1, TOMM20, and SEC61B markers, as well as the phase channel. The plots illustrate the trends of relevant computed features across each channel, demonstrating an increase in feature values over the duration of infection. Notably, feature changes manifest following translocation in G3BP1 and phase, whereas they occur prior to translocation in SEC61B and TOMM20.

### Table S7. Phase classification across control and ZIKV wells.

| Phase3D model | Endpoint (marker) | AUROC | Average precision | Precision (%) | Recall (%) |
| --- | --- | --- | --- | --- | --- |
| Static, 1 frame | Infection (pAL17) | 0.799 | 0.768 | 82.3 | 45.9 |
| Single-task TCN, 5 frames | Infection (pAL17) | 0.840 | 0.822 | 85.6 | 51.2 |
| Two-head TCN, 5 frames | Infection (pAL17) | **0.841** | **0.822** | **85.0** | **54.4** |
| Static, 1 frame | Remodeling (SEC61B) | **0.904** | **0.910** | **96.4** | **46.4** |
| Single-task TCN, 5 frames | Remodeling (SEC61B) | **0.919** | **0.928** | **95.7** | **58.5** |
| Two-head TCN, 5 frames | Remodeling (SEC61B) | **0.919** | **0.932** | **95.9** | **59.7** |

**Table S7. Phase classification across control and ZIKV wells.**

Precision and recall use thresholds targeting 5% control false positives.

### Table S8: Perturbation detection

#### A. input: Phase3D — AUROC ↑

| Embedding | ID: ZIKV | ID: DENV | OOD: HSV-1 |
| --- | --- | --- | --- |
| DynaCLR-2D-MIP | 0.614 | **0.783** | 0.867 ± 0.032 |
| ConvNeXt-Tiny–ImageNet | 0.629 | 0.601 | 0.855 ± 0.031 |
| DINOv3–ConvNeXt-Tiny | 0.580 | 0.558 | 0.819 ± 0.035 |
| DINOv3–ViT-L | 0.594 | 0.605 | 0.859 ± 0.027 |
| CELL-DINO | 0.628 | 0.702 | **0.897 ± 0.028** |
| CELL-DINO + MLP-block1 | **0.643** | 0.760 | 0.892 ± 0.027 |

#### B. input: viral sensor — AUROC ↑

| Representation | ID: ZIKV | ID: DENV | OOD: HSV-1 |
| --- | --- | --- | --- |
| DynaCLR-2D-MIP | **0.785 ± 0.045** | **0.980** | **0.894 ± 0.032** |
| ConvNeXt-Tiny–ImageNet | 0.697 ± 0.082 | 0.944 | 0.786 ± 0.043 |
| DINOv3–ConvNeXt-Tiny | 0.673 ± 0.025 | 0.839 | 0.797 ± 0.042 |
| DINOv3–ViT-L | 0.704 ± 0.027 | 0.909 | 0.803 ± 0.042 |
| CELL-DINO | 0.759 ± 0.032 | 0.971 | 0.803 ± 0.043 |
| CELL-DINO + MLP-block1 | 0.780 ± 0.025 | 0.975 | 0.802 ± 0.043 |

#### C. input: organelle marker— AUROC ↑

| Representation | ID: ZIKV | ID: DENV | OOD: HSV-1 |
| --- | --- | --- | --- |
| DynaCLR-2D-MIP | **0.848** | 0.636 | 0.859 ± 0.045 |
| ConvNeXt-Tiny–ImageNet | 0.682 | 0.746 | 0.829 ± 0.053 |
| DINOv3–ConvNeXt-Tiny | 0.586 | 0.710 | 0.803 ± 0.050 |
| DINOv3–ViT-L | 0.696 | 0.751 | 0.843 ± 0.047 |
| CELL-DINO | 0.743 | 0.801 | **0.880 ± 0.045** |
| CELL-DINO + MLP-block1 | 0.786 | **0.809** | 0.877 ± 0.043 |

### Table S9: Temporal representation quality

ID: DynaCLR-2D-MIP overlaps encoder training. OOD: external experiments.

#### A. VisCy smoothness and dynamic range

| Virus | Representation | ID smoothness ↓ | OOD smoothness ↓ | ID dynamic range ↑ | OOD dynamic range ↑ |
| --- | --- | --- | --- | --- | --- |
| ZIKV | DynaCLR-2D-MIP | **0.144 ± 0.045** | **0.196 ± 0.049** | **1.087 ± 0.171** | **0.984 ± 0.111** |
| ZIKV | CELL-DINO | 0.273 ± 0.062 | 0.254 ± 0.058 | 0.867 ± 0.083 | 0.897 ± 0.119 |
| ZIKV | CELL-DINO + MLP-block1 | 0.300 ± 0.071 | 0.306 ± 0.066 | 0.850 ± 0.084 | 0.831 ± 0.115 |
| DENV | DynaCLR-2D-MIP | **0.163 ± 0.055** | **0.188 ± 0.058** | **1.024 ± 0.104** | **1.041 ± 0.137** |
| DENV | CELL-DINO | 0.343 ± 0.091 | 0.253 ± 0.071 | 0.805 ± 0.125 | 0.924 ± 0.144 |
| DENV | CELL-DINO + MLP-block1 | 0.367 ± 0.101 | 0.297 ± 0.081 | 0.774 ± 0.146 | 0.866 ± 0.136 |

#### B. Local continuity on OOD experiments — adjacent-frame/shuffled-time distance ↓

| Virus | Input | DynaCLR-2D-MIP | CELL-DINO | CELL-DINO + MLP-block1 |
| --- | --- | --- | --- | --- |
| ZIKV | Phase3D | **0.695** | 0.758 | 0.742 |
| DENV | Phase3D | **0.678** | 0.747 | 0.729 |
| ZIKV | Fluorescence | **0.657** | 0.711 | 0.706 |
| DENV | Fluorescence | **0.647** | 0.706 | 0.699 |

### Table S10: Contribution of multiple frames

#### A. Phase3D prediction of model-derived viral sensor (pAL17) labels — AUROC ↑

| Representation | Classifier evaluation | Single frame | Mean pooling, k=5 | Median pooling, k=5 | Ordered TCN, k=5 |
| --- | --- | --- | --- | --- | --- |
| DynaCLR-2D-MIP | ID: field holdout | 0.850 ± 0.012 | 0.860 ± 0.014 | 0.852 ± 0.014 | **0.875 ± 0.010** |
| CELL-DINO | ID: field holdout | 0.875 ± 0.010 | 0.896 ± 0.007 | 0.885 ± 0.007 | **0.905 ± 0.007** |
| CELL-DINO + MLP-block1 | ID: field holdout | 0.882 ± 0.013 | 0.905 ± 0.012 | 0.894 ± 0.011 | **0.911 ± 0.011** |
| DynaCLR-2D-MIP | OOD: acquisition holdout | 0.816 ± 0.041 | 0.812 ± 0.045 | 0.804 ± 0.046 | **0.839 ± 0.042** |
| CELL-DINO | OOD: acquisition holdout | 0.845 ± 0.040 | 0.861 ± 0.042 | 0.853 ± 0.041 | **0.875 ± 0.040** |
| CELL-DINO + MLP-block1 | OOD: acquisition holdout | 0.849 ± 0.036 | 0.863 ± 0.042 | 0.855 ± 0.036 | **0.876 ± 0.038** |

Ordered five-frame TCNs improve pAL17 prediction over single-frame and pooled-frame inputs across all three representations.

Values are AUROC mean ± SD across field or acquisition folds.

Each encoder uses its own fluorescence labels; bold compares frame methods within each encoder.

### Figure S11: Label-free classification of cell cycle state over time learned from PCNA cell cycle phase marker

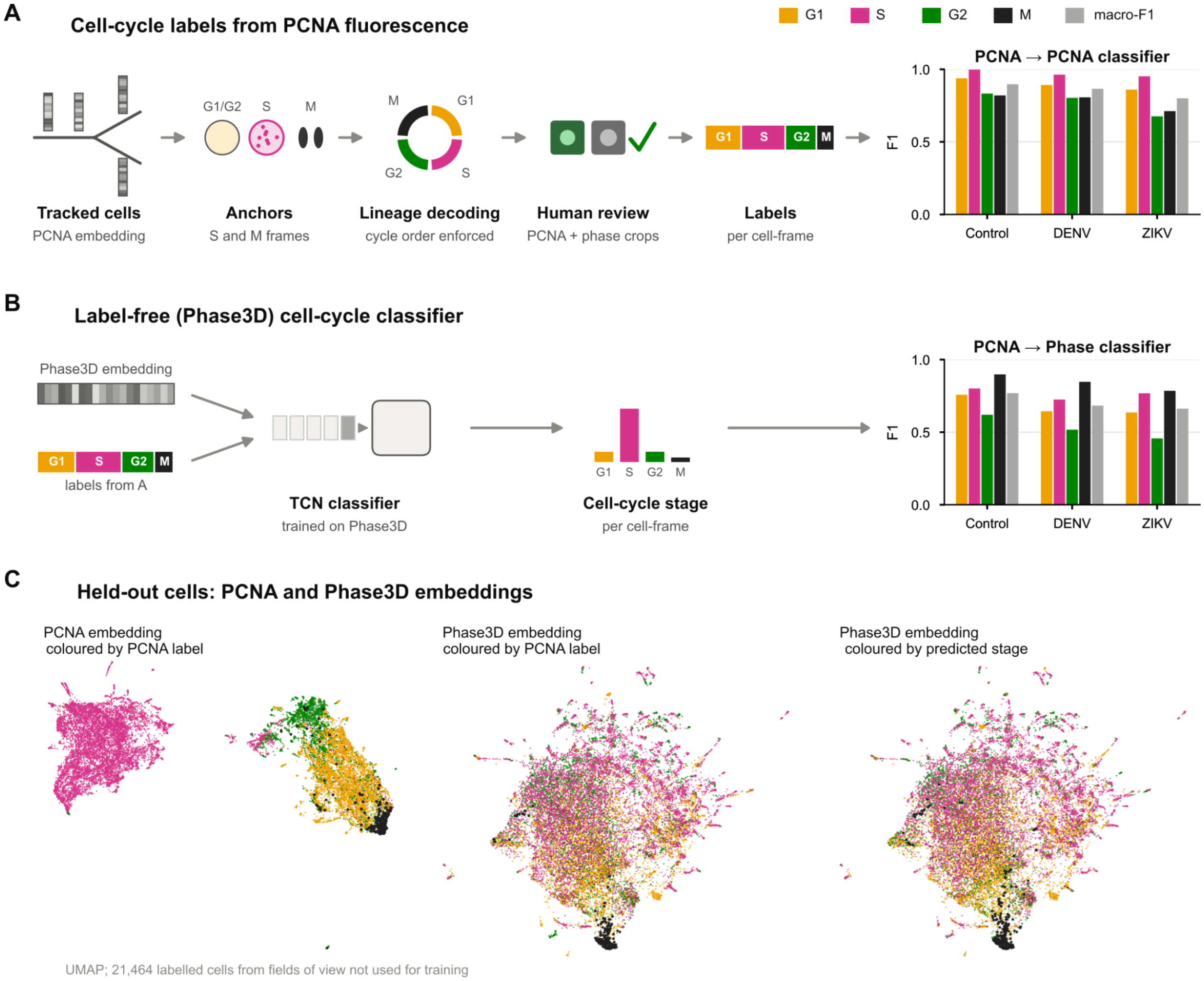



**Figure S11: Label-free classification of cell cycle state over time learned from PCNA cell cycle phase marker**

The construction of the label-free classifier for cell cycle stages required two distinct workflows: the first generated cell cycle stage labels from PCNA imaging data, and the second used these labels to train a PCNA-to-phase cell cycle stage classifier.

A. Because the PCNA fluorescence signal is identical in the G1 and G2 phases, and the signal disappears during mitosis—making it difficult to distinguish mitotic cells from untagged cells—our approach integrates precise cell tracking with fluorescence intensity measurements to assign accurate cell cycle stage labels.

B. Furthermore, the PCNA-derived cell cycle labels are used to train a TCN classifier for predicting cell cycle stages directly from label-free channels.

### Figure S12: Cell-cycle-stratified remodeling of ER, G3BP1 puncta, mitochondria, and phase features during ZIKV infection.

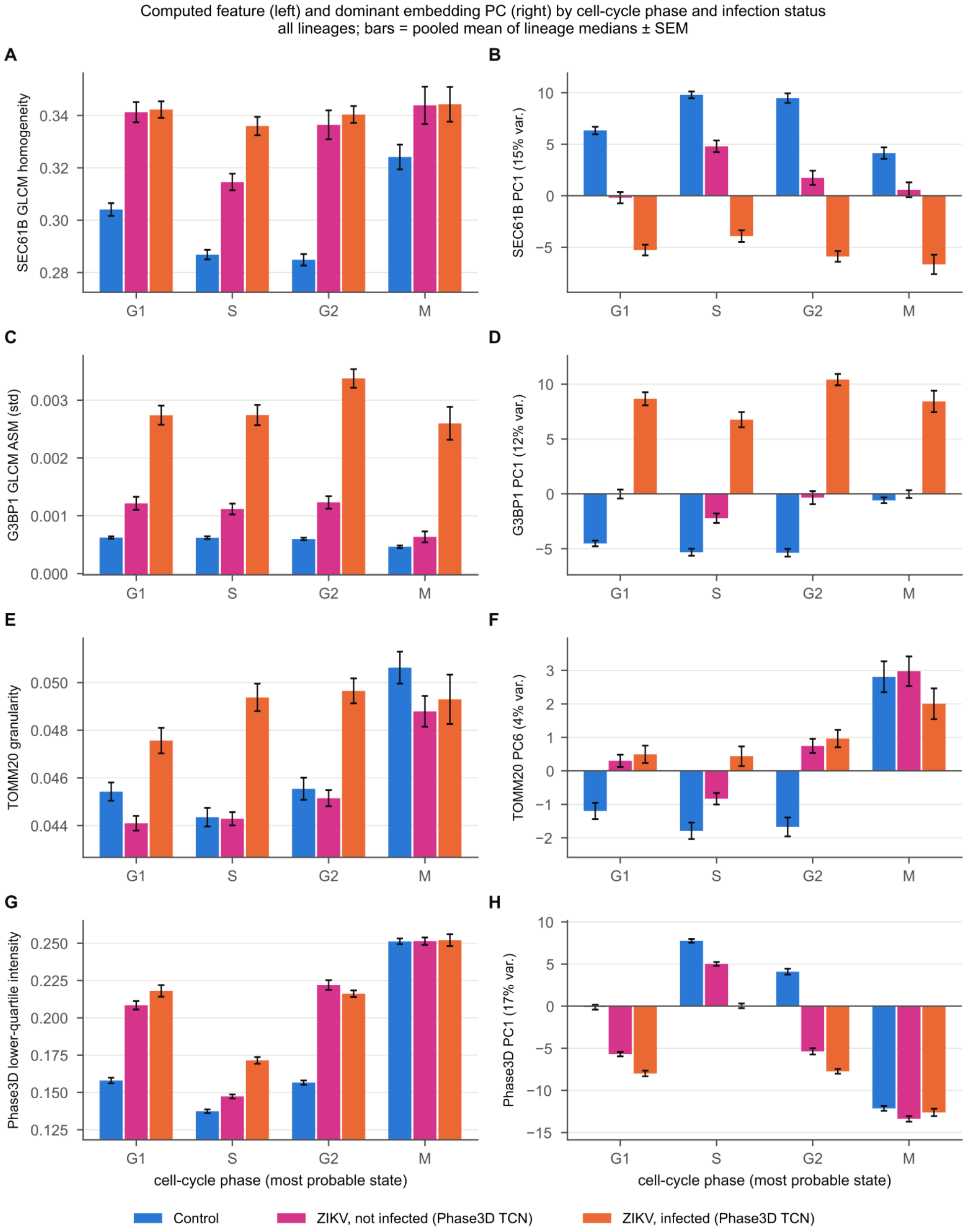



**Figure S12: Cell-cycle-stratified remodeling of ER, G3BP1 puncta, mitochondria, and phase features during ZIKV infection.**

A549-SEC61B, -G3BP1, and -TOMM20 cells carrying the ZIKV sensor were infected with ZIKV (MOI 5) and imaged every 30 min. Tracked lineages were classified as infected or uninfected by the label-free TCN infection classifier, and each cell was assigned a cell-cycle phase (G1, S, G2, or M; most probable state) by the label-free TCN cell-cycle classifier. Both classifiers use Phase3D DynaCell embeddings. Groups are control wells (blue), ZIKV-exposed cells predicted to be uninfected (magenta), and ZIKV-infected cells (orange).

Left panels show computed features (Table S6): SEC61B GLCM homogeneity (A), G3BP1 GLCM ASM std (C), TOMM20 granularity (E), and Phase3D lower-quartile intensity (G). Right panels show the dominant embedding principal component for the same channel. For TOMM20, PC6 was selected for its correlation with granularity rather than for variance explained. PC sign is arbitrary.

Bars show the mean of per-lineage medians ± SEM

### Figure S13: Remodeling analysis of infected cells that successfully progress through all cell cycle stages

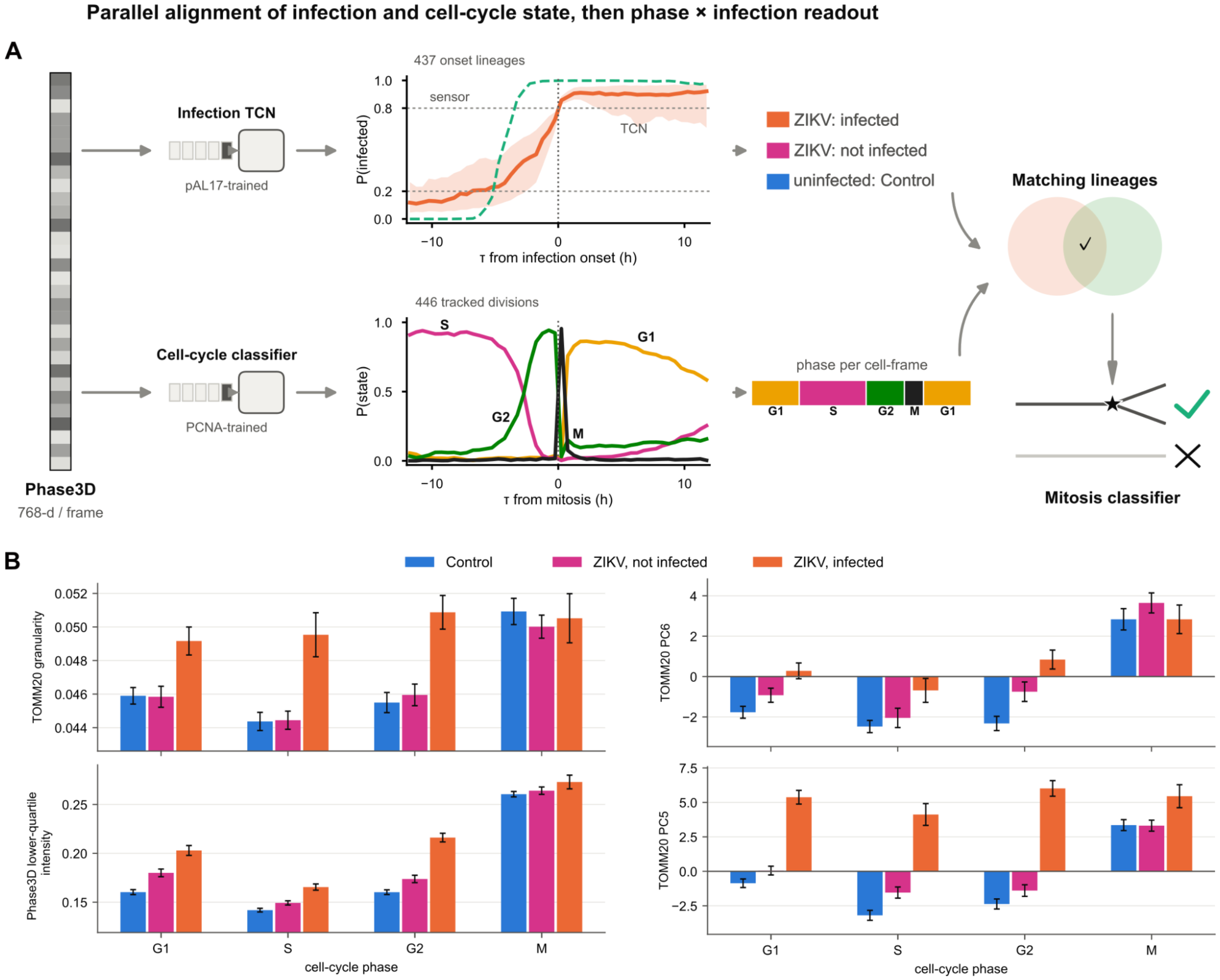



**Figure S13: Remodeling analysis of infected cells that successfully progress through all cell cycle stages**

A. Workflow of remodeling analysis from infection and cell cycle classifier for infected cells that successfully progress through all cell cycle stages

B. Results from the remodeling analysis for infected cells successfully progressing through cell cycle phases, using mitochondria features and phase features.

### Video 1: Paired view of embeddings and single-cell images of organelle remodeling

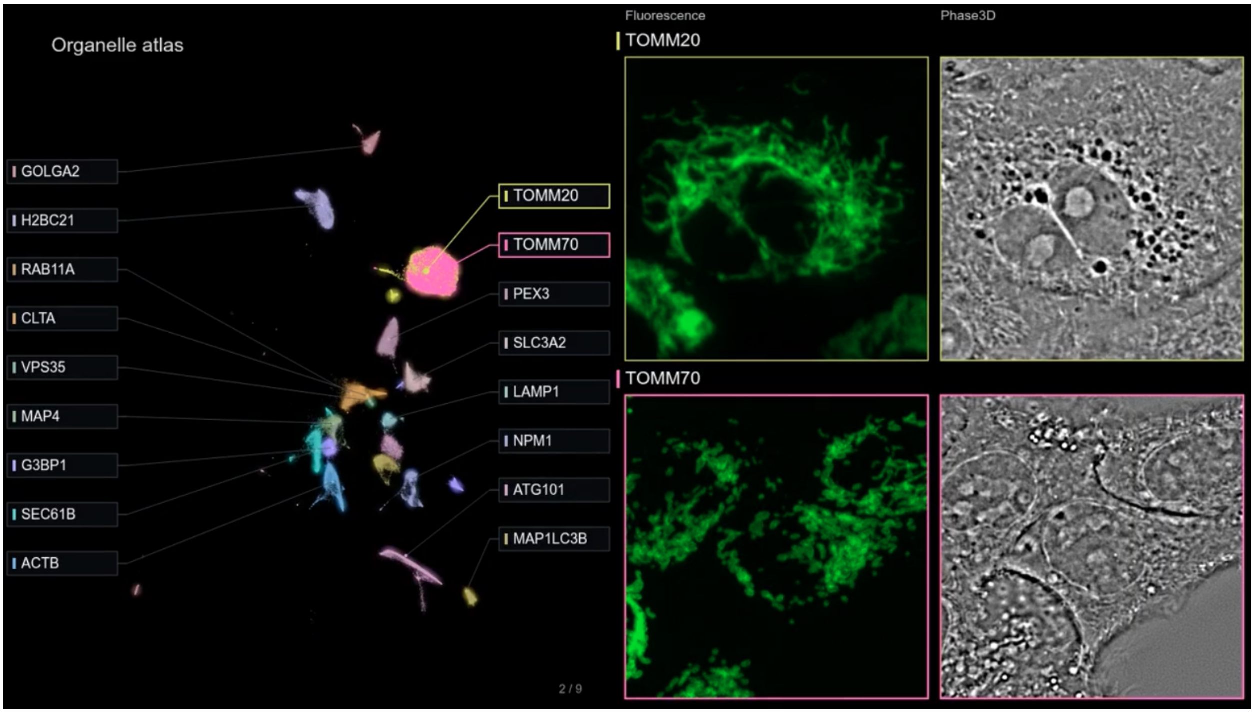


**Video 1: Paired view of embeddings and single-cell images of organelle remodeling**
The video provides a holistic view of cell and organelle remodeling during infection.

#### Video 2: Aligning cell states using the infection marker

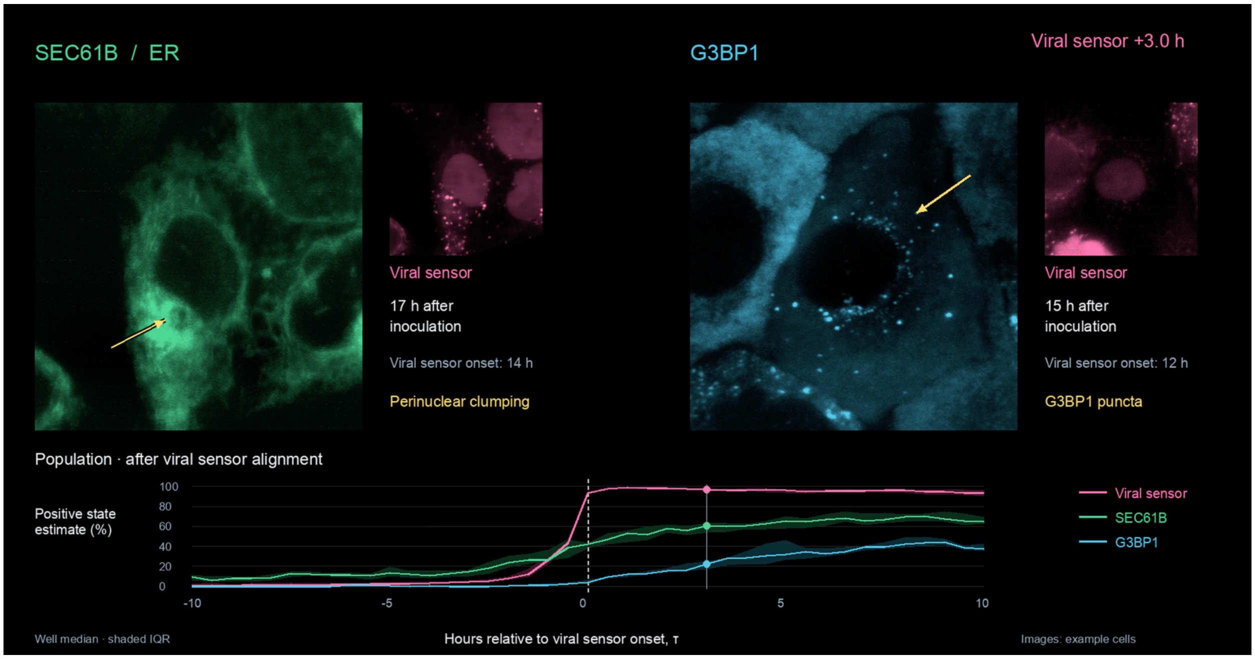



Video 2: Lineages aligned to sensor translocation ($\tau = 0$) show the ordered response of the ER (SEC61B) and G3BP1 puncta.

#### Video 3: Aligning cell states using mitosis

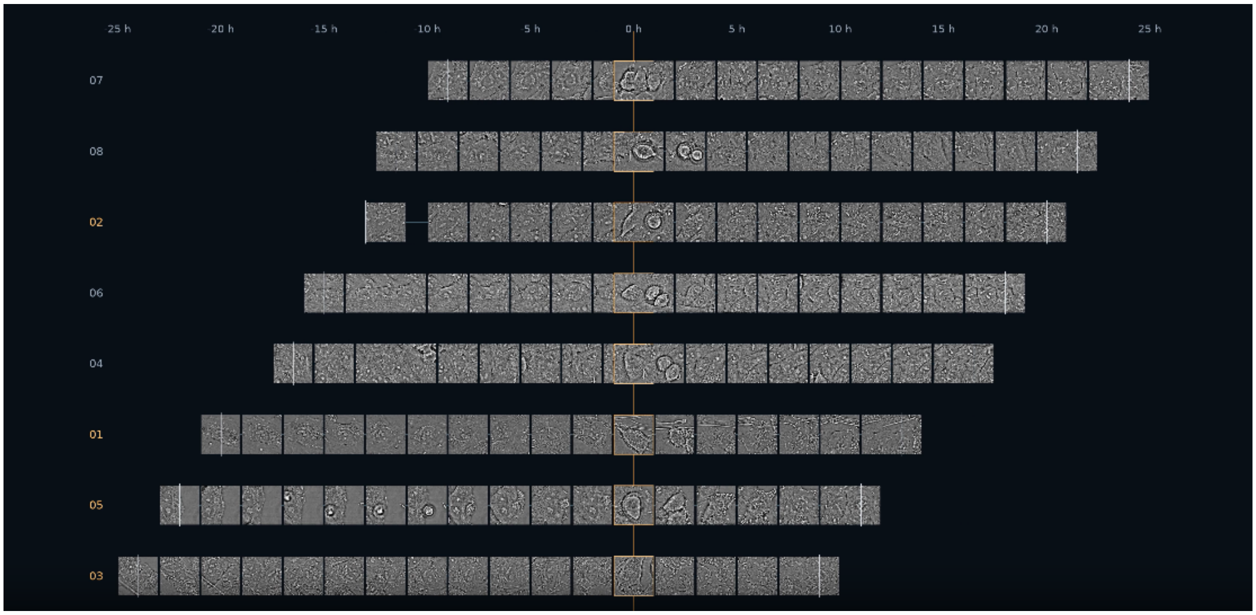



Video 3: Quantitative phase trajectories illustrate digital alignment of single cells to the division event, with $\tau = 0$ at mitosis.
